# A Novel Polyurethane Plastic Specific Anchor Peptide Developed through Phage Display and Optimized with Site Saturation Mutagenesis

**DOI:** 10.64898/2026.12.15.774170

**Authors:** Nanna Miang Lyngsø, Alexandre Pinto, Andreas Møllebjerg, Nicolai Petersen, Maria J. Ramos, Lilin Feng, Ulrich Schwaneberg, Daniel E. Otzen

## Abstract

Nanoparticles smaller than 1 µm are currently very difficult to detect in environmental samples. Efforts to develop nanoparticle detection assays are hampered by a lack of plastic-specific peptides. Several anchor peptides are known to bind certain target plastics but tend to bind multiple materials. We have used a phage display strategy optimized for plastic specificity to identify a polyurethane (PU)-binding 12-mer peptide termed PUBP, whose PU-binding is validated by fusing it to the fluorescent protein EGFP and measuring binding on a PU film. While most proteins bind naked polystyrene (PS) and polypropylene (PP) surfaces in a nonspecific manner, we find that blocking the plastic surfaces with milk proteins prevents binding of PUBP-EGFP to PS and PP but not to PU. Importantly, PUBP binds PU nanoparticles as well as PU film. Molecular dynamics simulations provided insights into possible adsorption geometries of the wildtype peptide-EGFP construct and residues involved in interactions with the PU surface. We further improve the binding properties by site saturation mutagenesis, where introduction of Arg generally increases affinity for PU but not for PS, PP or PET, when nonspecific interactions are blocked. Real-time QCM-D showed that the mutants adsorb to PU faster than the WT and one variant reaches a higher surface coverage. To the best of our knowledge, PUBP is the first anchor peptide to show such a high level of plastic specificity, with potential applications in plastic nanoparticle detection and surface functionalization.

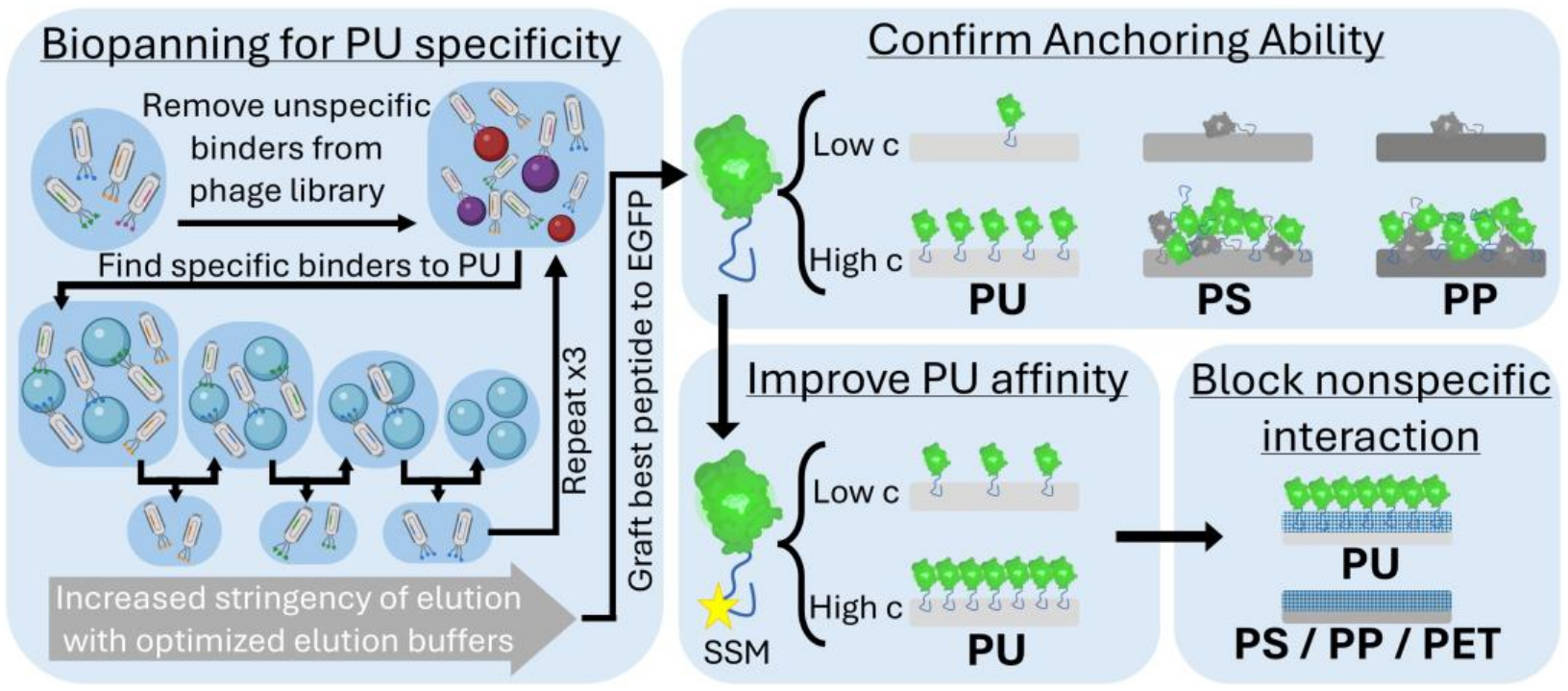

## 2 Introduction

The worldwide production of plastic waste increases every year, with most ending up in landfills or the open environment [1]. Such plastic waste degrades over time into small particles that disperse throughout nature [2, 3] while there is evidence that nanoscale particles (NPs) pose a health risk [4–7]. Current detection techniques are insufficient for quantifying plastic particles smaller than 1 μm, limiting studies to larger particles and/or low throughput [8, 9]. Plastic-binding peptides could enable the detection of particles below 1 µm and at lower concentrations. Examples of peptide-based plastic NP detection assays include fluorescent labelling in combination with FACS analysis [10], plasmonic gold-based colorimetric assays [11], and capture on peptide-coated micro-needles for Raman spectroscopy [12]. However, all these assays currently suffer from indiscriminate peptide-binding to various plastics and other materials, making it challenging to detect and quantify one type of plastic in mixed waste plastics [11]. The development of anchor peptides with high specificity to different plastics could remedy this limitation. Moreover, inspired by the role of carbohydrate-binding modules (CBMs) found in carbohydrate-degrading enzymes, plastic-binding anchor peptides could also be used to tune the affinity and thereby improve the degradation-rate of plastic-degrading enzymes, in accordance with the Sabatier principle [13–15]. Plastic specificity would be especially valuable in the case of mixed waste streams, such as for nanoparticle remediation [16] or waste processing of mixed plastics [17].

Polyurethane plastic (PU) is one of the most widely used plastics with an annual, global production of 23.9 Mt, corresponding to 5-6 % of all plastics introduced in the market [18, 19]. PU is a crosslinked, thermoset plastic, making it recalcitrant and difficult to repurpose. Novel PU-degrading enzymes are being developed to improve reusability [20, 21] and PU-binding anchors would be a useful engineering tool for these enzymes while also facilitating detection of PU NPs in the environment.

Among the numerous plastic-binding peptides reported to date, few have demonstrated high specificity for single plastic types. LCI and TA2 are widely used anchor peptides that bind to a broad range of plastic substrates, making them attractive for diverse applications in bioactive coatings, immobilization of catalysts and accelerated polymer degradation: LCI has been reported to bind to PLA [17], PS [10, 17, 22–24], PP [24–27], PET [27, 28], PE[15] and has even been described as a universal material binder [27]. Similarly, TA2 has been employed as an anchor peptide for PS, PET, and PP [24, 27], as well as PU [16], although more selective binding for LCI and TA2 has also been reported [29]. Correspondingly, while CBMs have been widely used to anchor PET-degrading enzymes, CBMs often have broad substrate binding profiles when tested across natural polymers and multiple plastics [30, 31]. Although robust and versatile, the broad binding profile of these existing anchors limits their utility for the selective detection and quantification of specific plastic NPs, or for selective plastic degradation in mixed waste streams.

To overcome the limited binding specificity of existing anchor peptides, phage display provides a powerful platform for the discovery of peptides that bind to a plastic, and has previously been used on plastic targets such as PET [32], PS [33], PP [34], as well as metal ions [35] and various metals and minerals [36, 37]. In this technique, a library of filamentous M13 phage displaying randomized 12-mer peptides on the N-terminus of their minor coat protein pIII is allowed to bind to a target. After washing away non-binders, the bound phages are eluted and sequenced to identify the binding peptides [38, 39]. The phage library can only cover a fraction of the available 12-mer sequence space (∼10^-6^ in the case of the commonly used Ph.D.™-12 phage library by NEB [39]), meaning that the optimal binder may not be represented in the library. This limitation can be mitigated through subsequent protein engineering to further improve binding affinity. Another trade-off is amplification bias, where false-positive peptides (amplification-related target-unrelated-peptides, amp-TUPs) arise due to superior propagation rate [40–42]. This may be remedied by using NGS to sequence most of the library rather than sequencing individual clones [34, 43], combined with normalization to the naïve library to recognize amplification-related false positives [44]. Specificity-inducing measures, such as blocking the plastic surface to avoid weak binders or preclearing the library of nonspecific binders by performing negative selection, have rarely been included in these studies, explaining the reported binding promiscuity [11]. Additionally, most prior biopanning campaigns have eluted phages in acidic glycine buffer, despite evidence that this elution buffer eluted plastic-bound phage no better than an extra washing step [45, 46].

Assessing the binding profile of anchor peptides is complicated by the intrinsic tendency of proteins to adsorb to hydrophobic plastics such as PS and PP [24, 47, 48]. Consequently, observed binding may reflect a combination of target recognition by an anchor and nonspecific hydrophobic interactions of an anchored protein, making it difficult to distinguish true specificity from background adsorption. These challenges complicate the interpretation of reported plastic specificity. For example, phage display on PU has previously been employed to identify a PU-binding peptide [49]. However, the same peptide was later shown to bind strongly to PS, even when nonspecific absorption was blocked [50].

In this study, we combined phage display for PU-specific peptide discovery with site saturation mutagenesis for improved binding affinity. Through both the discovery and optimization steps, we incorporate measures that either promote or control for binding specificity. The phage panning method was optimized to promote stringency and specificity by incorporating several binding-reducing steps, such as plastic blocking and negative panning steps. In addition, a plastics-optimized elution strategy developed in our lab was employed to improve the recovery of bound phage. Using this approach, we identified a PU-binding peptide, termed PUBP, which was grafted to enhanced green fluorescent protein (EGFP) and demonstrated superior binding specifically to PU over PS and PP. We further demonstrated that assessment of plastic specificity is strongly influenced by nonspecific adsorption to hydrophobic plastics, and that this effect can be mitigated by blocking the surface prior to binding. The constructs were also assessed through molecular dynamics (MD) simulations in aqueous solvent and when adsorbed to a PU material model, effectively probing and characterizing binding poses and the molecular basis of PU affinity. To further enhance the PU binding affinity, site saturation mutagenesis (SSM) of PUBP was performed, while monitoring binding specificity to avoid gaining affinity at the cost of losing specificity. To enable high-throughput assessment of binding, we developed a PU coating method for microtiter wells. From the library screening, we identified two best-performing variants: Substitution V2R exhibited a 10-fold increase in binding affinity while substitution D7R exhibited a 2.4-fold increase in surface coverage compared to the wild type. Crucially, both variants preserved their specificity toward PU over PS, PP and PET, when nonspecific interactions were blocked. We further used Quartz crystal microbalance with dissipation monitoring (QCM-D) to verify that the two mutations increased binding to PU-coated crystals, compared to the wildtype and that D7R reached a higher surface coverage. This work presents the first demonstrated case of plastic specificity in an anchor peptide and provides a framework for the development of highly selective plastic-binding peptides.

## 3 Results and discussion

The results are presented in six sections: (1) Phage display strategy is firstly used to identify a PU-binding peptide. This is followed by (2) binding characterization and (3) use of MD to identify molecular contacts. We then carry out (4) affinity improvement by site saturation mutagenesis after which (5) adsorption and desorption are characterized in real time by QCM-D. We end by (6) evaluating nanoparticle binding of the peptide and variants.

### 3.1 Phage display with negative panning to induce specificity and enhanced plastic elution yields a single peptide hit

Previous studies have shown two key points concerning phage display on various plastics: 1) The classic elution method, acidic glycine, works poorly on phage bound to plastics [45, 46]. 2) There is a large background noise in the panned libraries stemming from a multitude of binding peptides [34, 46]. The first issue is solved with improved elution buffers such as 50 % EtOH or the nonionic surfactant octaethylene glycol monododecyl ether (C12E8), which elute phages more efficiently than the classic acidic glycine buffer [46]. To address the second issue, the stringency of the biopanning was increased by blocking the target surface, thereby reducing noise by eliminating weak binders. Skim milk block was used, as it has been shown to block more efficiently than BSA [45, 51]. In addition, negative panning against unwanted targets (*e.g.,* other plastics) was performed to remove nonspecific binders from the phage library, thereby reducing noise in the sequenced library. In the first round (**Fig. 1a**), a less extensive negative panning was performed to avoid losing all binders. Additionally, bound phages were subject to increasingly harsh washes and elution conditions while the input phage count was progressively reduced. Each elution attempt was titered to determine pfu/ml, and the final fraction containing viable phage was used as the input for the subsequent round. The phage library recovered after the first panning round was termed Library 1 (L1 in **Fig. 1a**). In the second round, both elution attempts contained phage and the phage library obtained from the final elution termed Library 2 (L2 in **Fig. 1a**) and used as input for round three. In the third round, the low phage input resulted in complete recovery of the remaining phages during extended washing steps. Consequently, the final wash fraction containing viable phage was termed Library 3 (L3 in **Fig. 1a**). In this manner, we progressively increased the stringency of the panning rounds. This approach has not been applied to phage display against plastic targets before.

**Figure 1:**
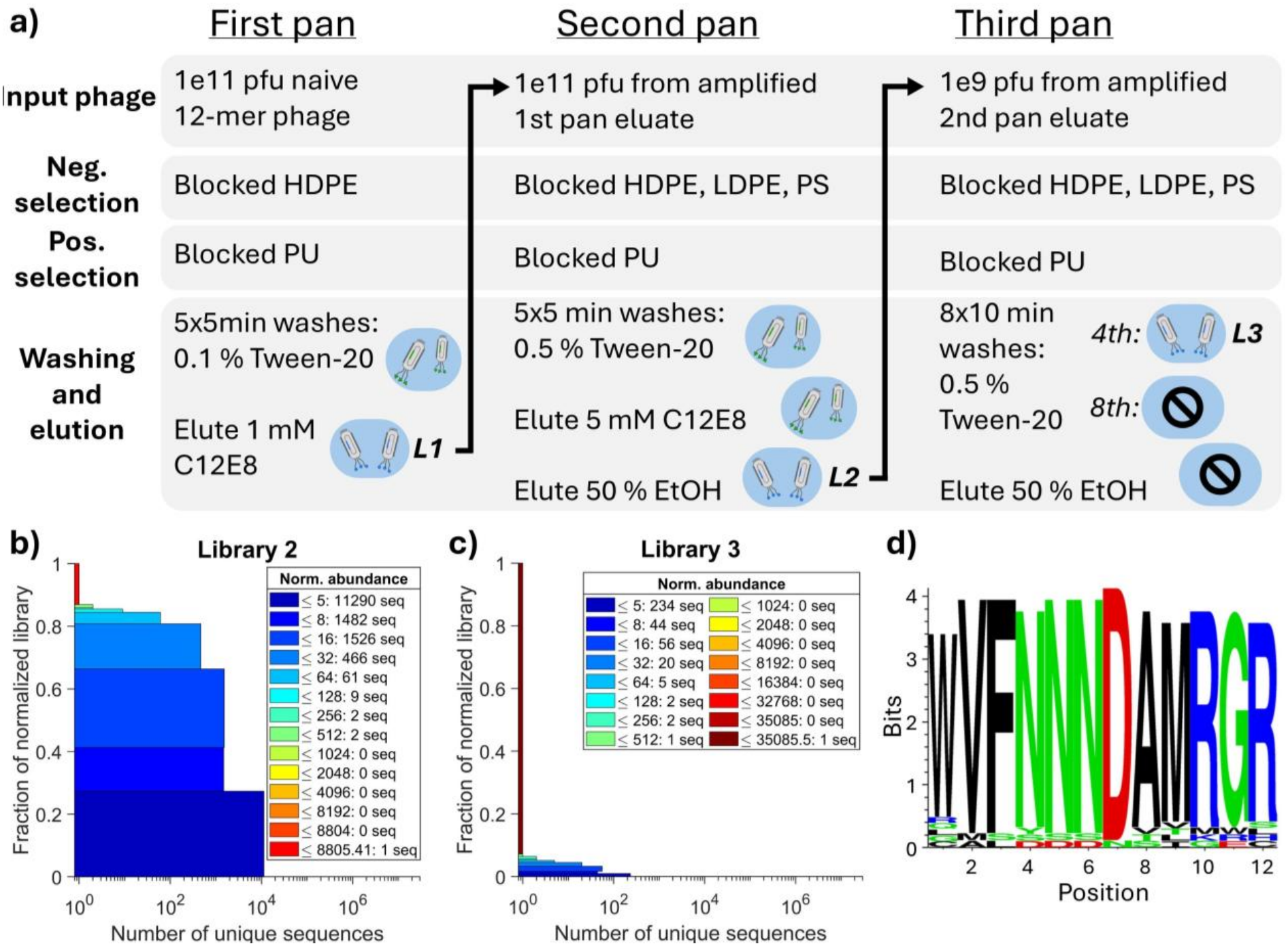
Phage display yields a single upregulated peptide: (a) The phage display biopanning strategy was designed to promote specificity by incorporating negative selection and plastic blocking, while the washing and elution steps were made stepwise harsher to increase stringency. (b) Diversity profiles for the sequenced phage libraries 2 and (c) 3, showing how many unique sequences (x-axis) have a certain normalized abundance (color) and how large a fraction of the library they account for (y-axis). After normalization to the naïve phage library, a single peptide covers >10 % of the 2^nd^ round library and is further upregulated to account for >90 % in the 3^rd^ round library. (d) Sequence logo of the best scoring peptide resulting from a search for repeating motifs in the 2nd round library.

Both Library 2 and 3 were Illumina-sequenced to get insight into the library diversity. A MATLAB script was developed to pre-treat the NGS data to merge forward and reverse reads while checking specifically the peptide-insert for mismatches. Metadata of the NGS workflow is available in **Supplementary Information (SI) Fig. S1-S2 and Table S1**, where we also describe how we define amp-TUPs (**Fig. S3**). After the initial cleaning of the NGS library data, the PHASTpep software suite [44] was used to normalize the sequence counts to the unpanned, naïve library in order to downregulate amp-TUPs. Prior to normalization, the naïve library was truncated to sequences with counts ≥10 to reduce upregulation artifacts stemming from low count numbers. The diversity of the normalized libraries 2 and 3 is shown in **Fig. 1b-c**. They share the same top-scoring peptide WVFNNNDAMRGR which is upregulated from >10 % of L2 to >90 % of L3. Searching for motif-repeats within the libraries shows that this peptide is the only non-amp-TUP of the top 300 peptides that has recurring motifs in the libraries (**Tables S2-S3**). The sequence logo of the 35 similar peptides of Library 2 (**Fig. 1d**) illustrates that no single part of the peptide is particularly conserved. The highest-scoring peptide identified in the phage display campaign, WVFNNNDAMRGR, was termed PU-binding peptide (PUBP).

### 3.2 Evaluation of PUBP binding specificity on different plastics

To evaluate the PU binding property and specificity of PUPB, the fluorescent reporter protein EGFP was fused to PUPB [52]. 4 different fusion constructs were designed (**Tables S4-S5**) and tested for binding (**Fig. S4-S5**). The best construct presented PUPB on the N-terminal side of EGFP along with a His-tag for purification, a TEV-site, and a thrombin-site.

The PUBP-EGFP and free EGFP were incubated in micro-titer-plate (MTP) wells coated with a PU film (see **SI section 3** for details on film deposition (**Fig. S6**) and assay development (**Fig. S7-S8** and **Table S6**)). Following three washing steps, the remaining fluorescence was measured. As shown in **Fig. 2a** (left), PUBP-EGFP exhibited substantially higher fluorescence retention on the PU surface than free EGFP, indicating enhanced binding mediated by PUBP.

**Figure 2:**
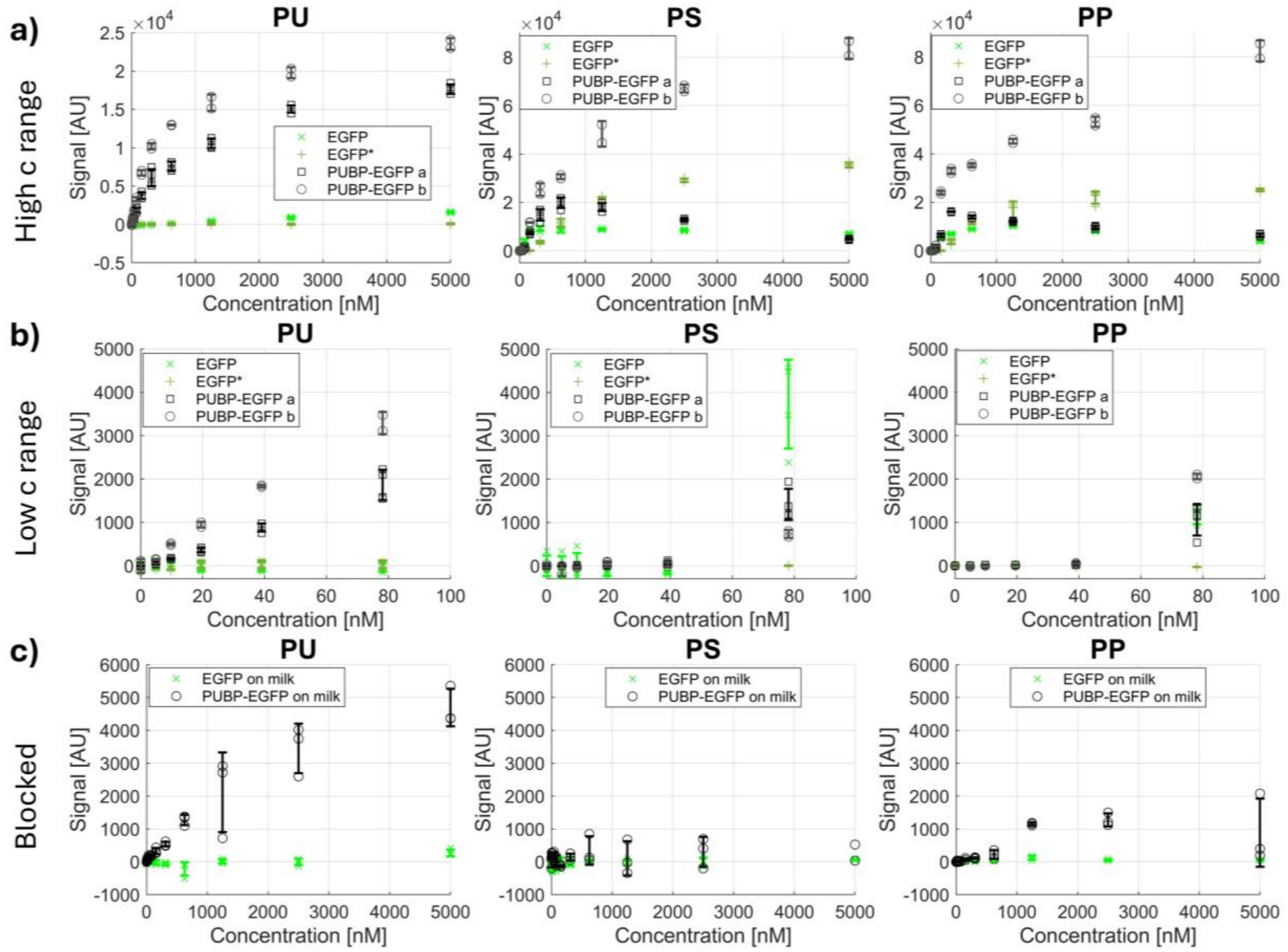
The peptide functions as an anchor for EGFP: Fluorescence of binding to PU (left), PS (middle) and PP (right) at (a) high concentrations, (b) low concentrations and (c) surfaces blocked with milk. Addition of PUBP to EGFP anchors the construct efficiently to a PU surface (a, left) even at low concentrations (b, left). Both the anchored and the unanchored construct adhere to PS and PP at high concentrations (a, middle and right), while no binding occurs at low concentrations (b, middle and right). When blocking the plastics with milk (c), a less intense binding is still visible on PU, but the runaway binding on PS and PP is alleviated. EGFP and EGFP* refer to 2 different unanchored constructs, while PUBP-EGFP a and b refer to two different runs of the same anchored constructs. They are plotted separately to illustrate the highly variable binding to PS and PP at high concentrations (a, middle and right). Error bars refer to st. dev. of the individual data points which are shown.

To further investigate the specificity of PUBP, the binding assay was also performed on PS and PP (**Fig. 2**, middle and right). At high concentration, binding to these plastic surfaces showed high variability (**Fig. 2a** shows two series of the same protein “PUBP-EGFP a” vs “b”, illustrating the differences between runs), including high fluorescence signals that did not reach saturation as well as instances of signal attenuation. We attribute this behavior to protein aggregation on the hydrophobic plastic surface, potentially followed by partial denaturation and/or aggregate delamination, which is consistent with the observed binding of free EGFP to these surfaces.

A sigmoidal-like adsorption isotherm has been proposed to involve surface-induced conformational changes and positive cooperativity during protein adsorption [53]. Focusing on the low-concentration range (**Fig. 2b**), the fluorescence signal on PS and PP indeed exhibited a sigmoidal trend, with detectable binding signal beginning at the same concentration for both PUBP-EGFP and free EGFP. In contrast, binding to PU follows a hyperbolic signal, and no binding of free EGFP was observed. Such a sigmoidal binding curve has also been reported for fusion protein LCI-EGFP on PP [26]. Along similar lines, a study that demonstrated nonspecific protein adsorption to PS and PP also observed such a sigmoidal fluorescence signal of their construct even before washing, and found that addition of BSA in the binding buffer restored the linearity of the initial fluorescence signal [24]. Consistently, we observed a similar effect in the initial fluorescence intensities (**Fig. S9**), where blocking the plastic with milk prior to binding not only alleviates the sigmoidal signal but also increases the overall signal, suggesting that the sigmoidal binding curve is due to signal quenching at the hydrophobic interface rather than a sigmoidal binding isotherm. Importantly, blocking of the surface essentially blocks PUBP binding to PS and PP (**Fig. 2c**). Based on these observations, we propose that the sigmoidal fluorescence decrease at low concentrations results from protein unfolding at the hydrophobic interface of PS and PP, and the high binding signal at high concentrations results from nonspecific protein interaction that can be decreased by blocking the plastic.

On PU, we see no sigmoidal signal quenching of either the PUBP-anchored or non-anchored EGFP (**Fig. S9**), no retention of the non-anchored negative control on unblocked plastic (**Fig. 2a**) and the hyperbolic binding curve is retained even when the surface is blocked (**Fig. 2c**). We therefore attribute the binding to PU to specific interaction with the PUBP anchor.

### 3.3 MD shows PUBP interacting with the PU hard segment

MD simulations were used to obtain a more detailed view of the molecular mechanisms underlying PUBP-PU binding. All 4 experimentally tested constructs were first simulated in aqueous solution to assess their structural integrity and dynamics, since some modeled regions displayed low pLDDT scores **(Fig. S10-S11)**. In the PUBP-EGFP simulations, the EGFP domain retained its overall structure, as expected, while the peptide-containing N-terminal region of the construct was considerably more flexible (**Fig. S12**). In addition to the disordered nature of the N-terminal region, the linearity of the linker’s alpha-helix motif is partially disrupted, which contributes to the flexibility and subsequent conformational heterogeneity (**Fig. S13**). Despite this flexibility, the secondary structure elements of the N-terminal region (i.e., the linker and thrombin-TEV helices and the TEV-PUBP beta-strand) were partially preserved during the simulation (**Fig. S14**). Notably, the negative charge on the C-terminal residue appears to attract the positive charge at the N-terminus, promoting an intramolecular interaction that persisted during the simulation (**Fig. S13**).

Adsorption simulations were initiated from representative structures corresponding to the centroids of the conformational ensembles identified for the N-terminal region (**Fig. S13a**). The conformational heterogeneity that stems from this region’s flexibility led to different binding modes upon adsorption (**Fig. S15**). Analysis of the buried surface area between the construct and the PU material (**Fig. S16**) indicates that specific poses may lead to stronger binding, as this is a relevant descriptor for hydrophobic stabilization. Analysis of the binding conformations with the highest buried surface area shows that the TEV-PUBP motif establishes extensive contacts with the PU surface, including hydrogen bonds and cation-π interactions (**Fig. 3** and **S17**). The most prominent residue binding hotspots identified include: (i) the N-terminal M1, which is considerably buried at the interface; (ii) S29, which is both buried and a hydrogen bond donor; (iii) F33 (PUBP F3), the most buried residue, presumably acting as a binding anchor; (iv) N36 and A38 (PUBP N6 and A8), which may form persistent hydrogen bonds in certain conformations (I and II); and (v) R40 and R42 (PUBP R10 and R12), which can display cation-π interactions with the aromatic groups of the PU material (conformation II).

**Figure 3:**
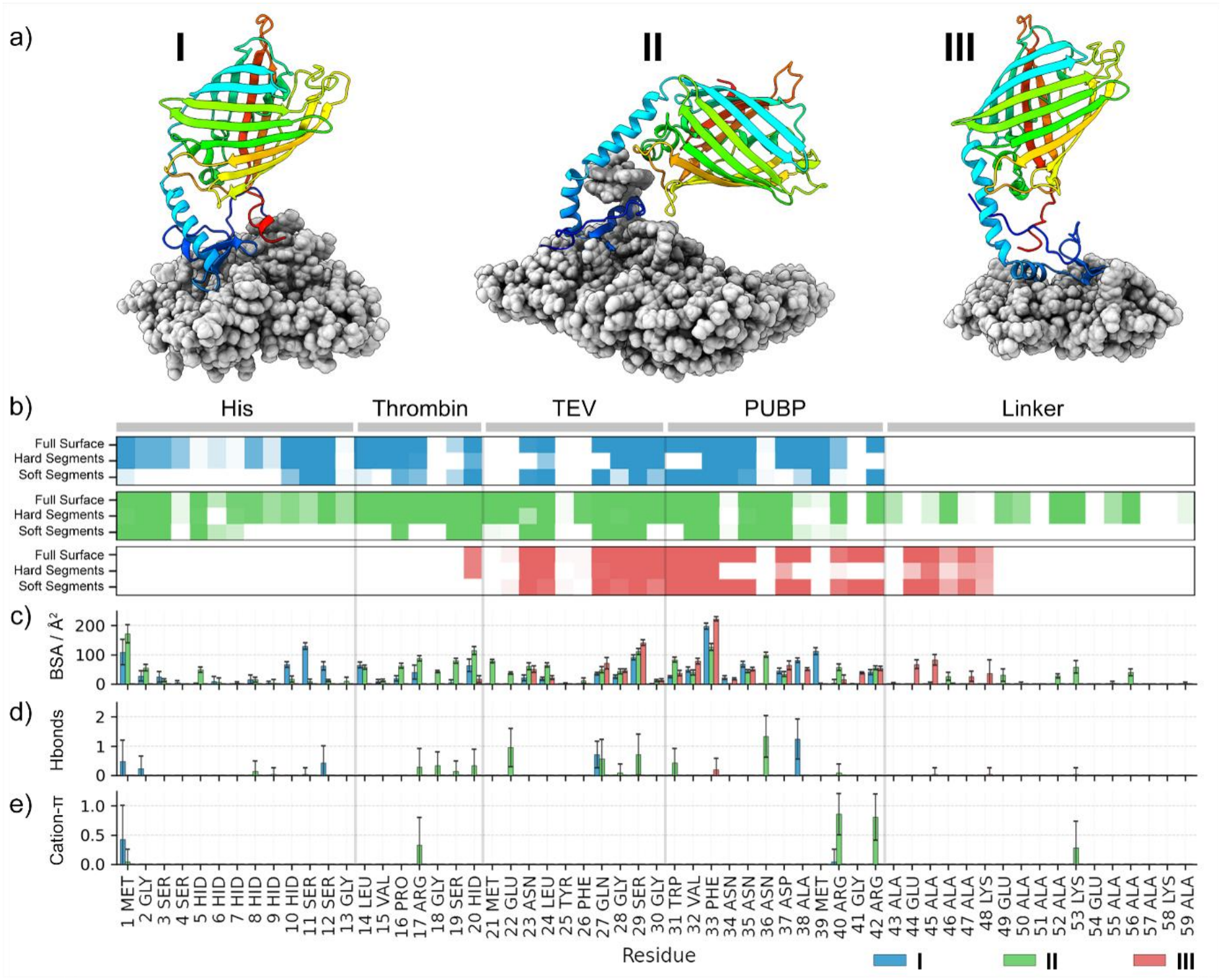
MD simulations identify crucial binding hotspots: a) Representation of the binding conformations (I, II, and III) displaying the highest buried surface area values. b) Per-residue contacts (within 4.5 Å) between the construct’s N-terminal region and the full PU surface, also shown separately for hard segments and soft segments. c) Per-residue buried surface area between the construct’s N-terminal region and the full PU surface. d) and e) Per-residue average number of hydrogen bonds and cation-π interactions, respectively, between the construct’s N-terminal region and the full PU surface.

Based on this analysis, conformation II appears to be the most stable, displaying the most extensive interfacial contacts; here, notably, an exposed portion of a PU hard segment interacts with the region spanning the linker, the upper part of the remaining N-terminal segment, and the bottom of the EGFP barrel (Fig. 3a and S17). Despite this, the contact analysis indicates that the construct can bind both hard and soft segments, with the adsorption poses undergoing only minor adjustments relative to their original conformations. Although the adsorption simulations relied on a TDI-based PU model (the only available model), the fundamentally similar chemical nature of TDI and MDI suggests that the binding specificity may extends to MDI-based PU as well. Additionally, while the material model used here is uncharged, the specific chemical nature of the PU may influence binding: for instance, Impranil® DAH is anionic, meaning electrostatic interactions, including salt bridges, may make a greater contribution to adsorption than the hydrogen bonds and cation-π interactions present here. Altogether, the simulations suggest that the construct’s N-terminal flexibility allows it to adapt its conformation to maximize interfacial contacts and interactions with the molecularly heterogeneous surface of PU materials. Introducing additional favorable interactions is expected to yield variants with enhanced specificity of binding towards PU.

### 3.4 Site saturation mutagenesis for improved binding affinity and specificity

The phage display library contains 10^9^ different peptides [39], corresponding to < 10^-6^ of all possible 12-mer sequences. Given this limited coverage of sequence space, we hypothesized that the binding properties of PUBP could be improved by site saturation mutagenesis (SSM). SSM was therefore performed at each position of the PUBP 12-mer. Using degenerate NNK primers (**Table S7**), SSM libraries were generated for each position, and 176 variants per position were screened, corresponding to a 5.5-fold codon coverage. The variants were expressed in MTPs and screened for improved PU-binding using 10 % clarified lysate (**Fig. S18**). The coefficient of variation for the screen was 15.1 % which is precise enough to reliably detect improved variants (**Fig. S19**). The initial fluorescence of the diluted lysate was measured to control for variant over-expression. The fluorescent binding signal was normalized to the mean of four WT controls in each plate. By analyzing the expression levels and binding data for all variants (**Fig. S20-S22**), we can see the overall effect of substituting each position: Substituting W1, R10 or R12 led to a large loss of binding variants and no improved variants (>1.8xWT), corroborating the MD binding contacts shown in **Fig. 3d-e**. No improved variants were observed at position M9. The best variants at the remaining positions, 2-8 and 11, were remeasured in triplicate on PU, PS, and PP to assess binding specificity.

We sequenced all variants with PU-binding at least 2x higher than wildtype and other variants with interesting binding patterns. The beneficial substitutions can be grouped into two classes (**Fig. 4**): (1) basic and positively charged substitutions (R or K) improve PU-binding at most positions, without losing specificity. (2) bulky hydrophobic substitutions (L, I, W) improve PU-binding at positions 6 and 7 but also increase off-target binding to PS and PP. Notably, positions without improved variants (W1, M9, R10, R12) already exhibit these properties.

**Figure 4:**
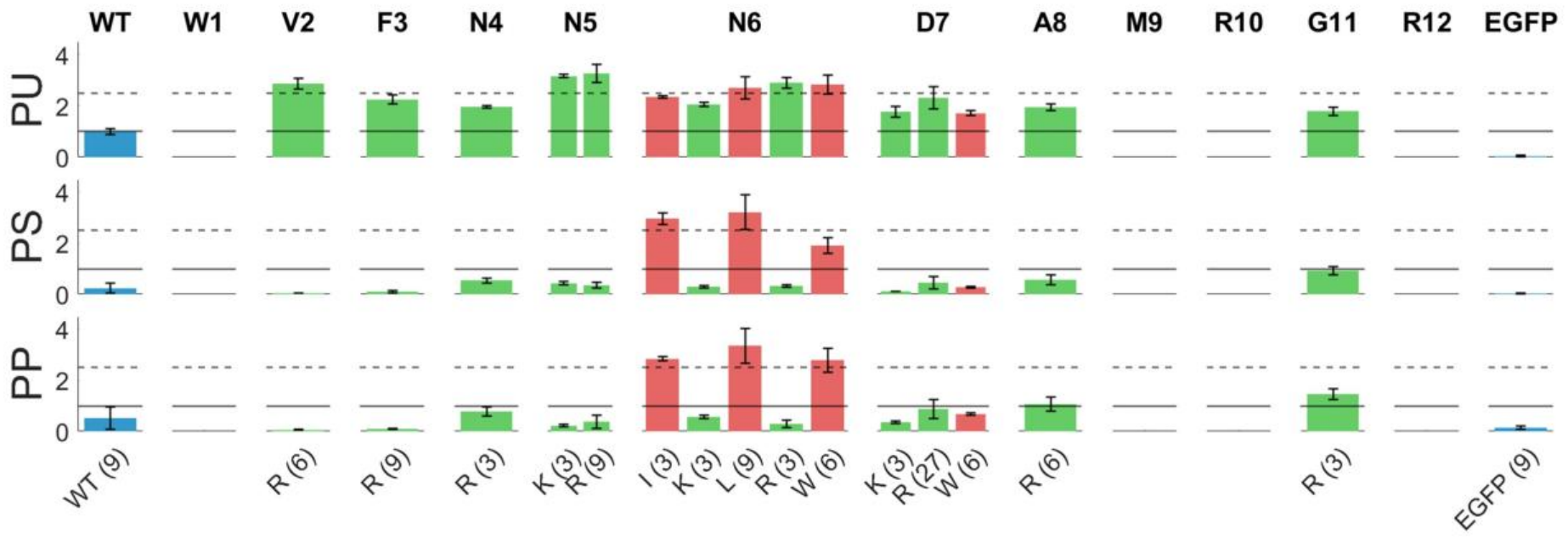
Site Saturation Mutagenesis for improved PU binding while controlling for specificity: Binding signal for all variants of interest to PU (top), PS (middle) and PP (bottom), normalized to WT signal on PU for each expression plate (solid line). Variants with the same substitution are averaged and error bars refer to st. dev. (n shown in parentheses). *Green: Basic, positively charged substitutions. Red: Hydrophobic substitutions. Blue: WT and EGFP controls. Variants with >2.5 x WT PU-binding (dotted line) were selected for further characterization*.

Similar trends have been seen before on other plastics: Substituting negatively charged residues for positive ones improved LCI binding on PP [26] and a serine scan of a PP binding peptide showed loss of binding when substituting R [34]. Phage display libraries selected on PS and PMMA were also enriched in aromatic and aliphatic sidechains, as well as positive charges [33, 54, 55].

The lysate binding assay presented here is liable to confound loss of binding with loss of soluble protein yield, which may account for the low hit rate of hydrophobic side chain substitutions. This point is corroborated by the increased soluble protein yield when mutating W1 (**Fig. S21**). Note however that mutations which greatly decrease protein expression and/or solubility are not of practical interest.

To confirm that the enhanced binding was not caused by variable protein expression levels in the lysate binding assay, we expressed and purified the variants with PU-binding >2.5x WT (**Fig. S23**) and fitted their PU-binding to a Langmuir isotherm (*F*(*c*) = 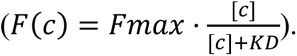 Binding curves are shown in **Fig. 5** and the calculated parameters in **Table 1**, indicating that all the improved variants exhibit a 4 to 10-fold reduced *K*_D_, with the variant V2R having the highest affinity. Interestingly, the variant D7R showed a 2.4-fold increase in *F_max_* compared to the wild type. While fluorescence intensity may vary between different protein purifications, initial fluorescence intensities were comparable for D7R and WT (**Fig. S24**), implying that D7R may achieve a higher surface coverage at saturation.

**Figure 5:**
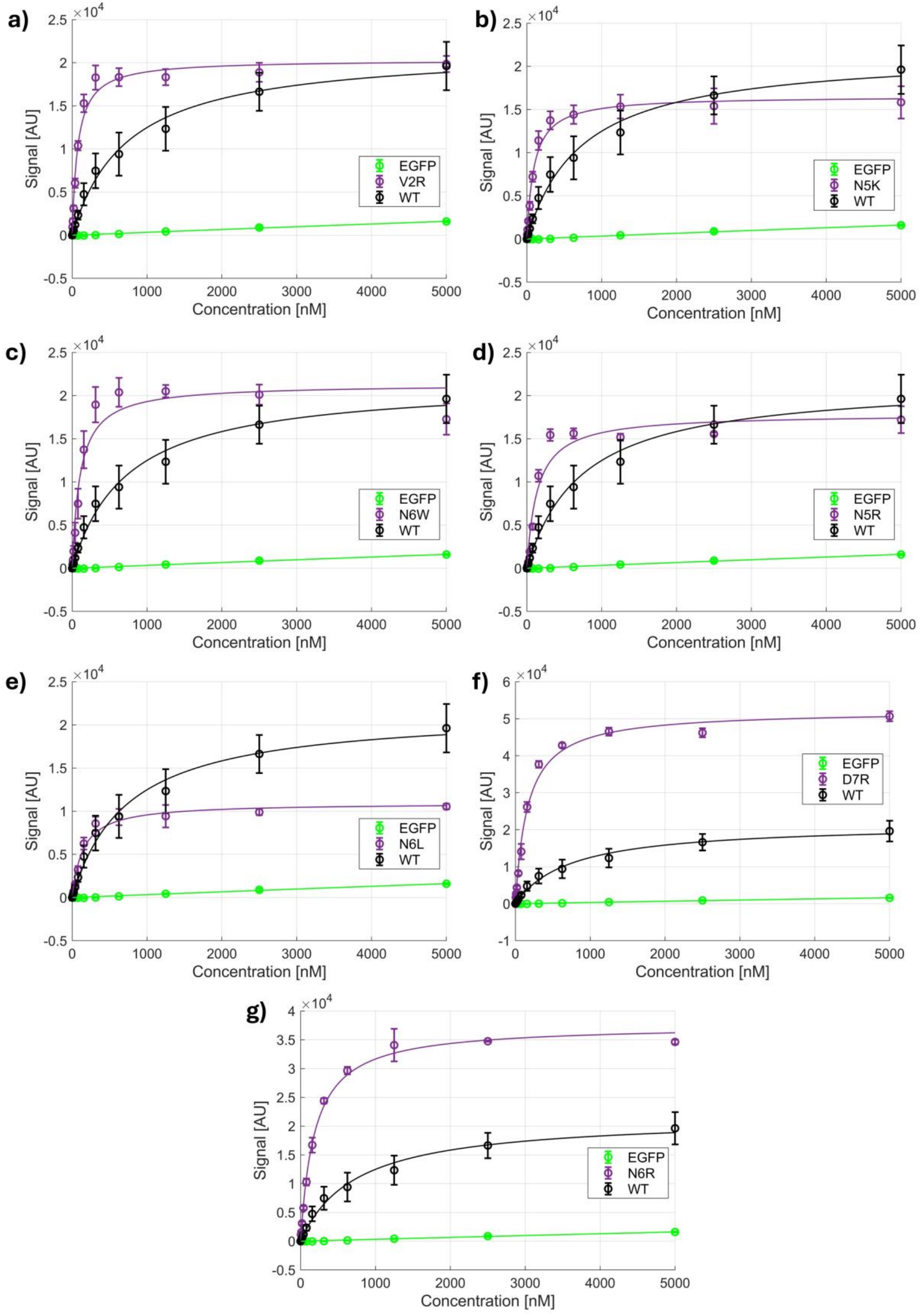
Key mutations improve PU binding: Binding curves for selected variants: a) V2R, b) N5K, c) N6W, d) N5R, e) N6L, f) D7R, g) N6R. Purple: Variant; Black: WT; Green: Free EGFP. Each selected variant improves K_D_ compared to WT. The fluorescence signal of the binding variants at low concentrations are highest for variants V2R and D7R. Error bars refer to st. dev. of min n=3 data points. EGFP and the mean of pooled WT data (PUBP-EGFP a and -b from Fig. 2a) are replotted for ease of comparison.

**Table 1:** K_D_ and F_max_ of variant binding to PU. Variants are shown in decreasing order of K_D_. The binding curves for the best variants were fitted to a hyperbolic curve. 95 % CI refer to confidence of the fit. WT n = 6, variants V2R, N5K, N6W, N5R and N6L n = 4, variants D7R and N6R n = 3.

| **Variant** | ***K<sub>D</sub>* (95 % CI) [nM]** | ***F<sub>max</sub>* (95 % CI) [AU]** |
|---|---|---|
| V2R | 73.6 (62.2-85.0) | 20,300 (19,700-21,000) |
| N5K | 95.0 (77.2-113) | 16,500 (15,900-17,200) |
| N6W | 104 (84.1-125) | 21,300 (20,400-22,300) |
| N5R | 139 (105-172) | 17,900 (16,800-18,900) |
| N6L | 144 (115-172) | 10,900 (10,400-11,500) |
| D7R | 163 (143-184) | 52,200 (50,600-53,800) |
| N6R | 187 (167-206) | 37,600 (36,600-38,500) |
| WT | 733 (560-907) | 21,600 (19,900-23,300) |

The decrease in *K_D_* demonstrates that the variants bind PU better that WT, but too tight binding may be detrimental for enzymatic plastic degradation according to the Sabatier principle [13]. With that in mind, WT PUBP may still be a better choice for PU degradation, while the PUBP variants are more optimal for PU functionalization or NP detection.

N6W and N6l show more binding to PS and PP compared to the other variants in the lysate screen (**Fig. 4**). Purified N6W and N6L have exacerbated aggregation at high c on PP and PS compared to PU when the plastics are unblocked (**Fig. S25**), while all variants have the WT-like sigmoidal low-c signal (**Fig. S26**). We hypothesize that the diluted lysate of the mutagenesis screen acts as a blocking agent which limits the binding of most variants except when introducing extra hydrophobic sidechains. This lysate blocking effect is corroborated by diminished WT binding in lysate, which is more pronounced for PS and PP than for PU (**Fig. S27**). Such an effect would also explain why the intrinsic protein binding on PS and PP described in a study of purified proteins [24] is not seen in another study working with protein lysate samples [27].

To characterize the plastic-binding properties of the best variants while excluding the effect of nonspecific interaction, we performed the binding assay on blocked plastics for the two variants with the highest fluorescence binding signal at low c (PUBP-V2R with the lowest *K_D_* and PUBP-D7R with the highest *F_max_*). **Fig. 6** shows how the two variants maintain a strong preferential binding to blocked PU over blocked PP and PS. The D7R variant reaches the same signal on blocked PU at 5 µM as on unblocked PU at saturation (**Fig. 5**), yielding a 10x blocked signal increase over WT (**Fig. 2c**) and a 4.7x blocked signal increase over V2R (**Fig. 6**). Interestingly, both variants also show specificity for PU over PET, although PET had not been included in the negative panning during phage display or used as a negative control during the SSM study. Unblocked PET shows high binding fluorescence for both the variants as well as free EGFP, as seen in **Fig. S26** while **Fig. S28** demonstrates that binding on the PET film also displays the pattern of signal quenching at low concentration which is alleviated by blocking, suggesting the proteins are interacting nonspecifically with PET.

**Figure 6:**
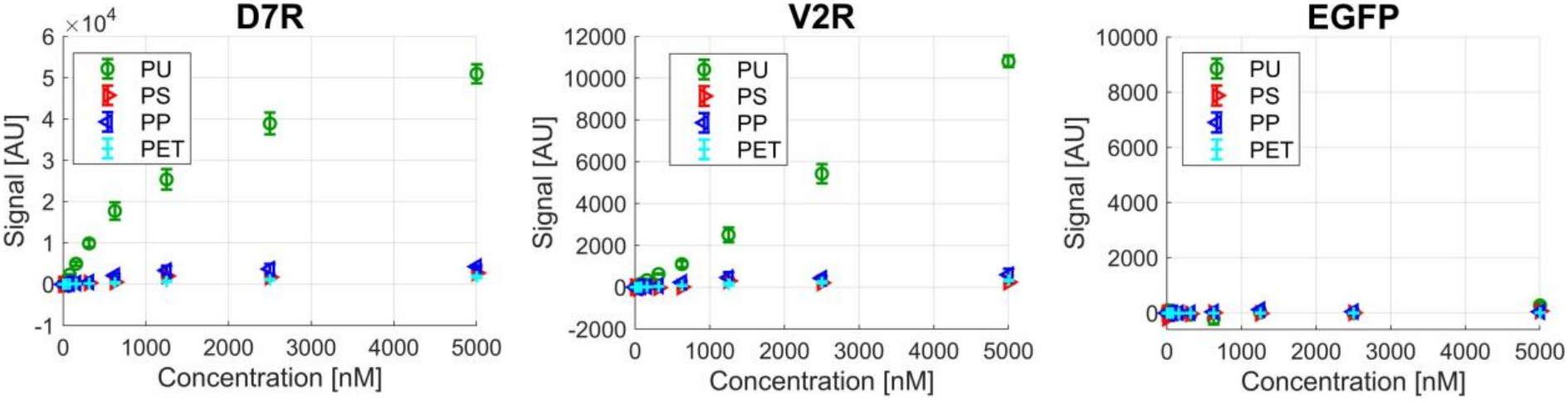
The best variants maintain PU specificity on blocked plastics: Fluorescence of binding for variants D7R (left), V2R (middle) and unanchored EGFP (right) to blocked PU (green), blocked PS (red), blocked PP (blue) and blocked PET (cyan). Error bars refer to st. dev. of min n=3 data points. EGFP data for PU, PS and PP are replotted from Fig. 2c for ease of comparison.

### 3.5 QCM demonstrates increased adsorption rate for improved variants

To further investigate the binding behavior of PUBP-V2R and PUBP-D7R, we measured adsorption to and desorption from PU-coated sensors in real time by QCM-D (**Fig. 7**). Unlike end-point fluorescence assays, QCM-D resolves the adsorption and desorption into separate phenomena. Meanwhile, the direct detection of mass change does not require the proteins to remain folded and fluorescent. Despite these advantages, QCM-D has rarely [56] been used to study anchor peptides binding to plastics and to the best of our knowledge never on polyurethane.

**Figure 7:**
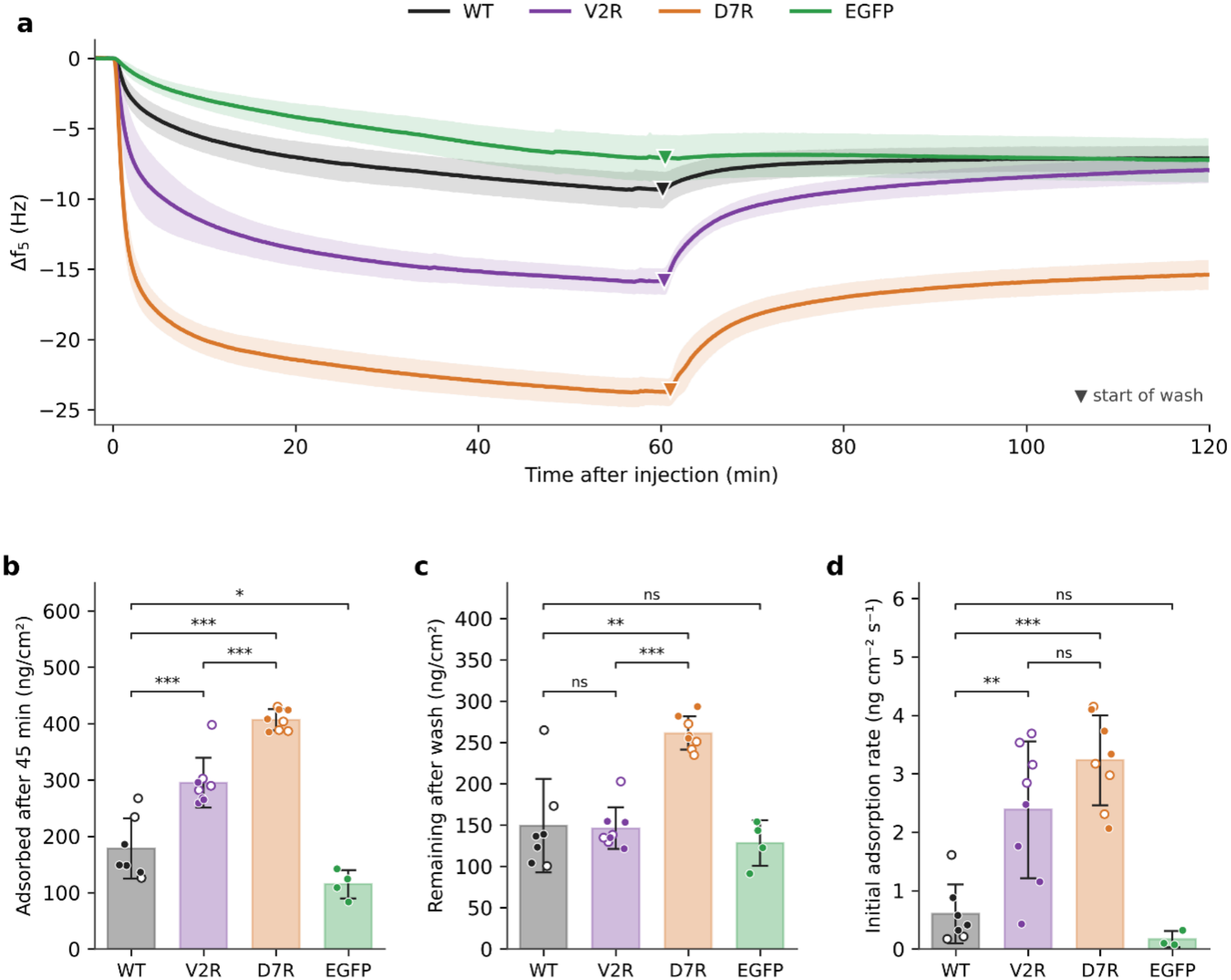
QCM-D of PUBP variants on PU-coated sensors: a) Mean frequency shift (5th overtone) after injection of 50 nM protein, followed by a buffer wash (▾), for one representative session per construct; shaded areas show SD (n = 4 sensors measured in parallel). b) Adsorbed mass 45 min after injection. c) Mass remaining after 60 min of washing. d) Initial adsorption rate (first 60 s). In b–d, bars show mean ± SD of two independent sessions per construct (n = 7–8 sensors; EGFP: one session, n = 4); filled points show the session in first session, open points the second session. Each construct was compared with WT, and D7R with V2R, by Welch’s t-test; * p < 0.05, ** p < 0.01, *** p < 0.001; ns, not significant.

All protein layers were rigid (ΔD/−Δf ≤ 0.11 ppm/Hz, well below the 0.4 ppm/Hz limit; **Fig. S29c**, so adsorbed mass was calculated with the Sauerbrey equation [57]. D7R reached the highest adsorption (407 ± 19 ng/cm² after 45 min), 2.3-fold more than WT (178 ± 54 ng/cm²; **Fig. 7b**). This matches its 2.4-fold higher *F_max_* (**Table 1**) and confirms the higher surface coverage. D7R also retained more protein after washing (261 ± 20 vs 149 ± 57 ng/cm² for WT; **Fig. 7c**). V2R reached a 1.7-fold higher maximal adsorption (295 ± 44 ng/cm²) than the WT, although it retained a similar mass after washing (146 ± 44 ng/cm²), indicating that this binding is more reversible. Both mutants adsorbed faster than the WT (5-fold and 4-fold for D7R and V2R, respectively; **Fig. 7d**), suggesting that the increased *K_D_* is due to faster association. D7R formed a stiffer layer than WT (**Fig. S29d**), consistent with denser packing. EGFP adsorbed more slowly and as a softer layer than the three peptide-anchored constructs (**Fig. S29**), while none of the protein was removed by washing (**Fig. 7a**). This is consistent with non-specific adsorption of partly unfolded protein.

The adsorption poses obtained from the MD simulations were employed to approximate the surface coverage and relate these results to the QCM data. For each binding conformation of the WT construct, we calculated its projected footprint on the PU surface (**Fig. S30a-b**). The footprint of the construct ranged from 18.6 to 33.0 nm^2^ and was essentially determined by the tilt of the EGFP barrel relative to the surface. In the more upright modes (I and III, 35-44°), the barrel leans over the N-terminal tail, covering 68-84% of its shadow, so the tail has minor impact on the footprint. In the flatter modes (II and V, 74-86°), the barrel lies parallel to the surface, adjacent to the N-terminal region, and the footprint increases to 28-33 nm^2^. Notably, mode II, which shows the highest buried surface area (**Fig. S16**), also has one of the largest footprints. The contact area with PU (4.3-7.1 nm^2^) represents only 15-35% of the footprint, so contact-based descriptors such as buried surface area would underestimate the surface occupied by each construct. The EGFP barrel standing upright occupies 13.7 nm^2^, which limits a single close-packed layer to about 400 ng⋅cm^-2^. The sampled poses correspond to at most 167-295 ng⋅cm^-2^ for a single layer. The maximum loading measured by QCM-D (178-407 ng⋅cm^-2^) range from within this limit to well above it, suggesting that at the highest loadings multilayer adsorption happens through protein-protein association. In contrast, the coverage after washing (146-261 ng⋅cm^-2^, 21.1-37.7 nm^2^ per protein) lies within this upper bound for all poses at the lower end and for the more tilted modes at the upper end, consistent with a single adsorbed layer (**Fig. S30c**).

### 3.6 PUBP WT and variants bind PU nanoparticles

Finally, to demonstrate PUBP binding to PU particles (PU NPs) in addition to the PU film, we compared the best variants with WT PUBP in a fluorescence-independent pull-down assay (illustrated in **Fig. 8a**). PU NPs were prepared by repeatedly spinning down and resuspending a dilution of Impranil® DAH to isolate the 320 nm sized fraction (size characterization of the particles before and after wash in **Table S8**). 500 µl 0.9 mg/ml PU NPs were incubated with 50 nM of either free EGFP, WT-EGFP, V2R-EGFP or D7R-EGFP. After washing and resuspending in 100 µl, the bound protein was boiled off the PU NPs in SDS-loading dye, and the amount of bound protein was quantified on an SDS-PAGE using WT-EGFP protein standards (**Fig. S31** and **Table S9**). The results are shown in **Fig. 8b** where we see that 100 % of the PUBP-V2R is bound to NPs, and both variants increase binding of PU NPs significantly over both WT and no peptide. These results show that PUBP-V2R and -D7R are promising tools for plastic-NP detection assays described elsewhere [10–12].

**Figure 8:**
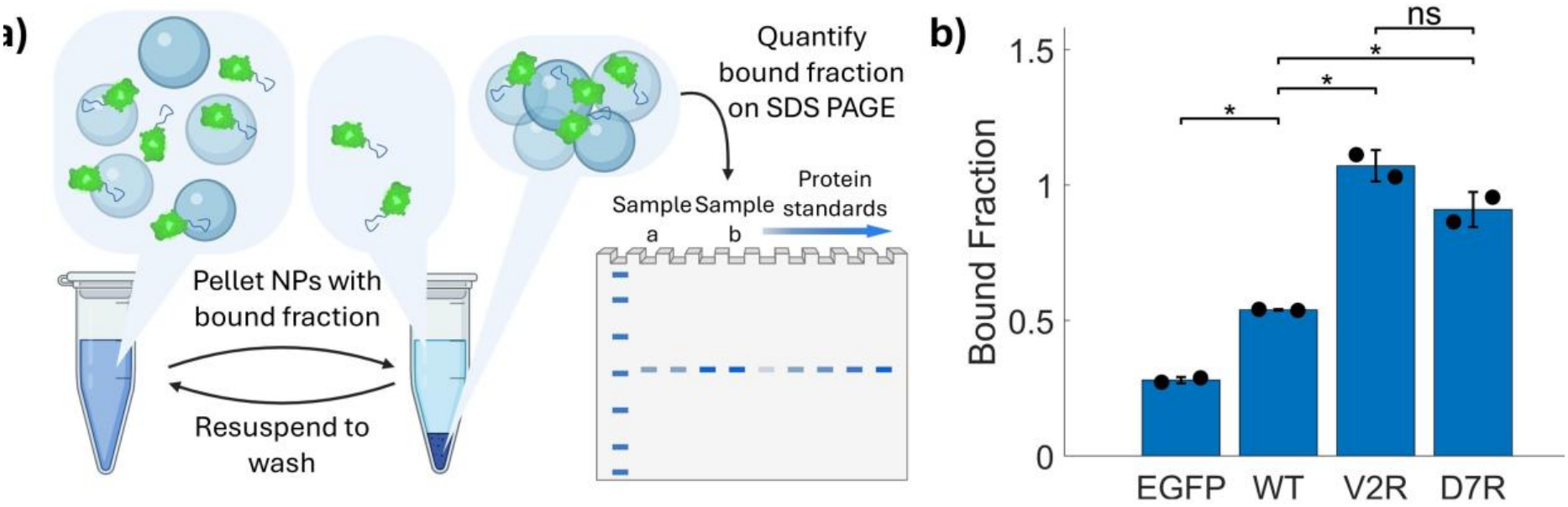
SDS-PAGE pull-down show variants improve binding to PU nanoparticles: a) Schematic of the NP pulldown assay. To quantify binding independently of fluorescence and demonstrate binding of PU NPs, a pull-down assay was performed. The bound and washed fraction was quantified using Coomassie stain in an SDS PAGE relative to a dilution series of WT-EGFP protein. b) Bar chart showing the bound fraction. Both tested peptide variants, V2R and D7R improved binding to PU NP, compared to WT and unanchored EGFP. Bars and error bars refer to mean ± st. dev. of 2 separate experiments. Significance tested with Student’s t-test, where * refers to p < 0.05 and ns to p ≥ 0.05.

## 4 Conclusion and outlook

We present here a method that can be used to develop anchor peptides that not only bind but are specific to their target plastic when hydrophobic surface-induced aggregation is inhibited by blocking. We illustrate how unprecedented plastic specificity can be developed with phage display, by incorporating key specificity-inducing measures in the biopanning, and that binding affinity of the resulting peptide can be increased afterwards by engineering. The key outcome presented here is PUBP, with sequence WVFNNNDAMRGR, which is a novel 12-mer anchor peptide that binds PU. PUBP is the first anchor peptide with demonstrated plastic specificity, which was achieved by incorporating negative selection steps, blocking of target and plastics-optimized elution during phage display. Molecular dynamics simulations identified the crucial binding hotspots that drive molecular recognition, and are consistent with the experimental results, despite employing a different type of PU material. PUBP’s PU-binding affinity was improved by employing SSM while controlling for off-target-binding: PUBP-V2R, with sequence WRFNNNDAMRGR has a tenfold lower *K_D_* on unblocked PU than WT-PUBP, while PUBP-D7R, with sequence WVFNNNRAMRGR has a tenfold higher loading on blocked PU than WT-PUBP at 5 µM. The binding is specific towards PU over PS, PP and PET when the plastics are blocked. Binding to unblocked plastics is likely due to nonspecific hydrophobic surface interactions. Finally, we report a novel procedure for coating MTP wells with a PU film for high throughput MTP screening of binding fluorescence and couple it with both QCM-D binding quantification and a PU NP pull-down assay to demonstrate nanoparticle binding independently of fluorescence.

Further work revolves around characterizing the binding of PUBP-D7R to PU NPs in environmental samples. The off-target binding to more materials should be characterized, especially to natural carbohydrates such as cellulose, to compare the binding specificity of PUBP to that of CBMs. It is also of interest to compare PUBP’s binding to more types of PU than the aromatic polyether-based PUs used in this study (Desmopan® 9370A in phage display, Impranil® DAH for SSM and NP pulldown, Elastollan® 1190A10 000 for QCM-D and the TDI-based PU MD model described in [58]). The workflow presented here could also be applied to other plastics to develop a toolbox of specific anchor peptides which are needed in plastic NP detection assays.

An interesting finding of this study is that improvements in binding affinity do not necessarily result in proportional increases in surface coverage, as illustrated by the different adsorption properties of the PUBP-V2R and PUBP-D7R variants. While V2R exhibits the lowest apparent *K_D_* (∼ tenfold lower than that of the WT), D7R achieves the highest surface loading, as demonstrated by both fluorescence measurements and QCM-D experiments. These results suggest that binding affinity and adsorption capacity, although related, represent distinct aspects of peptide adsorption. This distinction could have important implications for future applications, since different binding properties may be advantageous depending on whether the peptides are intended for nanoparticle detection, surface functionalization, or enzyme immobilization. Consequently, the selection and further optimization of PU-binding peptides should consider the intended application when optimizing their binding affinity and surface adsorption characteristics.

## 5 Experimental

### 5.1 Materials

**Chemicals and reagents** were obtained from Sigma-Aldrich, unless stated otherwise. The Ph.D.^TM^-12 Phage Display Peptide Library and the *E. coli* K12 ER2738 cell line were ordered from New England Biolabs. PCR primers, SANGER sequencing and NGSelect Amplicons Illumina sequencing were ordered through Eurofins Genomics. Gene synthesis, cloning and plasmids were ordered through Genscript. Industry-grade natural plastic pellets (Styrolution^®^ PS 116L, DOW^TM^ LDPE 410E, SABIC^®^ HDPE M80064) for the negative selection biopanning and R6A077 PET for microtiter coating were supplied by Controlled Polymers. The two types of PU (Desmopan^®^ 9370A and Impranil^®^ DAH) were supplied by Danish Technological Institute.

#### Buffers and media used in this study

TB (50 mM tris base in MQ, pH = 7.5 if not specified), TBS (50 mM Tris buffer with 150 mM NaCl, pH = 7.5 if not specified), blocking buffer (TBS with 3 w/v% skim milk powder), TBST-X (TBS with X=0.1 or 0.5 v% Tween-20), PEG-solution (20 w/v % PEG-8000 in 2.5 M NaCl), LB (Luria Broth medium with 10 g/L bacto-tryptone, 5 g/L yeast extract, 5 g/L NaCl with 15 g/L agar for LB-agar, 7 g/L agar for LB-top-agar). TAE running buffer (40 mM tris base, 20 mM acetic acid, 1 mM EDTA).

### 5.2 Phage display

#### 5.2.1 Biopanning procedure

Plastic pellets sized 3-5 mm were washed three times in 96 % EtOH and six times in TBS buffer, followed by blocking in 5 ml blocking buffer for 1 hour with agitation at RT in a 15 ml falcon tube. After blocking, the plastic pellets were washed five times in TBS. The amount of input phage specified below was diluted into 500 μl blocking buffer and incubated for 1 hour with agitation at RT. The blocked phage was diluted to 5 ml in TBS and added to the blocked and washed negative selection plastic pellets. After 30 min incubation at RT with agitation, the liquid fraction containing unbound phage was moved to the target plastic pellets for positive selection and incubated 30 minutes at RT with agitation. The unbound phage fraction was removed, and the target pellets washed and subjected to elution as described below. Phage fractions were stored at 4°C and amplified within a week. Amplified phages were stored with 50 % glycerol at -20 °C.

- **1^st^ pan:** Input 2e11 plaque-forming units (pfu) from NEB Ph.D.^TM^-12 Phage Display Peptide Library. Negative selection on HDPE pellets. Positive selection on PU Desmopan^®^ 9370A. Washed 5 times for 5 min in 5 ml TBST-0.1%. 1.5 ml 1 mM C12E8 in TBS was added to the phage and incubated with agitation at RT for 15 min. The plastic pellets were removed and the phage fraction diluted to 15 ml with TBS for neutralization, titering and amplification.
- **2^nd^ pan:** Input 2e11 pfu of the amplified phage eluate from 1^st^ pan. Negative selection on HDPE, LDPE and PS pellets. Positive selection on PU Desmopan^®^ 9370A. Washed 5 times for 5 min in 5 ml TBST-0.5%. 1.5 ml 5 mM C12E8 in TBS was added to the phage and incubated with agitation at RT for 15 min. The liquid phage fraction was removed and diluted to 15 ml for neutralization and titering. The pellets were then subjected to a second round of elution with 1.5 ml 50 % EtOH at RT for 15 min with agitation and the liquid phage fraction diluted to 15 ml with TBS for neutralization, titering, amplification and sequencing.
- **3^rd^ pan:** Input 1e9 pfu of the amplified EtOH-eluate from 2^nd^ pan. Negative selection on HDPE, LDPE and PS pellets. Positive selection on PU Desmopan^®^ 9370A. Washed 8 times for 10 min in 5 ml TBST-0.5% and performed elution using 1.5 ml 50 % EtOH at RT for 15 min with agitation and the liquid phage fraction diluted to 15 ml with TBS for neutralization. The diluted eluate as well as washes 4 and 8 were titered. Since only wash 4 contained phages, this fraction was amplified and sequenced.

The phage was titered and amplified according to the producer’s manual [39] as follows:

#### 5.2.2 Phage titering

200 µl of a mid-log culture of *E. coli* K12 ER2738 in LB was inoculated with 10 µl phage solution at various dilutions and incubated no more than 5 min. The infected cells were then transferred to 3 ml melted LB-top-agar, mixed and poured onto a LB-agar plates supplemented with 40 mg/L 5-Bromo-4-chloro-3-indolyl-b-D-galactoside (Xgal) and 50 mg/L isopropyl-b-D-thiogalactoside (IPTG) for blue coloration of infected cells in the bacterial lawn. The solidified plates were incubated ON at 37 °C. The next day, blue plaques were counted on cold plates, and the titer of the undiluted phage solution calculated.

#### 5.2.3 Phage amplification and purification

A mid-log *E. coli* K12 ER2738 culture in LB was diluted to OD_600_ = 0.1 in 20 ml LB in a 250 ml flask and infected with a phage aliquot. The mixture was incubated for 4.5 h at 37 °C with 250 rpm shaking. Cells were spun down at 4500 g, 4 °C for 10 min. The cell pellet was saved for NGS sequencing DNA preparation. The supernatant was spun again and the upper 80 % of the supernatant was transferred to a new tube and mixed with ¼ vol PEG-solution. Phage was allowed to precipitate ON at 4 °C. After spinning the solution at 12,000 g for 15 min at 4 °C, the supernatant was discarded. The phage pellet was resuspended in 1 ml TBS and spun 5 min in a microfuge at 13,000 rpm, 4 °C to pellet residual cells. Supernatant was transferred to a new tube and ¼ vol PEG-solution was added. The phage-PEG solution was incubated on ice for 60 min and the phage precipitated by microfuge at 13,000 rpm for 10 min at 4 °C. The supernatant was discarded and the phage pellet resuspended in 200 μl TBS.

#### 5.2.4 Illumina NGS sequencing

##### Phage DNA preparation

Replicative form phage DNA was isolated from infected cells as described in [59], by use of GeneJET miniprep (ThermoFischer) on phage-infected *E.coli* K12 ER2738 from 5-20 ml culture (normal libraries) or 250 ml (naïve library).

##### PCR-setup and -purification

The variable peptide gene region was amplified by polymerase chain reaction (PCR), with forward-primer “ATAAACCGATACAATTAAAGGCTCC” and reverse-primer “TTTTGTCGTCTTTCCAGACGTTAG”. The PCR mix consisted of 25 µL Phusion Hot Start II High-Fidelity PCR Master Mix (ThermoFisher), 5 µL of each primer at 10 pmol/µL, 1 µL replicative form phage DNA at approx. 25 ng/µL and 14 µL autoclaved MQ water and was run through the following PCR-program: (1) Preheat for 15 s at 98 ◦C; (2) Denature for 15 s at 98 ◦C; (3) Anneal for 30 s at 63.2 ◦C; (4) Polymerize for 15 s at 72 ◦C; (5) Repeat steps 2-4 30 times; (6) Finish for 5 min at 72 ◦C; (7) Cool and hold at 4 ◦C. PCR-products were purified with the GeneJET PCR Purification Kit (ThermoFisher), with 2 extra washing steps using 70 % EtOH. DNA purity was determined by the OD 260/280 and OD 260/230 ratios as measured on a DeNovix DS-11 spectrophotometer (DeNovix). As quality control, the PCR products and purified plasmids were run with TriTrack DNA loading dye (ThermoFisher) on a 3 % agarose TAE gel with SybrSafe DNA stain at 80 V for 1 h, with GeneRuler 50 bp DNA ladder (ThermoFischer) as size marker. The gel was imaged in a GelDoc Go (Bio-Rad) (**Fig. S1**).

##### Illumina NGS

The purified PCR-products were sequenced at Eurofins with adaptor-ligation service and paired-end Illumina sequencing (150 bp paired end reads) through the NGSelect Amplicons service.

#### 5.2.5 NGS data analysis

##### Pairing reads with quality control

The paired fastq sequencing results were merged and cleaned by running them through the Switch’n’Merge script (available at [60]). This script switches forward/reverse reads between the two fastq files and merges the read-pairs. It deletes any pair that cannot be aligned, does not contain the endflank sequence, has too short an insert or contains mismatches in the insert. The output is a new fastq-file containing the merged reads 5’-3’. The quality control of the script was inspired by [34].

##### NNK codon control and normalization

The merged and cleaned sequences were run through the PHASTpep software [44]. Modifications to the script are described at https://github.com/NML-Git/SwitchAndMerge/tree/main/PHASTpep_compatibility. PHASTpep part 1 was run with input variable region length 12 aa and check-marked ’NEB PhD library’. This program controls NNK-codon pattern and variable region length and translates the nt-sequences. It outputs the unique aa-sequences and their frequencies which are used as input for PHASTpep part 2 which normalizes the panned phage libraries to a reference library. The reference library was the sequenced naïve phage library, truncated to exclude all sequences below 10 occurrences, to avoid low-count normalization distortion. As output, each unique sequence “i”, gets a normalized abundance defined as 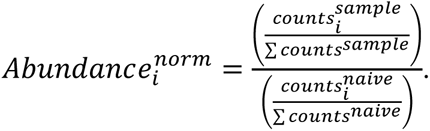 This method normalizes sequence counts both against the cleaned read-depth of the sample library (to get relative sequence abundance rather than sequence count) and against the amplification-bias seen by overrepresentation in the naïve library (to get a normalized abundance). If a given sequence is not present in the naïve library, it will be normalized to the lowest present naïve count instead, which is 10 in the truncated naïve library.

#### 5.2.6 Evaluating NGS results

##### Diversity figures

To illustrate the abundance of the best scoring sequences against the diversity of the full library, diversity figures were created using the MATLAB script PlotDiversity.m. The script groups the unique sequences by their abundance (or counts) and plots each group by the fraction of the library covered relative to the number of unique sequences in that group.

##### Motif-search

To determine whether repeating motifs are present in the library, we ran the MATLAB script SearchForRepeats.m, With this script, the 300 highest abundance peptides are compared to the rest of the library to search for matches: The last 10 amino acids (to allow for 2aa motif shifts) of the best peptides are systematically compared to rest of the library and up to 3 mismatches are allowed to be defined as a motif-match. Motifs are then compared to the list of known amp-TUPs (**Fig. S3**) and excluded if they match. The remaining motifs-of-interest are subjected to a more in-depth search for against both the N-terminal and C-terminal 10 aa submotifs, with the MATLAB script ShowRepeatResults.m, which outputs every match. (Shown in **Table S3**).

##### Sequence Logo

To illustrate the conserved motif(s), a sequence logo was created from all the matches to the top-scoring peptide using the webserver seq2logo described in [61]. The settings used were logo type Shannon, clustering method Hobohm1 with threshold 0.63, weight on prior 0, information content unit bits and Seq2Logo default colormap.

### 5.3 EGFP anchoring and mutagenesis

#### 5.3.1 Protein expression and purification

Genes were synthesized and cloned into pET28a plasmid by Genscript. Construct designs are described in **Table S4-S5**. Plasmids were electroporated into *E. coli* BL21-DE3 and single colonies were picked from ON agar plates containing 50 µg/ml kanamycin for ON precultures. Between 50 ml and 1 L LB was inoculated with 1-2 % preculture and grown at 37 °C with shaking until OD_600_ reached 0.5-0.8 at which point the culture was induced with 0.1 mM IPTG and grown at 18 °C with shaking ON. Cells were harvested and solubilized in 25 ml lysis buffer (TBS pH 8 with 16 mM imidazole, 5 units DNase and cOmplete^TM^ ULTRA mini protease inhibitor cocktail (Roche)) per liter medium. The cells were then subjected to lysis by ultrasonication (10 sec on, 10 sec off, total time 7 min) while on ice and clarified by spinning at 12000g for 20 min followed by filtering through a 0.45 μm filter. The lysate was loaded onto Ni-NTA Agarose beads (MCLAB) and washed in 3 ColVol washing buffer 1 (TBS pH 8 with 16 mM imidazole) and 5 ColVol washing buffer 2 (TBS pH 8 with 50 mM imidazole). The protein was eluted in TBS pH 8 with 300 mM imidazole and buffer exchanged into TB, pH 7.5, using either ON dialysis or PD-10 desalting column (Cytiva). Protein concentration was calculated by measuring absorption at 280 nm on a DeNovix DS-11 spectrophotometer (DeNovix) and determining the mass and extinction coefficient for each protein sequence using the ExPASy ProtParam webserver https://web.expasy.org/protparam/ [62].

#### 5.3.2 Plastic fluorescence binding assay

##### Preparation of microtiter plates

300 μl of 1 v% Impranil DAH ® dissolved in warm EtOH was added to wells of a black PP plate (Greiner 655209) and evaporated by incubating 1.5 hours on a plate heater at 95 °C. All wells were washed in 200 μl TB, 600 rpm, 25 °C for 20 minutes, buffer removed and auto fluorescence of the PU film measured with the same settings as the final EGFP fluorescence measurement.

PP binding was quantified in black PP plates (Greiner 655209). PS binding was quantified in black PS plates with/without transparent bottom (Corning 3631 or Greiner 655076). PET coating of microtiter plate was made by adding 40 µl of 1 v% PET dissolved ON in HFIP (hexafluoroisopropanol) to wells of a black PP plate (Greiner 655209) and evaporated ON in a fume hood with gentle swirling. All plates were washed and the autofluorescence measured in the same manner as for PU.

For binding assays with milk blocking, 200 μl 3 w/v% skim milk powder in TB were added to washed wells and incubated for 1 h at 37 °C with shaking, followed by 3 washes prior to the autofluorescence measurement.

##### Binding measurement

Varying concentrations of peptide-EGFP (0 + 5-5000 nM) was added to wells in 100 μl TB and incubated for 30 min, 600 rpm, 25 °C. All measurements were performed on a CLARIOstar plate reader (BMG LABTECH), ex 470-15 nm, em 515-20 nm. Initial fluorescence was measured for quality control at gain 500, 4 mm circular average, before liquid was removed and bound protein washed in 3x 200 μL TB, for 5 min at 600 rpm, 25 °C. The final EGFP-fluorescence was measured in a surface matrix scan of 8×8 spots in a 4 mm wide raster, gain 1500.

##### Data analysis

Any wells with matte surface indicating peeling PU film were excluded. The matrix scans were controlled for outliers indicating paper dust which were excluded from the calculation of the mean for that well (MARS Data Analysis Software, BMG Labtech) prior to data export. The autofluorescence of individual wells was subtracted from the final binding fluorescence, followed by subtraction of the average 0 nM protein background. Binding curves were fitted to the Langmuir isotherm: 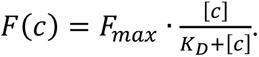

The peptide variant construct expression, purification and characterization was performed at two different institutions. The WT peptide construct was characterized at both institutions for comparison with the variants. Both WT datasets are shown in **Fig. 2a-b** and used to calculate the reported fit parameters. The resulting confidence interval is therefore relatively broad compared to the variants.

#### 5.3.3 SSM Library generation

##### Degenerate PCR

The SSM library for each position was created using degenerate primers containing NNK codon at the position-of-interest. Primer sequences are available in **Table S7**. The PCR mix consisted of 20 μl MQ water, 2 μl of fwd and rev primer at 10 μM, 1 μl template plasmid (1 ng/μl) and 25 μl VeriFi ® 2x Mix (PCR Biosystems). The PCR mix was cycled through the following PCR-program: (1) Preheat for 1 min at 95 °C; (2) Denature for 15 s at 95 °C; (3) Anneal for 30 s at the lower T_Anneal_; (4) Polymerize for 3 min 30 sec at 72 °C; (5) Repeat steps 2-4 30 times; (6) Finish for 5 min at 72 °C; (7) Cool and hold at 4 °C. The PCR mix was run on a 1 % agarose in TAE with TriTrack loading dye and stained with ROTI-GelStain (Carl Roth GmbH). PCR products were treated with DpnI (New England Biolabs) for 1 h at 37 °C to remove template DNA and purified using NucleoSpin PCR Clean-up kit (Macherey-Nagel).

##### Cloning

100 ng of the PCR product was electroporated into 10-beta electrocompetent *E. coli* (NEB, C3020K). After incubation for 1 hour at 37 °C in outgrowth medium (NEB), the electroporated cells were moved to 5 ml LB with 50 µg/ml kanamycin and grown at 37 °C ON with shaking. The repaired plasmids were recovered by plasmid prep (NucleoSpin, Macherey-Nagel) and electroporated into expression line *E. coli* BL21-DE3. The transformed cells were spread evenly on agar plates and grown ON. 5 colonies were picked for ON growth followed by plasmid minipreps and SANGER sequencing to control correct library generation.

##### Library colony plates

Single colonies from the SSM library were transferred to 150 μl LB-kanamycin in F-bottom PS 96-well plates (Greiner 655101) to make a preculture plate. Each plate contained 4 WT controls on one diagonal and 4 EGFP controls on the other diagonal. For each SSM library two plates were made containing a total of 176 variant strains corresponding to a codon coverage of 5.5, reasonably covering all possible amino acid substitutions [63]. The preculture plates were incubated ON at 37 °C, 900 rpm, in 70 % humidity with taped sides to limit evaporation, before being used to inoculate the expression plate and was then stored with 25 % glycerol at -70 °C for variant recovery.

#### 5.3.4 SSM testing

##### Library expression and screening

To make the expression plate, 5 μl of each strain on the preculture plate was used to inoculate 130 μl LB-kanamycin in a new V-bottom PS plate (Greiner 651101). The expression plate was grown at 37 °C, 900 rpm, 70 % humidity for 2 hours before addition of 15 μl IPTG (final concentration 0.1 mM). The plate was then incubated at 20 °C, 900 rpm, 70 % humidity, ON. The cells were harvested by spinning the plates at 2750 g for 30 min at 4 °C and cell pellets frozen for minimum 1 h at -70 °C. The pellets were resuspended in 150 μl lysis buffer (TB, 1.5 mg/ml lysozyme, 1 U/ml DNase I (ThermoFisher Scientific), cOmpleteTM ULTRA protease inhibitor cocktail (Roche)) and incubated for 1 h at 37 °C and 900 rpm, 70 % humidity. The lysate was clarified by centrifuging for 30 min at 2750g, 4 °C. 80 μl clarified lysate was moved to a separate well and mixed. The binding assay was performed as described above with 10 μl of clarified lysate in 90 μl TB. Binding in each variant well was normalized to the mean of the 4 WT wells. Initial fluorescence was used to control expression levels, which corresponded to approx. 500-650 nM.

##### CV of binding assay

The coefficient of variation for the binding assay was determined by performing the binding assay on an all-WT plate. The CV was calculated to be 15.1 %, which is acceptable for variant testing (**Fig. S19**).

##### Repeat tests of variants-of-interest

Variants with high PU binding in the initial screen were re-expressed and measured in 3 repeats. Binding was compared on PU, PP and PS using the same lysate. Variants-of-interest were grown in a 5 ml LB culture ON, subjected to plasmid miniprep (NucleoSpin, Macherey-Nagel) and sent to Eurofins for SANGER sequencing.

### 5.4 Molecular dynamics

Initial structures of the protein constructs were predicted using AlphaFold (pTM: 0.68-0.83) [64]. These structures served as initial coordinates for all-atom molecular dynamics simulations. All constructs were parameterized with AMBER ff14SB [65], solvated with the TIP3P water model [66] (with at least a 2 nm distance to the periodic image), and neutralized with Na⁺ and Cl⁻ ions to a concentration of ≈45 mM (system coordinates are given in the SI). Systems were minimized in a series of steps to preserve the AlphaFold geometries, followed by successive NVT and NPT equilibration phases (200 ps and 1 ns, respectively) with progressively weakened protein restraints (from 1000 to 200 kJ·mol^−1^·nm^−1^) to reach target temperature (298.15 K) and pressure (1 bar) ensembles.

For the main construct (PUBP-EGFP), five independent simulation replicas of 1 μs each were performed. The remaining constructs (EGFP-PUBP, EGFP-3PUBP and EGFP-PUBP-flex) were simulated for 100 ns in single replicas. Conformational clustering of the PUBP-EGFP construct identified five representative geometries for subsequent adsorption simulations. Unsupervised clustering analysis was conducted using the Gaussian Mixture Models approach on the PCA vectors obtained for the backbone of residues 1-59. Adsorption onto a PU surface (TDI-based polyurea cross-linked with a three-armed polypropylene oxide polyol, parameterized with GAFF2 [67]) was simulated for 500 ns per cluster representative. The PU surface was used as previously prepared [58], and consisted of 100 polyol and 150 polyurea chains, with 60% of crosslinks formed between polyols and polyurea, previously equilibrated in the NPT ensemble at 300K and 1 bar. The PU surface and protein centers of mass were initially separated by approximately 5 nm (in the same orientation as extracted from the MD simulations) and restrained harmonically (with a force of 1000 kJ·mol^−1^·nm^−1^ and a pulling rate of 0.02 nm·ps^−1^) during NVT/NPT equilibration (5 ns and 2.5 ns, respectively) prior to production runs.

All simulations employed a 2.0 fs timestep with periodic boundary conditions and using LINCS constraints on bonds involving hydrogen atoms. Electrostatic and van der Waals interactions were cut off at 1.0 nm. Long-range electrostatics were treated using particle mesh Ewald (PME) summation (fourth-order spline, 0.125 nm grid spacing). Long-range dispersion corrections were applied to energy and pressure. Temperature control used velocity-rescaling (298.15 K), while pressure was maintained at 1 bar with the C-rescale barostat (isotropic coupling for solvent simulations; semi-isotropic x-y/z coupling for adsorption simulations). All MD simulations were performed using GROMACS 2024.4 [68].

Footprint analysis: Trajectory frames were extracted every 5 ns from the last 100 ns of the PU adsorption simulations. All atoms of the PUBP-EGFP construct were projected onto the plane of the PU surface using Bondi van der Waals radii. The footprint was defined as the area of the convex hull of the projected atomic discs. The contact area was obtained from the projected atoms within 4.5 Å of PU. The barrel tilt was defined as the angle between the surface normal and the principal axis of the Cα atoms of the EGFP β-barrel. The theoretical maximum coverages of a single layer were calculated as 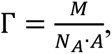 where *M* = 33.1 *kD_a_* and *A* the footprint area, assuming the footprints fully tile the surface. This is a strict upper bound, as random, irreversible adsorption saturates at a substantially lower coverage [69].

### 5.5 QCM-D

To compare binding of PUBP mutants V2R and D7R with the WT PUBP, adsorption and desorption of the EGFP-fused peptides to a PU-coated crystal were measured in real time, using a QSense E4 QCM-D instrument with 4 parallel flow modules (Biolin Scientific, Gothenburg, Sweden). The sensors coated with Elastollan® 1190A10 000, an ether-based TPU, were acquired from Biolin Scientific.

Sensors were equilibrated in filtered, degassed buffer (50 mM Tris-HCl, pH 7.4) until the baselines stabilized. Protein (50 nM in buffer) was flowed over the equilibrated sensors for approximately 1 h (46-63 min) to measure adsorption, followed by buffer for an hour (desorption), at 50 µl/min and 20 degrees. Between runs, sensors were cleaned with 1 % SDS for 30 min, followed by Milli-Q water for 1 h.

Frequency (Δf) and dissipation (Δd) shifts are reported for the 5th overtone (25 MHz). All layers were rigid (ΔD/−Δf ≤ 1.3 × 10⁻⁷ Hz⁻¹, well below the 4 × 10⁻⁷ Hz⁻¹ cutoff described in [57]). Adsorbed mass was therefore calculated with the Sauerbrey equation, Δm = −C·Δf/n (C = 17.7 ng cm⁻² Hz⁻¹). To compare runs of different length, adsorbed mass was taken 45 min after injection and remaining mass 60 min after the start of the wash, as these were the longest time-points covered by all runs. Initial adsorption rate was calculated based on the slope of binding in the first 1 min. Each construct was measured on four sensors in parallel. WT, V2R and D7R were each measured in two independent sessions on different days (n = 7–8 sensors; one WT sensor was excluded because of measurement fail), and EGFP in one session (n = 4). Values are given as mean ± SD. Each variant and EGFP was compared with WT, and D7R with V2R, using a two-sided Welch’s t-test.

### 5.6 Nanoparticle pull-down quantification

#### Preparation of PU NPs

1 ml of a 1:10 dilution of Impranil DAH ® in TB was washed 3 times by spinning down for 10 min at 10,000 rpm in a tabletop microfuge. The supernatant was removed and the nanoparticle pellet resuspended in 1 ml TB. After the 3^rd^ wash, the resuspended nanoparticles were filtered through a cellulose paper to remove aggregates, and the NP-concentration was gravimetrically determined by evaporating 0.5 ml NP-solution ON at 95 °C and determining the weight of remaining NPs. NP-size distribution was measured using Dynamic Light Scattering of a dilute sample on a Zetasizer Nano (Malvern Panalytical).

#### NP pulldown, fluorescence measurement and SDS-PAGE

500 μl of Peptide-EGFP at 50 nM and 0.9 mg/ml washed NPs in TB were incubated for 30 min at 25 °C and 300 rpm. The NPs were spun down for 10 min at 10,000 rpm in a tabletop microfuge before resuspension in 500 μl fresh TB. The NPs were spun down again and resuspended in 100 μl fresh TB and moved to a nonbinding plate (Greiner 655900). EGFP fluorescence was measured on a CLARIOstar plate reader (BMG LABTECH) with settings gain 1500, 4 mm circular average, ex 470-15 nm, em 515-20 nm. 30 μl of the protein-NP sample was mixed with 6 μl 6x SDS loading dye (0.1 g/ml SDS, 0.12 ml/ml 0.5 M TrisCl at pH 6.8, 0.4 g/ml glycerol, bromophenol blue, 0.1 g/ml 2-mercapto-ethanol) and incubated at 95 °C for 5 min. 8 μl of protein-NP samples and a WT protein-dilution series was run on 4-20 % Bis-Tris PAGE gel (Millipore) at 120 V for 75 min. The gel was stained used Coomassie Blue stain (7 % Acetic Acid, 5 % EtOH, 1g/L Coomassie Brilliant Blue G250) for 1 h and destained (5 % Acetic Acid, 5 % EtOH) ON. The SDS PAGE was imaged using a GelDoc Go (Bio-Rad) and band intensities were quantified in FIJI [70] with background subtraction (50-pixel rolling ball algorithm). Linear regression of WT-protein standards was used to calculate protein-content in the unknown samples (**Fig. S30**).

## 6 CRediT Author Contribution Statement

**Nanna Miang Lyngsø:** Investigation, Methodology, Conceptualization, Formal Analysis, Software, Visualization, Writing – original draft.

**Alexandre Pinto:** Investigation (MD), Methodology (MD), Formal analysis (MD), Visualization (MD), Writing – original draft (MD section).

**Andreas Møllebjerg:** Investigation (QCM), Methodology (QCM), Formal analysis (QCM), Visualization (QCM), Writing – original draft (QCM section).

**Nicolai Petersen:** Investigation (QCM), Methodology (QCM), Formal analysis (QCM), Writing – review and editing.

**Maria J. Ramos:** Methodology (MD), Supervision (MD), Resources (MD), Writing – review and editing.

**Lilin Feng:** Methodology (SSM), Supervision (SSM), Writing – review and editing.

**Ulrich Schwaneberg:** Methodology (SSM), Resources (SSM).

**Daniel E. Otzen:** Conceptualization, Project administration, Funding acquisition, Resources, Supervision, Writing – review and editing.

## 8 Data availability

The data supporting this article have been included as part of the Supplementary Information. Code used for NGS data processing are available at https://github.com/NML-Git/SwitchAndMerge/releases/tag/v1.0.0 and https://github.com/LindseyBrinton/PHASTpep/commit/86a59ee8887dae43b6a5b3d9b5a480e4be3f9e9d. Use of the code is described in the supplementary text.

## 9 Acknowledgements

The authors would like to thank Majbritt Hauge Kyneb for her advice on how to increase the stringency of the biopanning and Raghda Singab for her expertise on fluorescent plastic film assays.

This work was supported by the Independent Research Fund Denmark, Grant 0217-00125A. The graphical abstract and Fig. 8 were partially created with BioRender.com.

Generative AI has been used to write and refine data treatment code and visualization scripts used in this work. All uses were conceived and validated by the authors.

## Acronyms

Amp-TUP: amplification related target-unrelated-peptide, a false positive sequence in phage display.
C12E8: Octaethylene glycol monododecyl ether, a nonionic surfactant
CBM: Carbohydrate Binding Module
EGFP: enhanced green fluorescent protein
IPTG: isopropyl-b-D-thiogalactoside
LCI: Anchor peptide “Liquid Chromatography peak I”.
MTP: micro-titer-plates
MD: molecular dynamics
NGS: next-generation sequencing
NP: nanoparticle
pfu: plaque-forming units, measure of phage amount
PP: polypropylene
PS: polystyrene
PU: polyurethane
PUBP: polyurethane binding peptide
PURase: PU-degrading enzyme
QCM-D: Quarts Crystal Microbalance with Dissipation
RT: room temperature
SSM: site-saturation mutagenesis
TUP: target-unrelated peptide, a false positive sequence in phage display.

References [24, 44, 60, 70, 71] are cited in SI.

## References

1. Geyer, R., J.R. Jambeck, and K.L. Law, Production, use, and fate of all plastics ever made. Sci Adv, 2017. 3(7): p. e1700782. 10.1126/sciadv.1700782.

2. Brahney, J., et al., Constraining the atmospheric limb of the plastic cycle. Proc Natl Acad Sci U S A, 2021. 118(16). 10.1073/pnas.2020719118.

3. Gewert, B., M.M. Plassmann, and M. MacLeod, Pathways for degradation of plastic polymers floating in the marine environment. Environ Sci Process Impacts, 2015. 17(9): p. 1513–21. 10.1039/c5em00207a.

4. Park, E.J., et al., Repeated-oral dose toxicity of polyethylene microplastics and the possible implications on reproduction and development of the next generation. Toxicol Lett, 2020. 324: p. 75–85. 10.1016/j.toxlet.2020.01.008.

5. Botterell, Z.L.R., et al., Bioavailability and effects of microplastics on marine zooplankton: A review. Environ Pollut, 2019. 245: p. 98–110. 10.1016/j.envpol.2018.10.065.

6. Kopatz, V., et al., Micro- and Nanoplastics Breach the Blood-Brain Barrier (BBB): Biomolecular Corona’s Role Revealed. Nanomaterials (Basel), 2023. 13(8). 10.3390/nano13081404.

7. Nihart, A.J., et al., Bioaccumulation of microplastics in decedent human brains. Nat Med, 2025. 31(4): p. 1114–1119. 10.1038/s41591-024-03453-1.

8. Mao, M., et al., Material-specific binding peptides empower sustainable innovations in plant health, biocatalysis, medicine and microplastic quantification. Chem Soc Rev, 2024. 53(12): p. 6445–6510. 10.1039/d2cs00991a.

9. Schwaferts, C., et al., Methods for the analysis of submicrometer- and nanoplastic particles in the environment. Trac-Trends in Analytical Chemistry, 2019. 112: p. 52–65. 10.1016/j.trac.2018.12.014.

10. Bauten, W., et al., Plastibodies for multiplexed detection and sorting of microplastic particles in high-throughput. Sci Total Environ, 2023. 860: p. 160450. 10.1016/j.scitotenv.2022.160450.

11. Gagne, F., M. Gauthier, and C. Andre, Plastic Analysis with a Plasmonic Nano-Gold Sensor Coated with Plastic-Binding Peptides. J Xenobiot, 2024. 14(2): p. 690–700. 10.3390/jox14020040.

12. Ahn, S., et al., Peptide-Decorated Microneedles for the Detection of Microplastics. Biosensors (Basel), 2024. 14(3). 10.3390/bios14030140.

13. Kari, J., et al., Sabatier Principle for Interfacial (Heterogeneous) Enzyme Catalysis. Acs Catalysis, 2018. 8(12): p. 11966–11972. 10.1021/acscatal.8b03547.

14. Graham, R., et al., Enhanced enzymatic hydrolysis of pretreated polyester textile at high solids loading through fusion with a carbohydrate binding module. Bioresour Technol, 2026. 446: p. 134174. 10.1016/j.biortech.2026.134174.

15. Kong, D., et al., Enhanced biodegradation activity toward polyethylene by fusion protein of anchor peptide and Streptomyces sp. strain K30 latex clearing protein. Int J Biol Macromol, 2024. 264(Pt 1): p. 130378. 10.1016/j.ijbiomac.2024.130378.

16. Islam, S., et al., Targeting microplastic particles in the void of diluted suspensions. Environ Int, 2019. 123: p. 428–435. 10.1016/j.envint.2018.12.029.

17. Lu, Y., et al., Directed Evolution of Material Binding Peptide for Polylactic Acid-specific Degradation in Mixed Plastic Wastes. ACS Catal, 2023. 13(19): p. 12746–12754. 10.1021/acscatal.3c02142.

18. The Plastics-Active Enzymes Database. [cited 2026 June]; Available from: https://www.pazy.eu/plastics.

19. Plastics Europe AISBL, Plastics the Fast Facts 2025. 2025

20. Rotilio, L., et al., Novel bacterial urethanases expand the enzymatic landscape for polyurethane degradation. Chem Circularity, 2026( ). 10.1016/j.checir.2026.100169.

21. Bendtsen, M.K., et al., Environmental Identification of Novel Enzymes for Polyurethane and Polyamide Degradation. Angew Chem Int Ed Engl, 2026: p. e6159643. 10.1002/anie.6159643.

22. Singab, R.A., S. Meng, and U. Schwaneberg, LCI Engineering for Improved Polystyrene Binding: The Impact of Aromatic Amino Acid Substitutions. ACS Omega, 2025. 10(40): p. 47227–47236. 10.1021/acsomega.5c06026.

23. Wang, D., et al., Engineered Anchor Peptide LCI with a Cobalt Cofactor Enhances Oxidation Efficiency of Polystyrene Microparticles. Angew Chem Int Ed Engl, 2024. 63(13): p. e202317419. 10.1002/anie.202317419.

24. Retnadhas, S., E.L. Hegg, and D.C. Ducat, Plastic-binding peptides as anchors for protein scaffolds on synthetic plastics: opportunities and challenges. RSC Adv, 2025. 15(48): p. 41115–41128. 10.1039/d5ra06185g.

25. Lu, Y., et al., A Competitive High-Throughput Screening Platform for Designing Polylactic Acid-Specific Binding Peptides. Adv Sci (Weinh), 2023. 10(29): p. e2303195. 10.1002/advs.202303195.

26. Rubsam, K., et al., KnowVolution of the Polymer-Binding Peptide LCI for Improved Polypropylene Binding. Polymers (Basel), 2018. 10(4). 10.3390/polym10040423.

27. Dedisch, S., et al., Matter-tag: A universal immobilization platform for enzymes on polymers, metals, and silicon-based materials. Biotechnol Bioeng, 2020. 117(1): p. 49–61. 10.1002/bit.27181.

28. Noth, M., et al., A peptide-based coating toolbox to enable click chemistry on polymers, metals, and silicon through sortagging. Biotechnol Bioeng, 2021. 118(4): p. 1520–1530. 10.1002/bit.27666.

29. Zhao, J., et al., Gold nanoparticles-anchored peptides enable precise colorimetric estimation of microplastics. iScience, 2023. 26(6): p. 106823. 10.1016/j.isci.2023.106823.

30. Rennison, A.P., et al., A High-Throughput Investigation of the Binding Specificity of Carbohydrate-Binding Modules for Synthetic and Natural Polymers. ChemSusChem, 2025. 18(16): p. e202500468. 10.1002/cssc.202500468.

31. Rennison, A.P., P. Westh, and M.S. Moller, Protein-plastic interactions: The driving forces behind the high affinity of a carbohydrate-binding module for polyethylene terephthalate. Sci Total Environ, 2023. 870: p. 161948. 10.1016/j.scitotenv.2023.161948.

32. Swaminathan, S. and Y. Cui, A mild deposition of metallic materials on a plastic film enabled by phage display peptides. Rsc Advances, 2016. 6(18): p. 14589–14592. 10.1039/c5ra25429a.

33. Feng, B., et al., A novel affinity ligand for polystyrene surface from a phage display random library and its application in anti-HIV-1 ELISA system. Biologicals, 2009. 37(1): p. 48–54. 10.1016/j.biologicals.2008.10.002.

34. Juds, C., et al., Combining Phage Display and Next-Generation Sequencing for Materials Sciences: A Case Study on Probing Polypropylene Surfaces. J Am Chem Soc, 2020. 142(24): p. 10624–10628. 10.1021/jacs.0c03482.

35. Sieber, A., et al., Phage display screening for highly specific nickel-and cobalt-binding peptides for bio-recovery of metals. Waste Manag, 2025. 208: p. 115145. 10.1016/j.wasman.2025.115145.

36. Seker, U.O. and H.V. Demir, Material binding peptides for nanotechnology. Molecules, 2011. 16(2): p. 1426–51. 10.3390/molecules16021426.

37. Care, A., P.L. Bergquist, and A. Sunna, Solid-binding peptides: smart tools for nanobiotechnology. Trends Biotechnol, 2015. 33(5): p. 259–68. 10.1016/j.tibtech.2015.02.005.

38. Jaroszewicz, W., et al., Phage display and other peptide display technologies. FEMS Microbiol Rev, 2022. 46(2). 10.1093/femsre/fuab052.

39. New England BioLabs. NEB product manual E8100S, E8101S, E8110S, E8111L, E8120S. Version 5.0. [cited 2023 September]; Available from: https://international.neb.com/products/e8110-phd-12-phage-display-peptide-library-kit#Protocols,%20Manuals%20&%20Usage_Manuals.

40. Bakhshinejad, B., et al., Phage display biopanning and isolation of target-unrelated peptides: in search of nonspecific binders hidden in a combinatorial library. Amino Acids, 2016. 48(12): p. 2699–2716. 10.1007/s00726-016-2329-6.

41. Matochko, W.L., et al., Prospective identification of parasitic sequences in phage display screens. Nucleic Acids Res, 2014. 42(3): p. 1784–98. 10.1093/nar/gkt1104.

42. Vodnik, M., et al., Phage display: selecting straws instead of a needle from a haystack. Molecules, 2011. 16(1): p. 790–817. 10.3390/molecules16010790.

43. Braun, R., et al., Application of Next Generation Sequencing (NGS) in Phage Displayed Peptide Selection to Support the Identification of Arsenic-Binding Motifs. Viruses, 2020. 12(12). 10.3390/v12121360.

44. Brinton, L.T., et al., PHASTpep: Analysis Software for Discovery of Cell-Selective Peptides via Phage Display and Next-Generation Sequencing. PLoS One, 2016. 11(5): p. e0155244. 10.1371/journal.pone.0155244.

45. Adey, N.B., et al., Characterization of phage that bind plastic from phage-displayed random peptide libraries. Gene, 1995. 156(1): p. 27–31. 10.1016/0378-1119(95)00058-e.

46. Lyngsø, N.M. and D.E. Otzen, Optimizing phage elution for biopanning of plastic materials. Biochemical and Biophysical Research Communications, 2026. 829. 10.1016/j.bbrc.2026.154187.

47. ThermoFisher Scientific *ELISA Assay: Principles, Types, and Applications*. [cited 2026 June ]; Available from: https://www.thermofisher.com/dk/en/home/life-science/protein-biology/protein-biology-learning-center/protein-biology-resource-library/pierce-protein-methods/overview-elisa.html.

48. Kumada, Y., et al., Screening and characterization of affinity peptide tags specific to polystyrene supports for the orientated immobilization of proteins. Biotechnol Prog, 2006. 22(2): p. 401–5. 10.1021/bp050331l.

49. Wang, Y., et al., One-step surface modification of polyurethane using affinity binding peptides for enhanced fouling resistance. J Biomater Sci Polym Ed, 2015. 26(8): p. 459–67. 10.1080/09205063.2015.1023242.

50. Qiang, X., et al., Discovery of a polystyrene binding peptide isolated from phage display library and its application in peptide immobilization. Sci Rep, 2017. 7(1): p. 2673. 10.1038/s41598-017-02891-x.

51. Vodnik, M., B. Strukelj, and M. Lunder, HWGMWSY, an unanticipated polystyrene binding peptide from random phage display libraries. Anal Biochem, 2012. 424(2): p. 83–6. 10.1016/j.ab.2012.02.013.

52. Ji, Y., et al., Anchor peptides promote degradation of mixed plastics for recycling. Methods Enzymol, 2021. 648: p. 271–292. 10.1016/bs.mie.2020.12.027.

53. Rabe, M., D. Verdes, and S. Seeger, Understanding protein adsorption phenomena at solid surfaces. Adv Colloid Interface Sci, 2011. 162(1-2): p. 87–106. 10.1016/j.cis.2010.12.007.

54. Serizawa, T., T. Sawada, and T. Kitayama, Peptide motifs that recognize differences in polymer-film surfaces. Angew Chem Int Ed Engl, 2007. 46(5): p. 723–6. 10.1002/anie.200603212.

55. Serizawa, T., P. Techawanitchai, and H. Matsuno, Isolation of peptides that can recognize syndiotactic polystyrene. Chembiochem, 2007. 8(9): p. 989–93. 10.1002/cbic.200700133.

56. Luka, J., et al., Toward Material-Specific Peptides From in Silico Guided Peptide Engineering to Target PET in the Presence of PS. Adv Sci (Weinh), 2026: p. e77104. 10.1002/advs.77104.

57. Reviakine, I., D. Johannsmann, and R.P. Richter, Hearing what you cannot see and visualizing what you hear: interpreting quartz crystal microbalance data from solvated interfaces. Anal Chem, 2011. 83(23): p. 8838–48. 10.1021/ac201778h.

58. Pinto, A.V., P.A. Fernandes, and M.J. Ramos, (Preprint) Microphase Separation and Water Accessibility in Crosslinked Polyurethanes. chemrxiv.org, 2026. 10.26434/chemrxiv.15007171/v2.

59. Green, M.R. and J. Sambrook, Preparation of Double-Stranded (Replicative Form) Bacteriophage M13 DNA. Cold Spring Harb Protoc, 2017. 2017(11). 10.1101/pdb.prot093443.

60. Lyngsø, N.M., SwitchAndMerge, version 1.0.0. 2026: Available from: https://github.com/NML-Git/SwitchAndMerge/releases/tag/v1.0.0. p. SwitchAndMerge, version 1.0.0, Available from: https://github.com/NML-Git/SwitchAndMerge/releases/tag/v1.0.0

61. Thomsen, M.C. and M. Nielsen, Seq2Logo: a method for construction and visualization of amino acid binding motifs and sequence profiles including sequence weighting, pseudo counts and two-sided representation of amino acid enrichment and depletion. Nucleic Acids Res, 2012. 40(Web Server issue): p. W281-7. 10.1093/nar/gks469.

62. Gasteiger, E., et al., *Protein Identification and Analysis Tools on the ExPASy Server*, in The Proteomics Protocols Handbook, J.M. Walker, Editor. 2005, Humana Press. p. 571–607. 10.1385/1-59259-890-0:571.

63. Siloto, R.M.P. and R.J. Weselake, Site saturation mutagenesis: Methods and applications in protein engineering. Biocatalysis and Agricultural Biotechnology, 2012. 1(3): p. 181–189. 10.1016/j.bcab.2012.03.010.

64. Abramson, J., et al., Accurate structure prediction of biomolecular interactions with AlphaFold 3. Nature, 2024. 630(8016): p. 493–500. 10.1038/s41586-024-07487-w.

65. Maier, J.A., et al., ff14SB: Improving the Accuracy of Protein Side Chain and Backbone Parameters from ff99SB. J Chem Theory Comput, 2015. 11(8): p. 3696–713. 10.1021/acs.jctc.5b00255.

66. Jorgensen, W.L., et al., Comparison of simple potential functions for simulating liquid water. The Journal of Chemical Physics, 1983. 79(2): p. 926–935. 10.1063/1.445869.

67. He, X., et al., A fast and high-quality charge model for the next generation general AMBER force field. J Chem Phys, 2020. 153(11): p. 114502. 10.1063/5.0019056.

68. Abraham, M.J., et al., GROMACS: High performance molecular simulations through multi-level parallelism from laptops to supercomputers. SoftwareX, 2015. 1-2: p. 19–25. 10.1016/j.softx.2015.06.001.

69. Talbot, J., et al., From car parking to protein adsorption: an overview of sequential adsorption processes. Colloids and Surfaces A: Physicochemical and Engineering Aspects, 2000. 165(1-3): p. 287–324. 10.1016/s0927-7757(99)00409-4.

70. Schindelin, J., et al., Fiji: an open-source platform for biological-image analysis. Nat Methods, 2012. 9(7): p. 676–82. 10.1038/nmeth.2019.

71. Brinton, L.T., PHASTpep software suite, in GitHub*, available from* https://github.com/LindseyBrinton/PHASTpep/commit/86a59ee8887dae43b6a5b3d9b5a480e4be3f9e9d. 2016

