## Supplemental Figures and data for "A Novel Polyurethane Plastic Specific Anchor Peptide Developed through Phage Display and Optimized with Site Saturation Mutagenesis"

### Supplementary Information

#### Table of Contents



| | | |
|---|---|---|
| 1 | Phage display NGS data treatment | 1 |
| 1.1 | Amplification bias in the naïve library | 4 |
| 1.2 | Motif-repeats | 5 |
| 2 | EGFP constructs | 7 |
| 3 | PU film binding assay | 10 |
| 4 | MD simulations | 13 |
| 5 | Site saturation mutagenesis | 17 |
| 5.1 | SSM Metadata | 19 |
| 5.2 | Variant characterization | 21 |
| 5.3 | QCM-D | 26 |
| 6 | Pull-down assay | 28 |
| 7 | Supplementary references | 29 |



### 1 Phage display NGS data treatment

Phage libraries panned against PU 2 (Library 2, L2) and 3 times (Library 3, L3) were subjected to rf-DNA plasmid isolation and PCR of peptide-containing region as described in the method section. The amplicons are run on an agarose gel for inspection (**Fig. S1**). Both libraries have WT-sized (198 bp) contamination which becomes worse after the third amplification round. Amplicons without a peptide-insert are sorted out during NGS processing and are therefore tolerated. We also see the presence of a larger-than-anticipated band corresponding to the formation of heteroduplexes in the library (~250 bp vs 230 bp homoduplex). The ratio of heteroduplex to homoduplex is lowered from L2 to L3 in correspondence with the lower diversity visible in **Fig. 1b-c**. This phenomenon is described elsewhere (article in review).

NGS data workflow is shown in **Fig. S2** and metadata for the three libraries is shown in **Table S1**. WT-like reads in both libraries are discarded due to missing peptide gene insert during pretreatment with Switch’n’Merge, where the paired reads are quality controlled as described in the methods section and [1]. After that, most reads pass control in PHASTpep pt. 1 [2, 3], which checks for NNK-codons, translates and outputs counts per sequence. The fraction of the libraries that are TUPs are quantified by running the script RemoveTUPsFromCounts.m. Instead of using the libraries with removed TUPs, we normalized the full library with PHASTpep pt. 2 [2, 3] to the naïve library which was pruned to counts above 10.

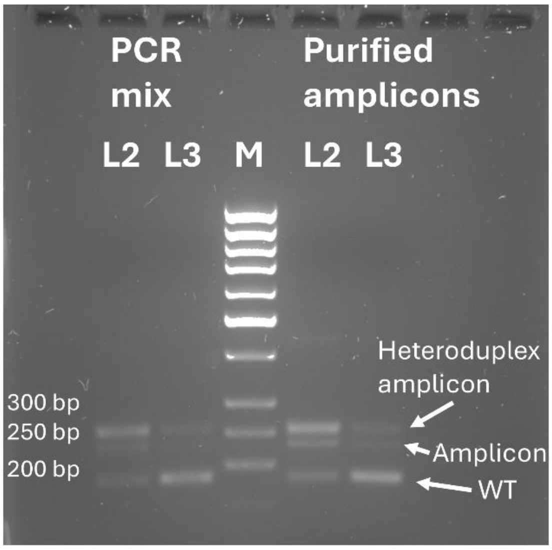



*Figure S1: Agarose gel of phage library amplicons prior to NGS sequencing, before (left) and after (right) PCR product purification.*

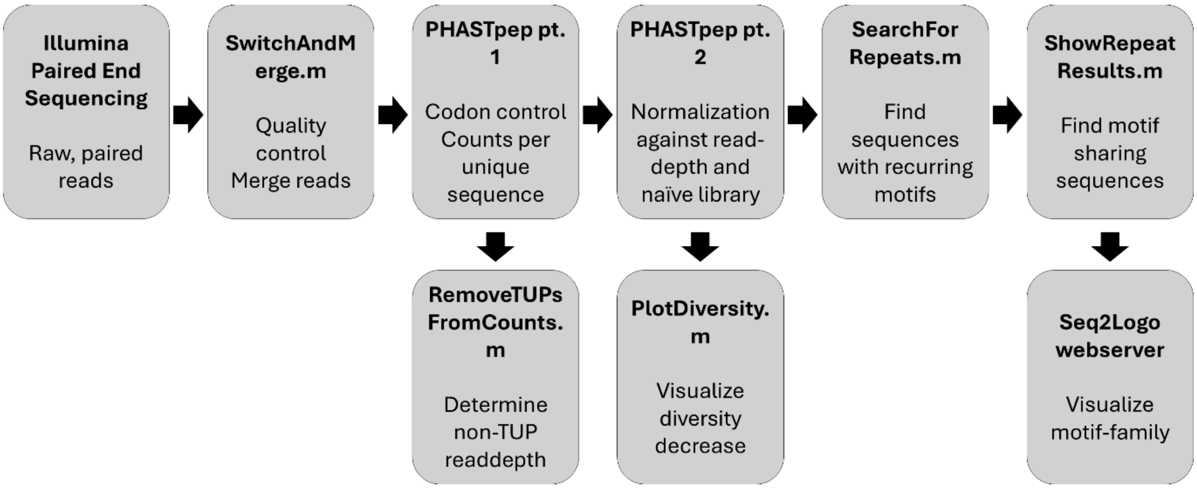



*Figure S2: Library NGS data workflow. Code (bold) and corresponding data treatment (plain) for each step.*

| **Workflow:** | **Library 2** | **Library 3** | **Naïve Library** |
|---|---|---|---|
| **Illumina sequencing** | 19,189,606 paired reads | 15,223,176 paired reads | 12,753,000 paired reads |
| **Switch'n' Merge:**<br># could not be aligned | 76 (0.000396048%) | 57 (0.000374429%) | 76 (0.00059594%) |
| # did not contain the endflank in the overlap alignment | 11,726,342 (61.1078%) | 14,199,470 (93.2753%) | 1,842,304 (14.4461%) |
| # did not the correct endflank placement | 71,816 (0.374244%) | 28,561 (0.187615%) | - |
| Of those, # had the endflank placed too late | 294 (0.00153208%) | 15 (9.8534e-05%) | - |
| # did not have space for the variable region in the overlap alignment | 1,780 (0.00927585%) | 332 (0.00218089%) | 12,487 (0.0979145%) |
| # had mismatch(es) in the variable region | 1,519,110 (7.91632%) | 187,417 (1.23113%) | 1,482,698 (11.6263%) |
| Output | 5,870,482 reads (30.592% of the initial amount) | 807,339 reads (5.30335% of the initial amount) | 9,415,471 (73.8297% of the initial amount) |
| **PHASTpep 1**<br>Valid reads: | 5,609,575<br>(95.5 %) | 784,381<br>(97.2 %) | 9,096,778<br>(96,6 %) |
| Unique reads: | 37,774 | 1,153 | 3,706,006 |
| **TUP-search** (against top 6 in naïve library) | 30.25% of the lib was known TUPs (mainly GRAMAISTIP and ALYLAASE-like) | 70.67% of the lib was known TUPs (mainly ALYLAASE-like) | See **Figure S3** |
| **Useful readdepth:** | 4,094,700 | 236,790 | 9,096,778 |

*Table S1: NGS data treatment workflow and metadata. The naïve library was merged with an earlier version of Switch’n’Merge that did not control for too long inserts. The “Useful Readdepth” is calculated as Initial Readdepth * MergedFraction * Non-TUP-fraction.*

#### 1.1 Amplification bias in the naïve library

To define amplification-related TUP sequences we look at overrepresentation in the naïve library. By running the SearchForRepeats.m script with different mismatch cutoffs on the hundred most occurring sequences in the library, we can tune out noise and couple the amount of mismatches with the count of the primary sequence (**Fig. S3**). This allows us to define the 6 most occurring sequences in the naïve library as amplification-related TUPs. These TUPs are ignored when looking for repeats in the panned libraries. Their 10 bp C-terminal sequences are highlighted in **Figure S3**.

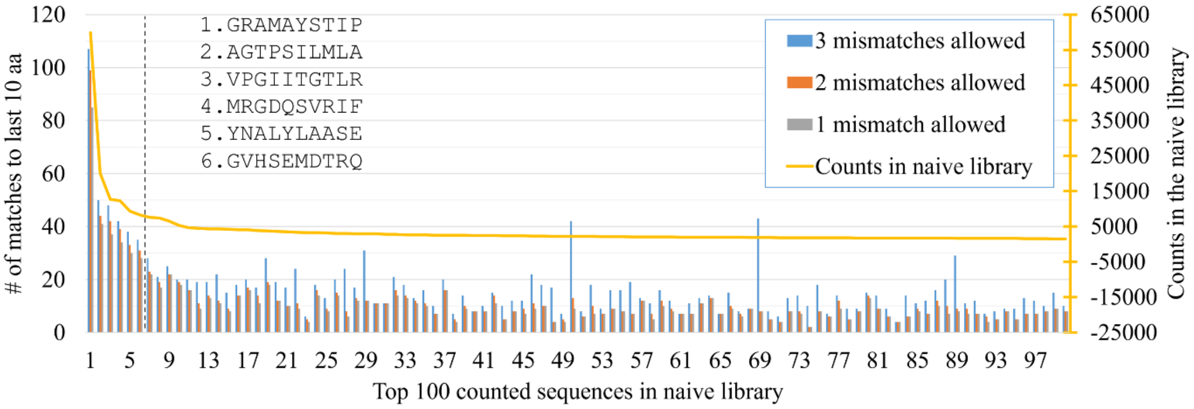


*Figure S3:Overrepresentation in the naïve library. By comparing counts (right axis, yellow line) and amount of recurring motifs (bars) at different mismatch-cutoffs, we can determine what sequences to define as having a problematic amplification bias.*

#### 1.2 Motif-repeats

After normalization, sequences which have recurring motifs in the libraries are found by first running the MATLAB script SearchForRepeats.m which will output an overview of the top 300 sequences and the amount of motif-matches found to the C-terminal 9 aa length sequence with up to 3 mismatches. The results are shown in **Table S2**. The decrease in motif-sharing peptides from Library 2 to Library 3 is likely due to the lower effective read depth of Library-3 compared to Library-2, resulting from the extra amplification round which exacerbates the effect of amp-TUPs. The sequence SVYNALYLAASE is recognized as an amplification-related TUP (See **Fig. S3** and the low percentage in normalized library) and is therefore ignored.

Using this overview to determine motifs of interest, we then run the MATLAB script ShowRepeatResults.m, searching for just the PUBP sequence-of-interest. This script performs a more in-depth search for the sequence(s)-of-interest, searching against both the N- and C-terminal regions, and outputs each match individually (**Table S3**). The 35 matches for PUBP found in this manner in Library-2 form the base for the sequence logo in **Fig. 1d**.

| Library | Full Sequence | Occurrences of motif | Percentage of full, normalized library |
| --- | --- | ---: | ---: |
| 2 | WVFNNNDAMRGR | 35 | 13.1 |
| | SVYNALYLAASE | 49 | 0.1 |
| 3 | WVFNNNDAMRGR | 13 | 92.9 |
| | SVYNALYLAASE | 33 | 0.9 |

*Table S2: Sequences that have recurring motifs in the rest of the libraries.*

| HitSequence | HitAbundance | Percentage |
| --- | --- | --- |
| **WVFNNNDAMRGR** | 8805.405753 | 13.10088597 |
| **WVFNNNDALRGR** | 3.302178507 | 0.004913057 |
| **WVFNNNDAMGGR** | 1.357562275 | 0.002019812 |
| **WVFNDNDAMRGR** | 0.843890063 | 0.001255559 |
| **WVFNNNDSMRGR** | 0.843890063 | 0.001255559 |
| **WMFNNNDAMRGR** | 0.770508318 | 0.00114638 |
| **WVFNNNDAMRER** | 0.770508318 | 0.00114638 |
| **WVFNNNDAMRGH** | 0.733817446 | 0.001091791 |
| **WVFNNNDAVRGR** | 0.733817446 | 0.001091791 |
| **RVFNNNDAMRGR** | 0.697126574 | 0.001037201 |
| **WAFNNNDAMRGR** | 0.697126574 | 0.001037201 |
| **WVFNNNDAMMGR** | 0.697126574 | 0.001037201 |
| **WVFNNDDAMRGR** | 0.660435701 | 0.000982611 |
| **WVFDNNDAMRGR** | 0.623744829 | 0.000928022 |
| **WVFNNNDAMRGC** | 0.623744829 | 0.000928022 |
| **WVFNNNDTMRGR** | 0.623744829 | 0.000928022 |
| **WVFNNNDVMRGR** | 0.623744829 | 0.000928022 |
| **WVFNNNDAMRRR** | 0.587053957 | 0.000873432 |
| **CVFNNNDAMRGR** | 0.550363085 | 0.000818843 |
| **QVFNNNDAMRGR** | 0.550363085 | 0.000818843 |
| **WVFNNNDAMRGS** | 0.550363085 | 0.000818843 |
| **WVFNNNDAIRGR** | 0.513672212 | 0.000764253 |
| **WVFNNNDAMKGR** | 0.513672212 | 0.000764253 |
| **WVFNNNDAMRWR** | 0.513672212 | 0.000764253 |
| **WVFSNNDAMRGR** | 0.513672212 | 0.000764253 |
| **WVSNNNDAMRGR** | 0.513672212 | 0.000764253 |
| **LVFNNNDAMRGR** | 0.47698134 | 0.000709664 |
| **WVFNNNDATRGR** | 0.47698134 | 0.000709664 |
| **WVFNNSDAMRGR** | 0.47698134 | 0.000709664 |
| **WVFYNNDAMRGR** | 0.47698134 | 0.000709664 |
| **WVFNSNDAMRGR** | 0.440290468 | 0.000655074 |
| **GVFNNNDAMRGR** | 0.403599595 | 0.000600485 |
| **WVFNNNDAMRGL** | 0.403599595 | 0.000600485 |
| **WVFNNNNAMRGR** | 0.403599595 | 0.000600485 |
| **WVLNNNDAMRGR** | 0.403599595 | 0.000600485 |

*Table S3: Sequence family for PUBP in Library 2. HitAbundance shows the normalized abundance in the library of each sequence while Percentage shows how large a part of the library is described by that sequence.*

### 2 EGFP constructs

**Design and purification of the constructs:** Several different constructs for PUBP fusion with EGFP were designed, comparing fusion at N- versus C-terminus, a flexible linker versus the stiff linker and 1 versus 3 PUBP repeats in series (**Table S4**). Full gene sequences of the construct design parts are shown in **Table S5**. During expression, all PUBP-constructs were cleaved at the linker region to varying extent (**Fig. S4a**). This issue was also encountered by Rednadhas *et al.* [4] and meant that after purification only PUBP-EGFP consisted of 100 % protein-of-interest (POI). The ratio of POI to total protein (POI+free EGFP) was determined for each construct by quantifying band intensities with FIJI [5] after background subtraction using a 50-pixel rolling ball algorithm: 0.6 for EGFP-PUBP, 0.4 for EGFP-PUBP-flex, 1.0 for PUBP-EGFP, 0.5 for EGFP-3PUBP (**Fig. S4b**). To mimic the presentation on the phage with a flexible N-terminus, the PUBP-EGFP construct was subjected to cleavage by TEV protease (**Fig. S4c**).

**Initial binding assay of various protein constructs:** Desmopan® 9370A pellets were washed in 2x EtOH, 2x MilliQ water, 2x TBS, before being incubated 1 h at 37 °C with 1 μM full-length protein-construct including the free EGFP also present in the samples. Free EGFP controls were included at both 1 μM and 2.5 μM to account for the varying concentration of free EGFP in samples. After incubation, the pellets were washed three times in TBS, and the remaining fluorescence on the pellets were imaged (Amersham Typhoon Biomolecular Imager, Cytiva. Blue laser, green filter, 250 PMT). Results are shown in **Fig. S5**. The binding assay showed that PUBP-EGFP bound better than the other constructs, even when the concentration was adjusted for POI-ratio and bound better before TEV-treatment than after. The rest of the binding studies were therefore performed with the full-length PUBP-EGFP.

**MD insight into the observed differences in binding of the different constructs:** Construct selection was based on the initial binding assay and ease of purification of PUBP-EGFP. However, AlphaFold predictions and MD simulations were subsequently performed to provide insight into the observed differences of binding fluorescence in **Fig. S5**: The flexible linker of EGFP-PUBP-flex construct allows the C-terminally presented PUBP to fold back towards the EGFP domain and therefore become less accessible for binding (**Fig. S10** and **S11**). A loss of binding fluorescence observed upon TEV cleavage of PUBP-EGFP can be explained by the number of contacts and hydrogen bonding interactions that the TEV-PUBP provide to the complex (**Fig. 3** and **S17**). This segment also contributes H-bonds to the PU hard segment and therefore stabilizes the bound state in addition to the PUBP-interactions. It is also evident from the structural analysis in **Fig. S13-S14** that the N-terminal segment and PUBP together forms a β-sheet structure that may keep PUBP in a more favorable orientation for binding.

| Name | Construct design | Size [kDa] |
| --- | --- | --- |
| PUBP-EGFP | His-Thrombin-TEV-**PUBP**-Linker-EGFP* | 31.0 |
| EGFP | His-Thrombin-TEV------Linker-EGFP* | 30.7 |
| EGFP* | His-Thrombin-----------------EGFP-Linker-TEV* | 29.3 |
| EGFP-PUBP | His-Thrombin-----------------EGFP-Linker-TEV-**PUBP*** | 31.0 |
| EGFP-PUBP-flex | His-Thrombin-----------------EGFP-FlexLinker-TEV-**PUBP*** | 30.4 |
| EGFP-3PUBP | His-Thrombin-----------------EGFP-Linker-TEV-**PUBP**-GSG-**PUBP**-GSG-**PUBP*** | 34.3 |

*Table S4: Construct design overview, for the EGFP fusions with PUBP used in this study.*

| Part | AA-sequence | NT-Sequence |
| --- | --- | --- |
| His- | MGSSHHHHHHSSG | ATGGGCAGCAGCCATCATCATCATCATCACAGCAGCGGC |
| Thrombin- | LVPRGSH | CTGGTGCCGCGCGGCAGCCAT |
| TEV- | MENLYFQGSG | ATGGAAAATCTATATTTTCAAGGGTCAGGA |
| PUBP- | WVFNNNDAMRGR | TGGGTTTTTAATAACAACGACGCAATGCGTGGTCGC |
| Linker- | AEAAAKEAAAKEAAAKA | GCGGAAGCTGCGGCGAAGGAGGCCGCGGCGAAGGAGGCTGCG<br>GCAAAAGCT |
| EGFP | VSKGEELFTGVVPILVELDGDVN<br>GHKFSVSGEGEGDATYGKLTLKF<br>ICTTGKLPVPWPTLVTTLTYGVQ<br>CFSRYPDHMKQHDFFKSAMPEGY<br>VQERTIFFKDDGNYKTRAEVKFE<br>GDTLVNRIELKGIDFKEDGNILG<br>HKLEYNYNSHNVYIMADKQKNGI<br>KVNFKIRHNIEDGSVQLADHYQQ<br>NTPIGDGPVLLPDNHYLSTQSAL<br>SKDPNEKRDHMVLLEFVTAAGIT<br>LGMDELYK(*) | GTGTCGAAGGGCGAAGAGTTATTTACCGGCGTCGTGCCGATC<br>TTGGTAGAACTGGATGGCGATGTTAACGGTCACAAGTTCTCC<br>GTGTCTGGTGAGGGCGAGGGCGACGCGACTTACGGCAAGCTG<br>ACGCTTAAGTTCATCTGCACCACCGGTAAGCTGCCAGTGCCT<br>TGGCCGACCCTGGTCACCACGCTGACGTACGGTGTGCAATGT<br>TTTAGCCGTTATCCGGATCACATGAAACAACATGACTTCTTC<br>AAGTCTGCCATGCCGGAGGGCTATGTTCAAGAACGTACCATT<br>TTTTTCAAGGACGACGGCAACTACAAAACGCGTGCGGAAGTG<br>AAATTCGAGGGTGACACCTTGGTCAACCGTATTGAGTTGAAG<br>GGCATCGATTTCAAAGAGGACGGTAATATTCTGGGTCACAAA<br>CTCGAATATAACTACAACAGCCATAATGTTTATATCATGGCA<br>GATAAACAGAAAAACGGTATTAAAGTGAACTTTAAGATCCGC<br>CATAACATCGAGGACGGAAGCGTTCAGCTGGCAGACCACTAC<br>CAGCAGAATACCCCGATTGGTGACGGTCCGGTTCTGCTGCCG<br>GATAATCATTACTTGAGCACCCAGAGCGCGCTGTCCAAAGAT<br>CCGAATGAAAAGCGCGATCACATGGTTCTGTTAGAATTTGTT<br>ACTGCCGCGGGTATCACCTTGGGCATGGATGAACTGTATAAA<br>(TAA) |
| FlexLinker | GGGSGGGGSGGGGSG | GGCGGCGGCAGCGGCGGTGGTGGGTCGGGCGGAGGC<br>GGTTCAGGT |

*Table S5: Protein and gene sequences for each of the construct design parts used in this study.*

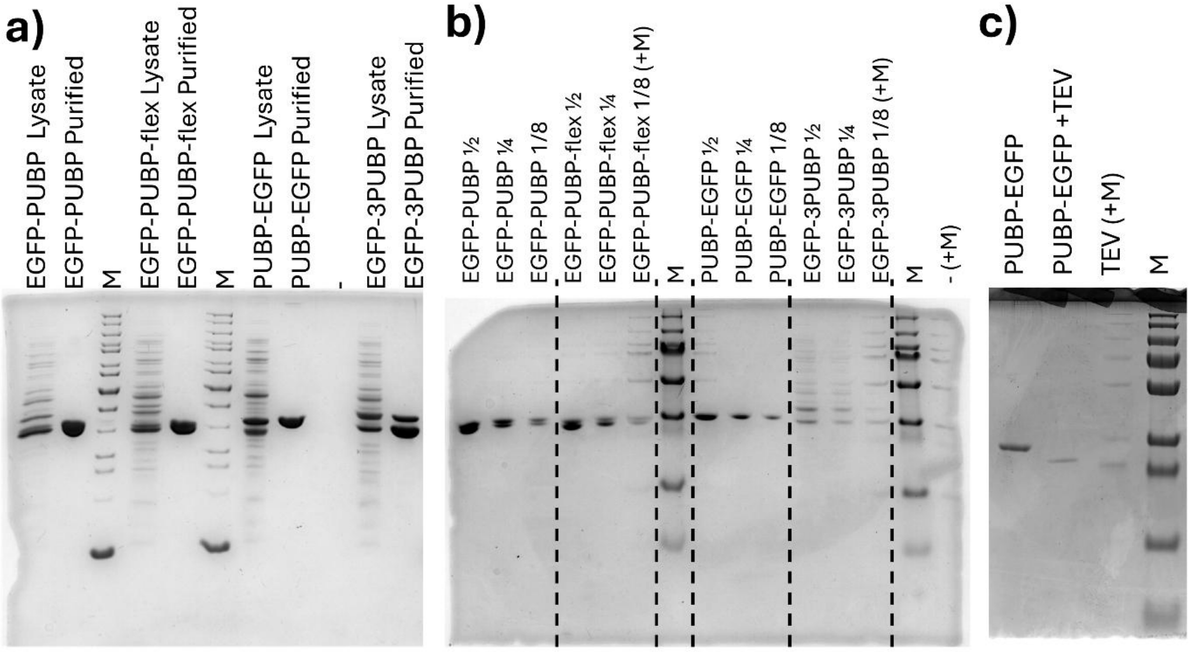


*Figure S4: Construct expression and purification. a) SDS-PAGE comparison of lysate and purified protein for the 4 PUBP-constructs. All constructs are subject to cleavage of PUBP, but for PUBP-EGFP, only POI is purified. b) SDS-PAGE of diluted protein constructs to determine the ratio of POI:free EGFP. Dotted lines separate dilution series of each construct. c) SDS-PAGE showing successful TEV-cleavage of PUBP-EGFP. All M refer to PageRuler Unstained Protein Ladder, +M refer to Protein Ladder overflow to adjacent well.*

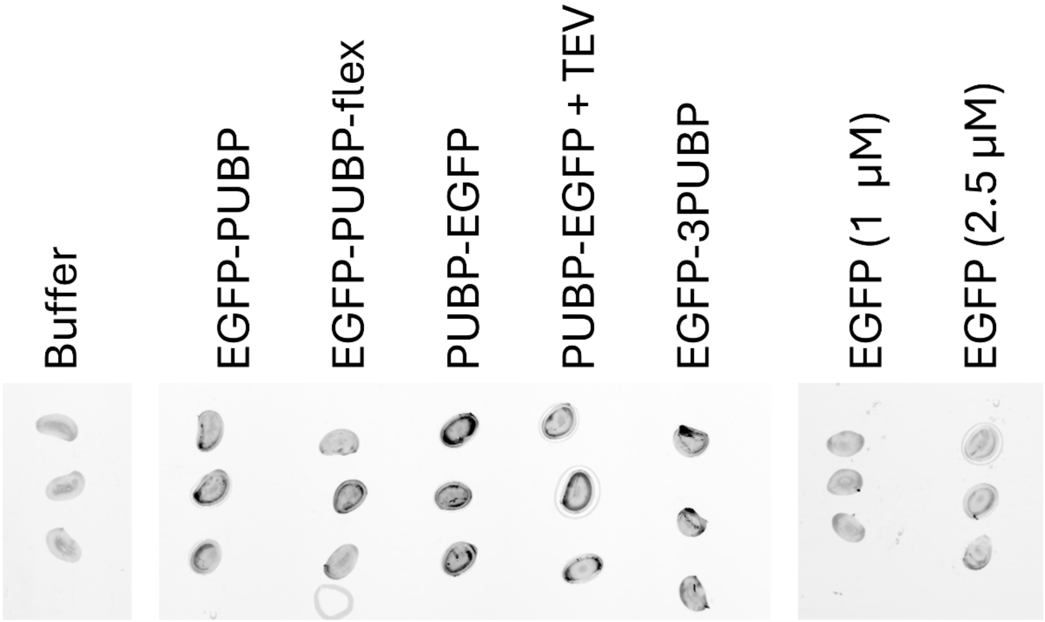


*Figure S5: Fluorescence of PU pellets incubated with 1 µM POI and EGFP controls at both 1 µM and 2.5 µM. The image has been cropped for better visualization, but all photos were imaged together and subjected to the same contrast and brightness processing.*

### 3 PU film binding assay

We wanted to develop a PU-binding assay that would be compatible with high-throughput screening. Plates of PS and PP are readily available in 96-well multititerplates (MTP), so by developing a coating that worked in the same format, the results could be compared across the 3 materials. Impranil DAH ® is a suspension of anionic, ether-based PU-nanoparticles (PU-NPs). By drying out a suspension of the particles we create a PU-film that coats the wells. Using 96% EtOH to dilute the Impranil stock instead of MQ water achieves a smoother film (**Fig. S6**), that does not swell during washing like the MQ deposited film (data not shown). The binding signal of PUBP-EGFP on the film is relatively stable over several washes, indicating that the film itself is stable (**Fig. S7**).

To coat the sides of the well, we use 300 μl PU-solution. The PU film has a relatively large autofluorescence which varies across rows and columns of the multititer plate causing a large variation. However, since the autofluorescence is relatively constant over time and upon repeated measurements we can decrease the standard deviation of the assay by subtracting the autofluorescence for each individual well (**Fig. S8** and **Table S6**).

The black PP and PS plates have much lower background than the PU film. To test whether this could influence the sigmoidal-like vs hyperbolic binding patterns we measured both in low-background, black PS plates and high-background transparent-bottom PS plates but saw no difference in the binding curve shapes. Data on both black PS and transparent-bottom PS plates are included in **Fig. 2** of the article.

Initial fluorescence measurements (**Fig. S9**) show how fluorescence is attenuated at low concentrations in PS and PP, but not in PU, and that the effect is reversed upon blocking.

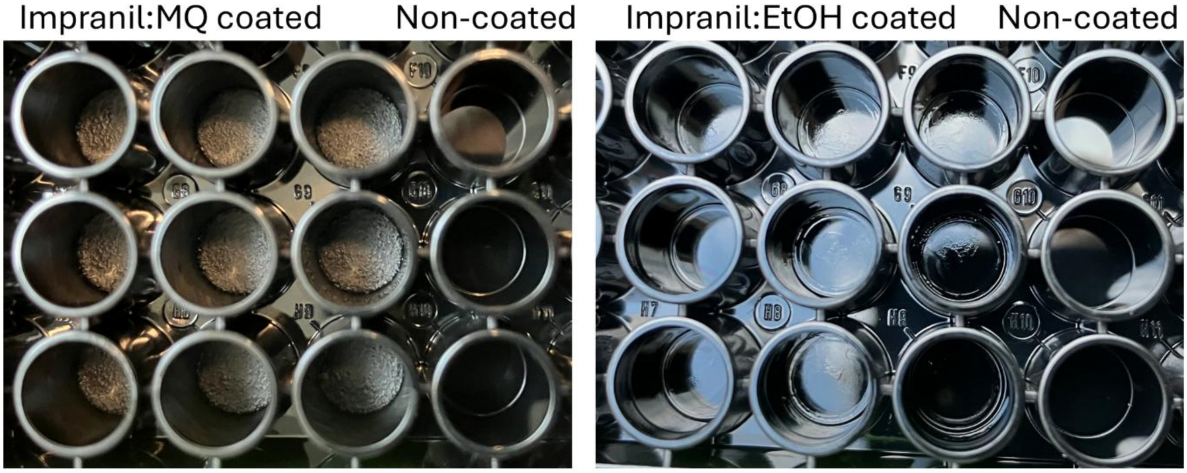


*Figure S6: Comparison of PU films by drying equal amounts of Impranil diluted in MQ water (left) and 96 % EtOH (right). EtOH-deposition gives a smoother surface.*

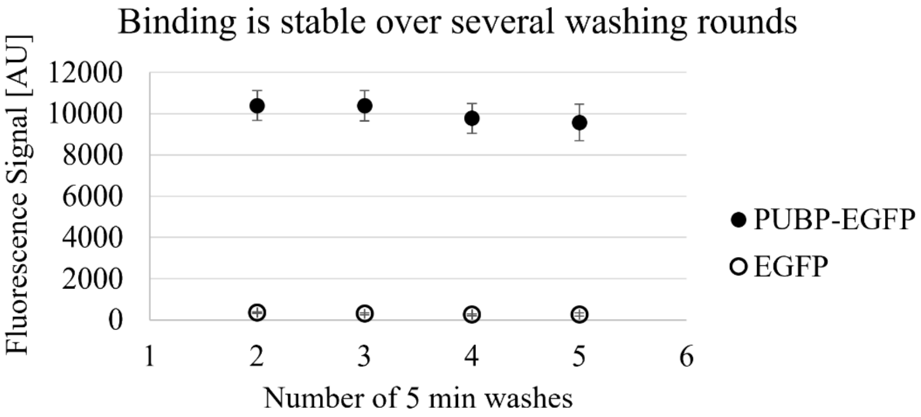


*Figure S7:: Increasing the number of washing rounds does not greatly alter the binding signal, indicating that the PU film is stable. N = 12.*

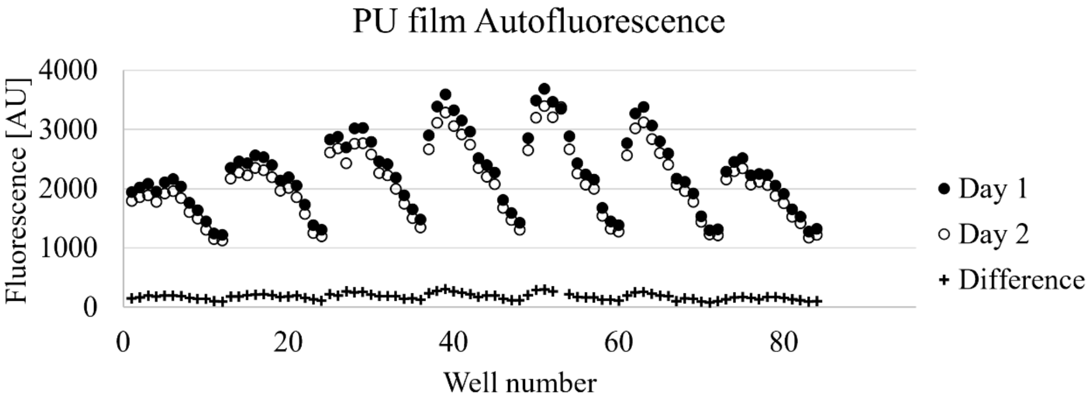


*Figure S8: Autofluorescence of the PU film measured on day 1 (black) and day 2 (red), and the difference between the two (gray).*

| | Day 1 | Day 2 | Difference |
| --- | --- | --- | --- |
| Average | 2272.895 | 2097.593 | 175.302381 |
| St Dev | 646.9666 | 604.5647 | 57.4710026 |

*Table S6: Average and standard deviation of PU film autofluorescence at two different timepoints and their difference, demonstrating that individual well background subtraction improves the standard deviation of the binding assay.*

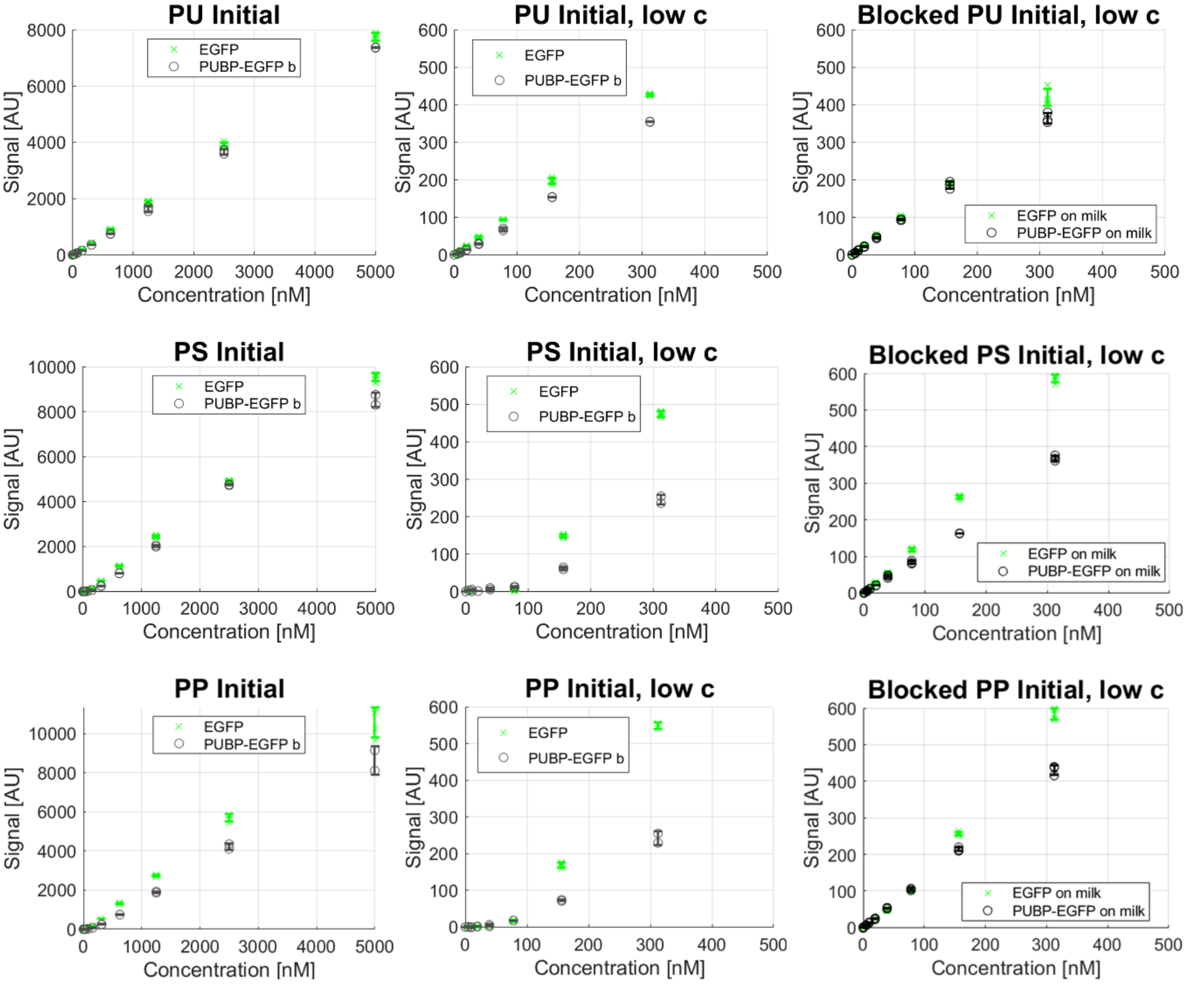


*Figure S9: Initial fluorescence of the binding assays on PS and PP have a sigmoidal shape at low intensity, which is alleviated when performed on blocked and washed plastic, indicating that the loss of signal is due to interaction with the hydrophobic plastic surfaces. A similar effect is reported in [4]. No such effect is seen on PU.*

### 4 MD simulations

**Fig. S10-S11** compare all the 4 protein constructs described in **SI Section 2**, while **Fig. S12-S14** examines the structure of PUBP-EGFP in aqueous solution more closely. The contacts of PUBP-EGFP with the PU surface are explored in **Fig. S15-S17**.

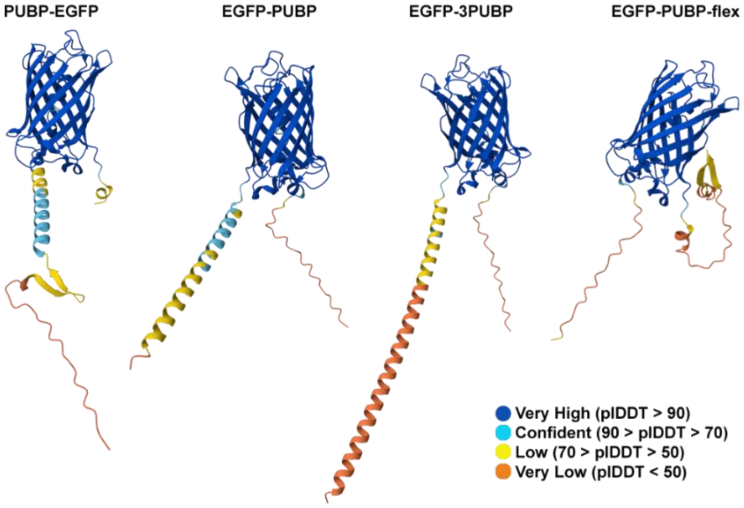


*Figure S10: Cartoon representation of the models created with AlphaFold colored with the respective plDDT values.*

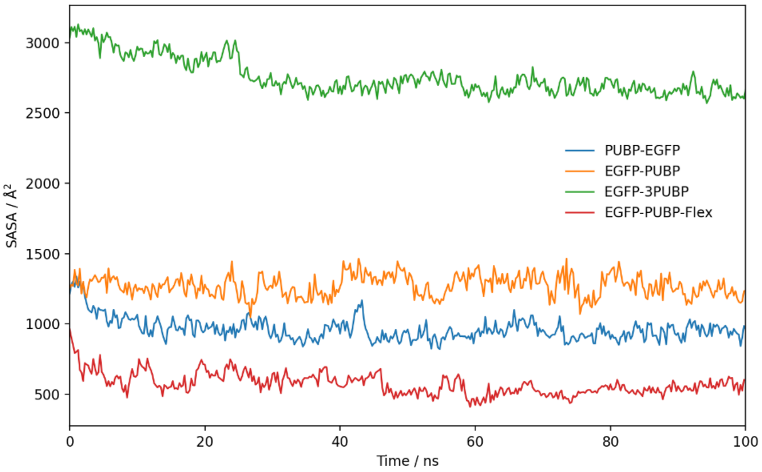


*Figure S11: Solvent-accessible surface areas (SASA) calculated from MD simulations of the isolated constructs in aqueous solution (note: for EGFP-3PUBP, values are provided as the average per PUBP segment).*

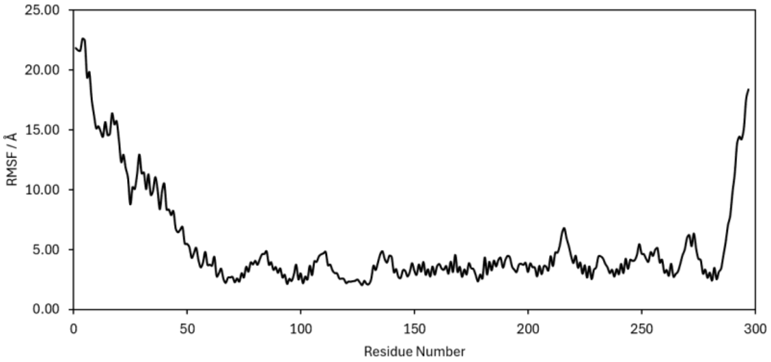


*Figure S12: Root Mean Square Fluctuation (RMSF) calculated with the MD simulations of the isolated PUBP-EGFP construct in aqueous solution.*

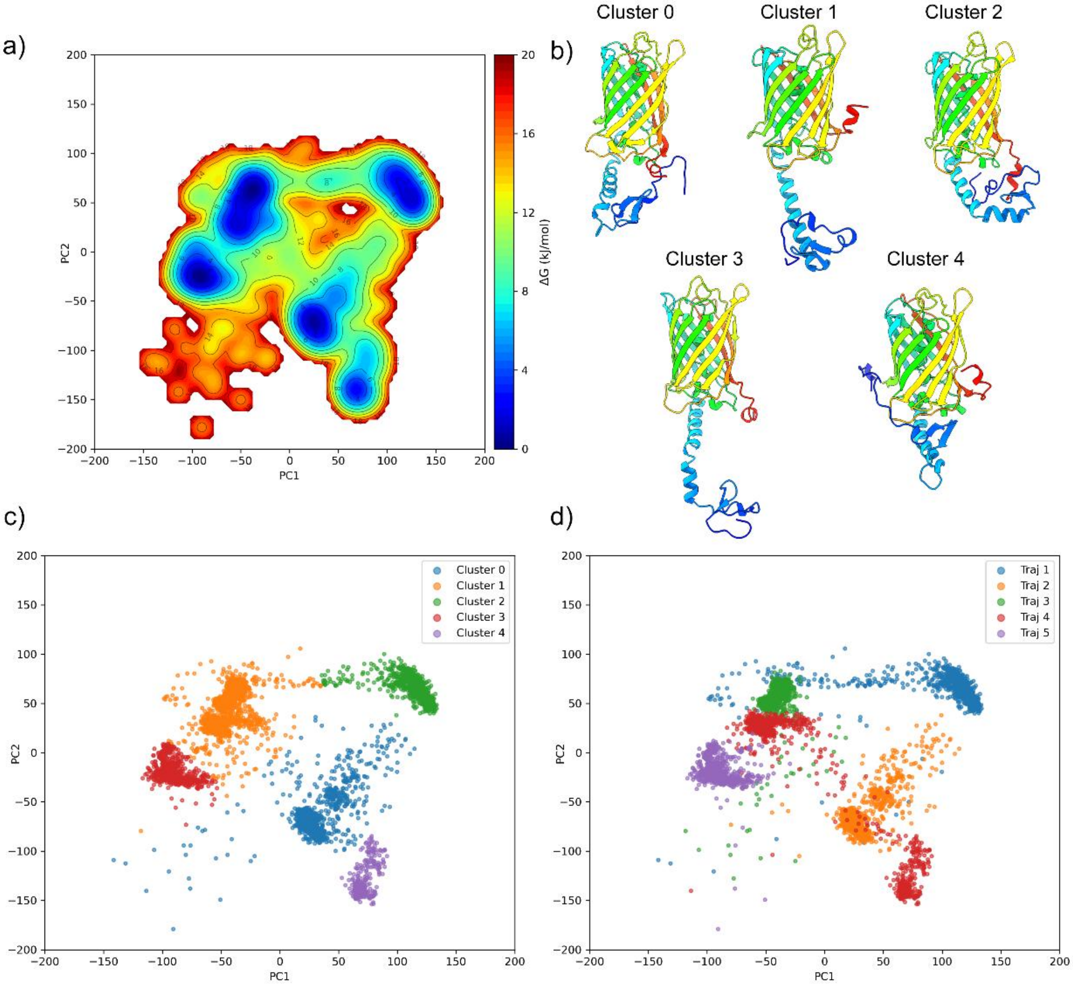


*Figure S13: Conformational heterogeneity of the isolated PUBP-EGFP construct in aqueous solution analyzed by principal component analysis (PCA) and Gaussian mixture modeling (GMM) clustering. a) Free energy surface calculated as a function of the PC1 and PC2 vectors. b) Cartoon representation of the centroid structures extracted from the clusters. c) PC1 and PC2 vector data colored by cluster. d) PC1 and PC2 vectors colored by trajectory.*

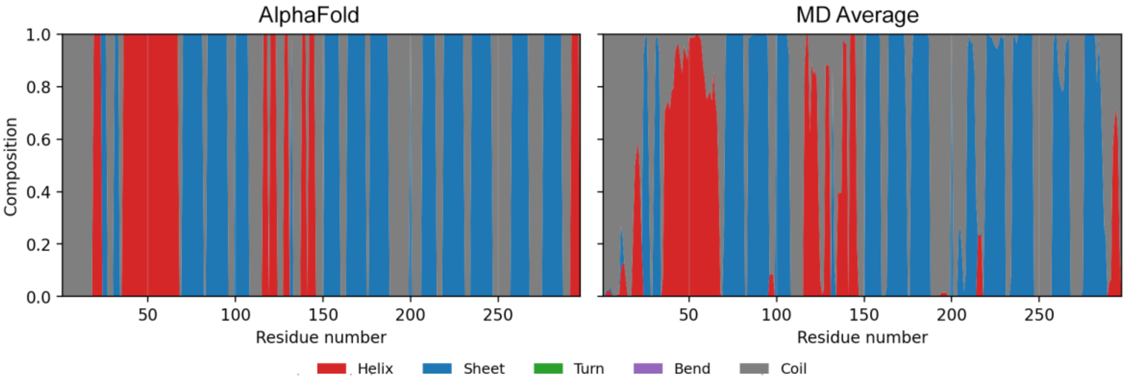


*Figure S14: DSSP secondary structure assignment for the AlphaFold generated models and for the MD simulations of the isolated PUBP-EGFP construct in aqueous solution.*

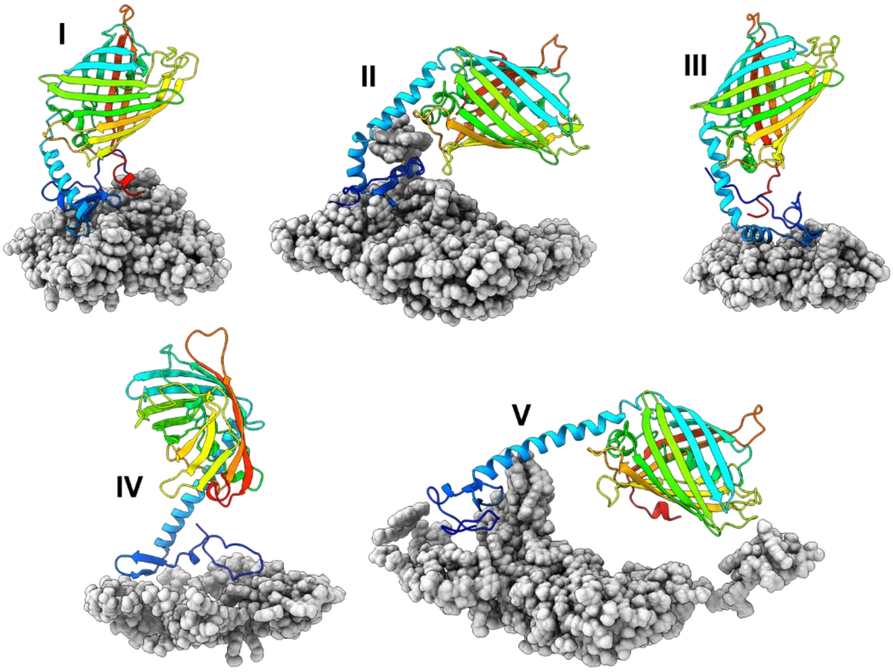


*Figure S15: Cartoon representation of the binding poses obtained in the adsorption simulations of the PUPB-EGFP construct to the PU material model for the five probed initial conformations (I-V).*

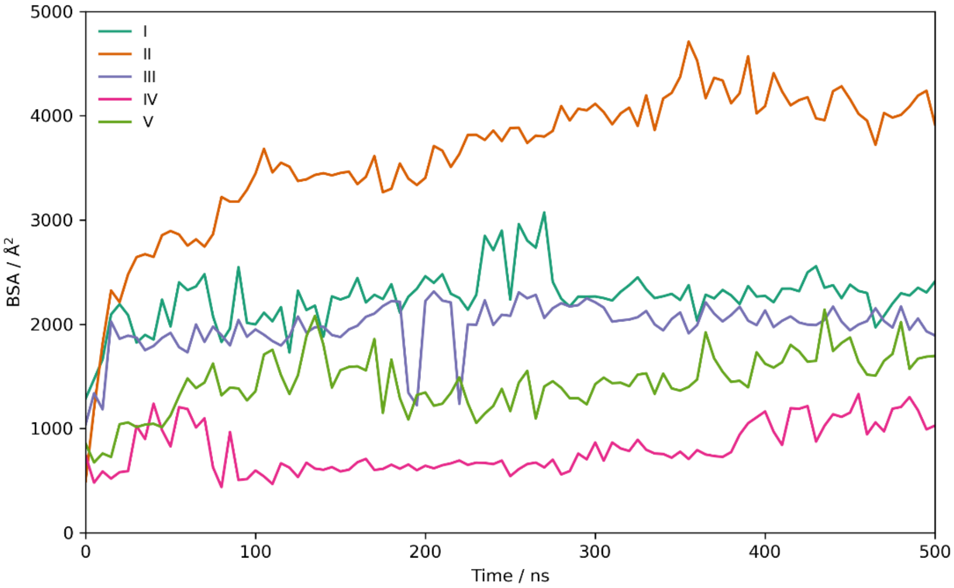


*Figure S16: Buried surface areas (BSA) calculated between PUPB-EGFP and the PU material model in the adsorption simulations for the five probed initial conformations (I-V).*

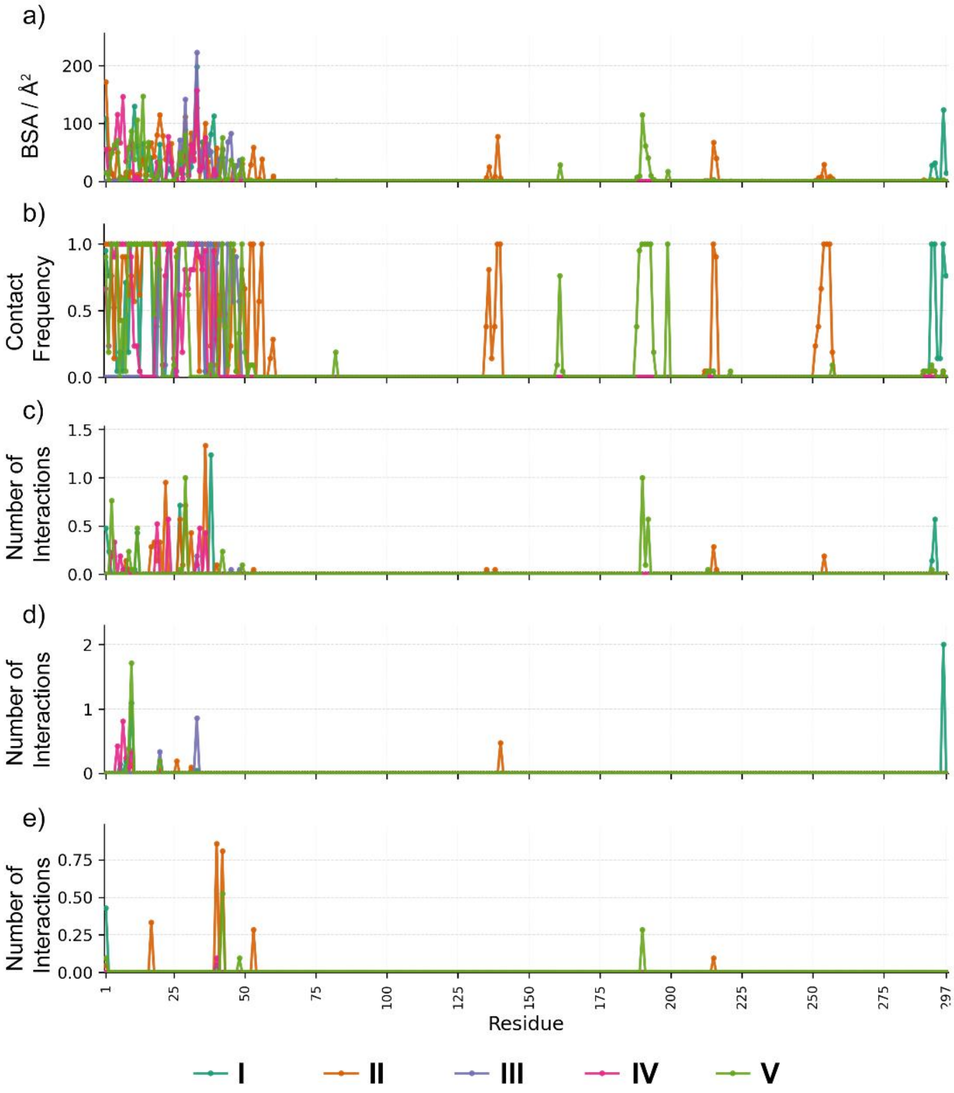


*Figure S17: Per-residue binding descriptors from adsorption simulations across the five probed initial conformations (I-V), shown as line plots: (a) buried surface area; (b) contact frequency; (c) average number of hydrogen bonds; (d) average number of $\pi$-$\pi$ interactions; (e) average number of cation-$\pi$ interactions.*

### 5 Site saturation mutagenesis

Primers used to create the SSM libraries for each position in PUBP are shown in **Table S7**. **Fig. S18** demonstrates both the optimal lysate concentration to avoid lysate inhibition of binding signal and the necessity of including protease inhibitors when performing binding assay in lysate. **Fig. S19** shows the variability of the lysate binding assay measured by testing a WT plate.

| Name | Sequence | Tm (°C) | T-Anneal (°C) |
| --- | --- | --- | --- |
| P01-Fwd | TCAGGANNKGTTTTTAATAACAACGACGC | 59.9 | 58.5 |
| P01-Rev | TTAAAAACMNNTCCTGACCCTTGAAAATATAGATT | 58.5 | - |
| P02-Fwd | GGATGGNNKTTTAATAACAACGACGCAATG | 59.6 | 57.5 |
| P02-Rev | TTATTAAAMNNCCATCCTGACCCTTGAAAATATAG | 57.5 | - |
| P03-Fwd | TGGGTTNNKAATAACAACGACGCAATGCGT | 62.1 | 57.7 |
| P03-Rev | GTTATTMNNAACCCATCCTGACCCTTGAAAATATA | 57.7 | - |
| P04-Fwd | GTTTTTNNKAACAACGACGCAATGCGTGGT | 61.3 | 59.4 |
| P04-Rev | GTTGTTMNNAAAAACCCATCCTGACCCTTGAA | 59.4 | - |
| P05-Fwd | TTTAATNNKAACGACGCAATGCGTGGTCGC | 64.1 | 62.1 |
| P05-Rev | GTCGTTMNNATTAAAAACCCATCCTGACCCTTGA | 62.1 | - |
| P06-Fwd | TAATAACNNKGACGCAATGCGTGGTCGC | 64 | 63.2 |
| P06-Rev | GCGTCMNNGTTATTAAAAACCCATCCTGACCC | 63.2 | - |
| P07-Fwd | AACAACNNKGCAATGCGTGGTCGC | 65.2 | 63.3 |
| P07-Rev | CATTGCMNNGTTGTTATTAAAAACCCATCCTGACC | 63.3 | - |
| P08-Fwd | AACGACNNKATGCGTGGTCGCGC | 67.5 | 64.7 |
| P08-Rev | ACGCATMNNGTCGTTGTTATTAAAAACCCATCCTG | 64.7 | - |
| P09-Fwd | GACGCANNKCGTGGTCGCGCGGAA | 68.7 | 64.7 |
| P09-Rev | ACCACGMNNTGCGTCGTTGTTATTAAAAACCCATCCT | 64.8 | - |
| P10-Fwd | GCAATGNNKGGTCGCGCGGAAGC | 68.0 | 65.8 |
| P10-Rev | GCGACCMNNCATTGCGTCGTTGTTATTAAAAACC | 65.8 | - |
| P11-Fwd | ATGCGTNNKCGCGCGGAAGCTGCGG | 71.7 | 70.0 |
| P11-Rev | CGCGCGMNNACGCATTGCGTCGTTGTT | 70 | - |
| P12-Fwd | CGTGGTNNKGCGGAAGCTGCGGCG | 72.6 | 70.0 |
| P12-Rev | TTCCGCMNNACCACGCATTGCGTCGTTGTT | 71.4 | - |

*Table S7: List of primers used for the site saturation mutagenesis library generation. The overlap region of the primer-pairs is highlighted in yellow, the degenerate codon in red. Tm: Calculated melting temperature for the primer. T-Anneal: Annealing temperature used for the Fwd-Rev primer pair in PCR.*

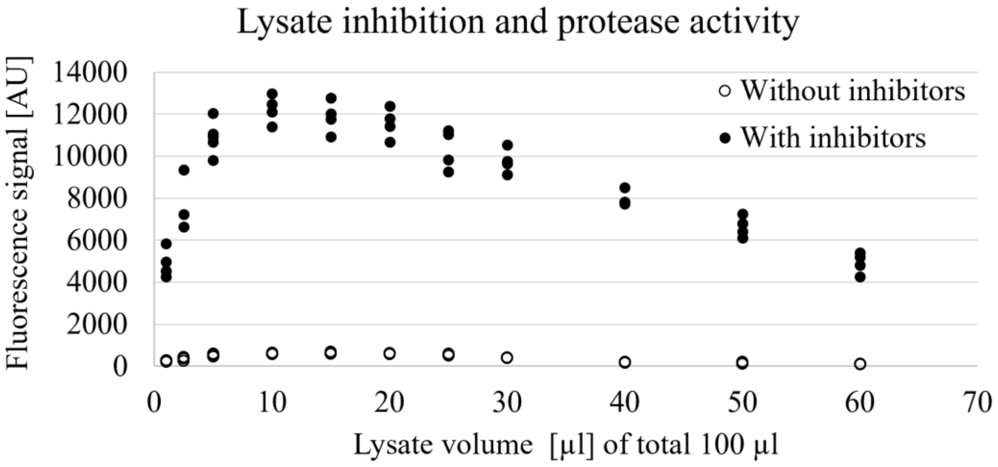


*Figure S18: Binding signal difference with (black) or without (red) protease inhibitor cocktail in the lysis buffer. At lysate volumes higher than 10 µl, the binding is inhibited. n=3 for both series.*

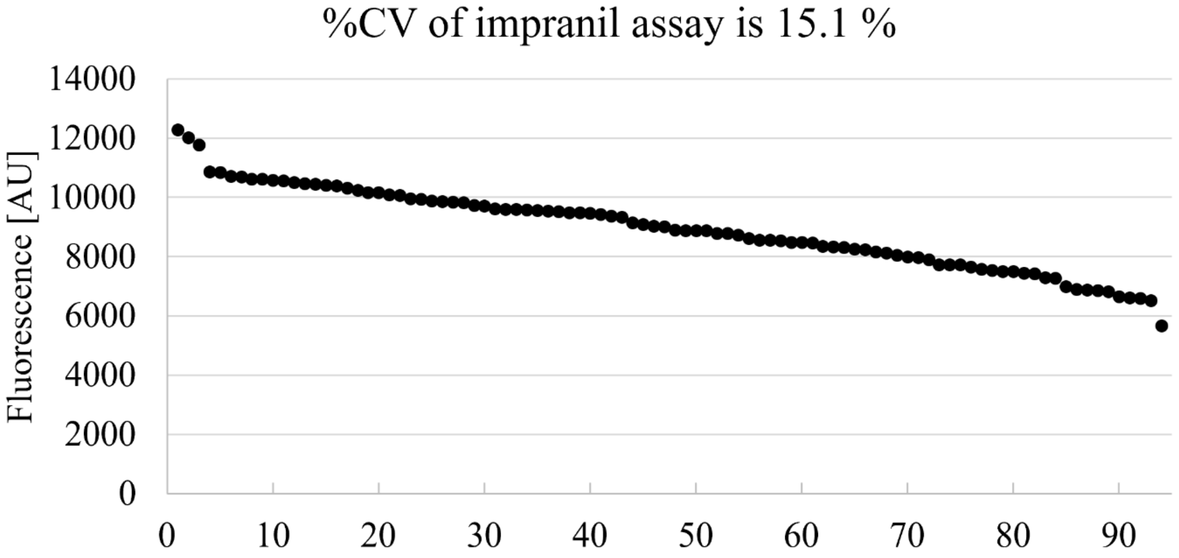


*Figure S19: Coefficient of variation for the binding assay with lysate. The binding assay was performed in an all-WT plate and the %CV was calculated as st.dev / mean signal. N=95.*

#### 5.1 SSM Metadata

Metadata from the SSM screen should be interpreted with caution, as any deviation from perfect randomness in the SSM library will skew the results. With this in mind, we can still perform an exploratory analysis of the SSM data: By looking at the effect on initial fluorescence (**Fig. S20**) and binding signal (**Fig. S21**) distribution when mutating each position, we can see that exchanging W1 will generally cause improved expression (or solubility) but decrease binding. Similarly, we see that R10 and R12 are highly important for successful binding, as mutating them tends to decrease binding overall. D7 seemed to be highly of interest, but we attribute the high binding results to poorly binding WT (**Fig. S22**), since repeated measurements of the best variants of D7 did not give the same results. **Fig. S22** shows an overview of the control samples (WT and unanchored EGFP) fluorescence signals before and after washing, for each library plate in the SSM study.

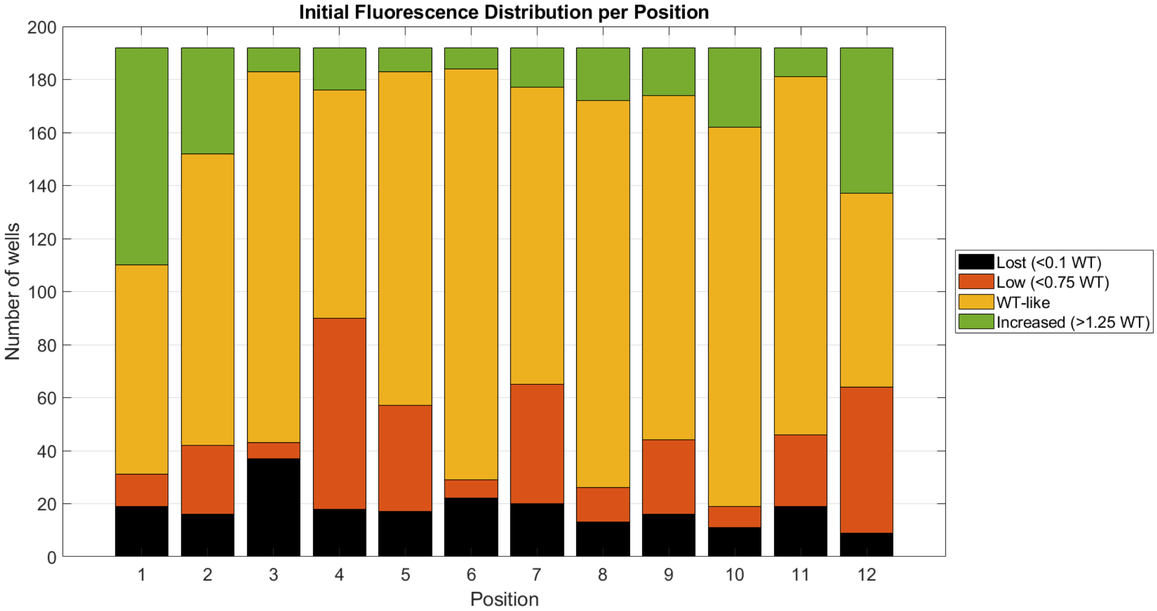


*Figure S20: Distribution of initial fluorescence for all variants in the SSM screen according to the position being varied.*

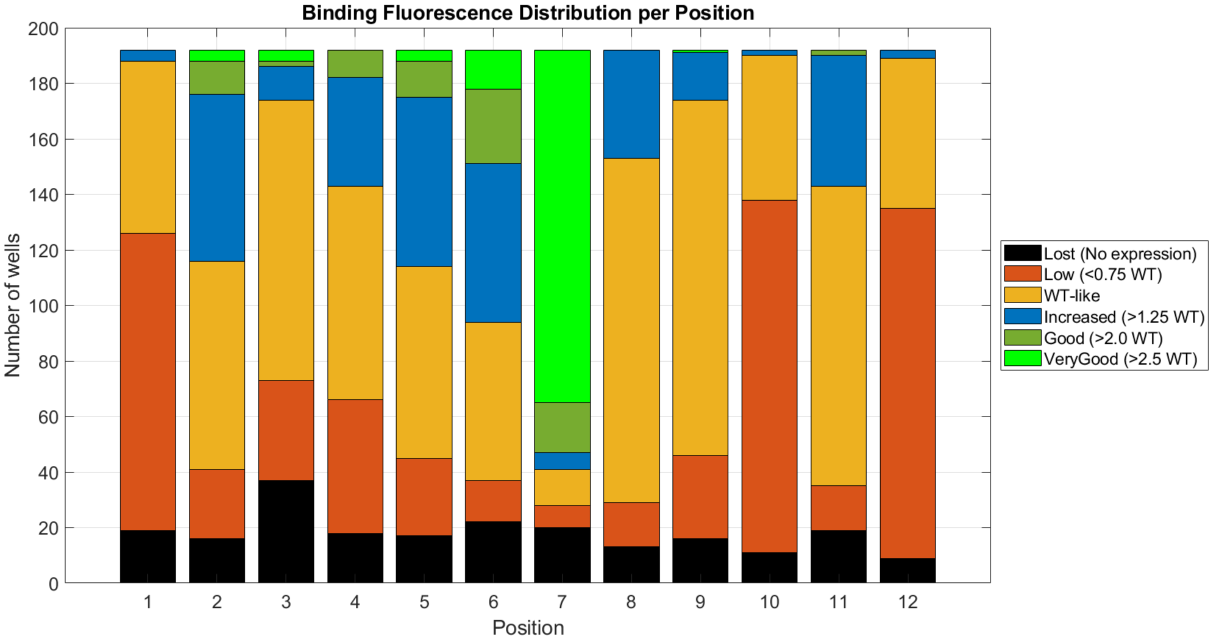


*Figure S21: Distribution of binding signal for all variants in the SSM screen according to the position being varied.*

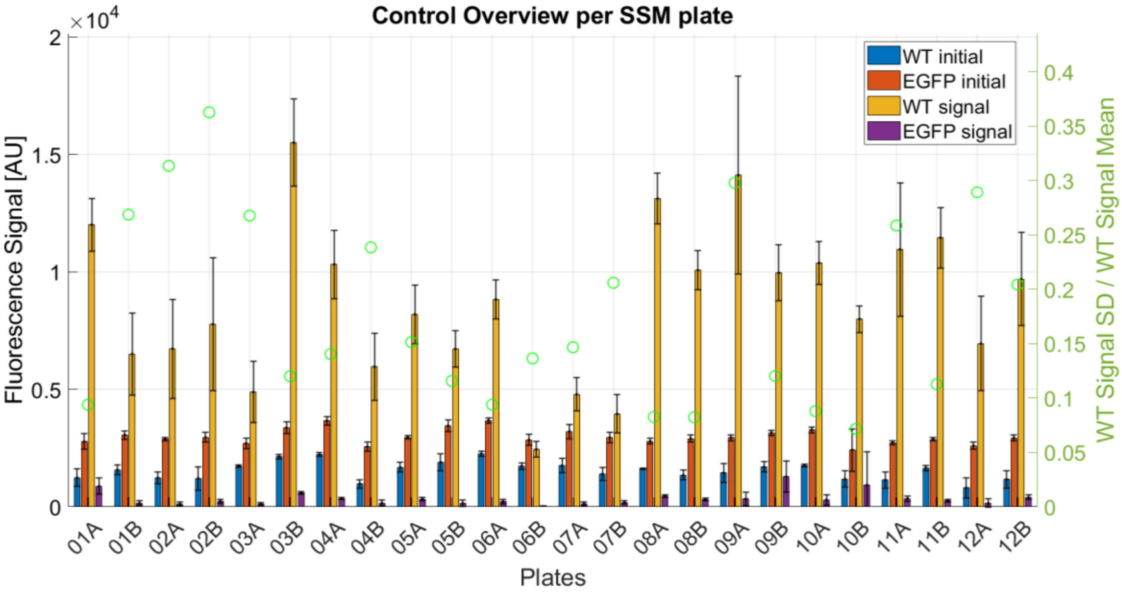


*Figure S22: Expression and binding data for WT PUBP-EGFP (Expression:blue, binding:yellow) and EGFP* negative control (Expression:red, binding:purple), on left axis. The WT signal deviation relative to the mean signal is shown with green circles on right axis. The controls show that free EGFP is expressed more than WT but does not bind. It is also evident that expression levels, and thus binding, varies from plate to plate and normalization to WT for each plate is therefore necessary.*

#### 5.2 Variant characterization

Variants of interest (PU binding in lysate higher than 2.5x WT) were expressed and purified (**Fig. S23**) and subjected to binding analysis on all three plastics (**Fig. S24** and low concentration range at **Fig. S25**). D7R showed much higher $F_{max}$ than WT, despite having similar initial fluorescence (**Fig. S26**).

Characterization in lysate show signs of blocking of nonspecific interactions (**Fig. S27**), which is why characterization of purified protein is highly relevant.

Initial fluorescence of the variants V2R and D7R showed sigmoidal signal loss at low concentrations on PS, PP and PET, which was alleviated by blocking (**Fig. S28**), similarly to the effect on WT PUBP in **Fig. S9**.

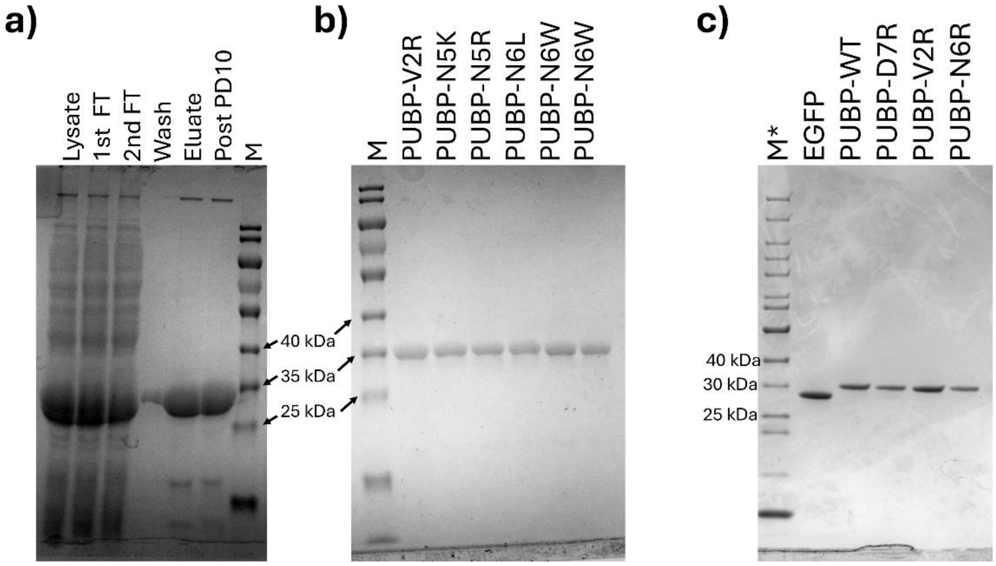


*Figure S23: **Protein purification of WT and variants**. a) Purification of PUBP WT from lysate to final buffer-exchanged stock. The column was overloaded so the flowthrough (FT) fraction also contained the target protein. Some aggregated and partially degraded protein was present in the final sample, but it was an acceptably small fraction of the total protein. b) Variant purification at the first institution. c) Variant purification at the second institution. M: PageRuler Prestained protein ladder (Thermo Scientific). M*: PageRuler Unstained protein ladder (Thermo Scientific).*

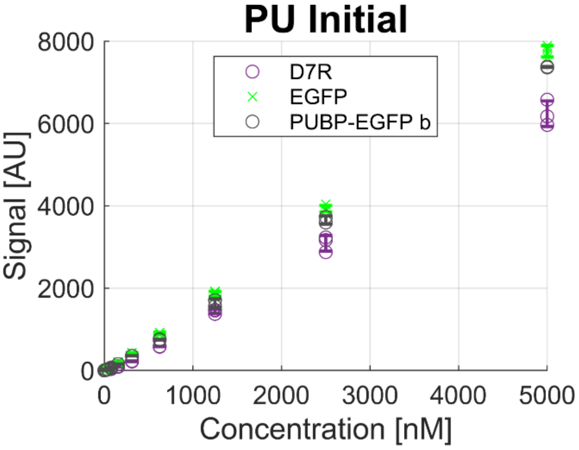


*Figure S24: **Initial fluorescence** of the binding assay to PU, showing comparable fluoroscence intensities of PUBP-WT and D7R variant.*

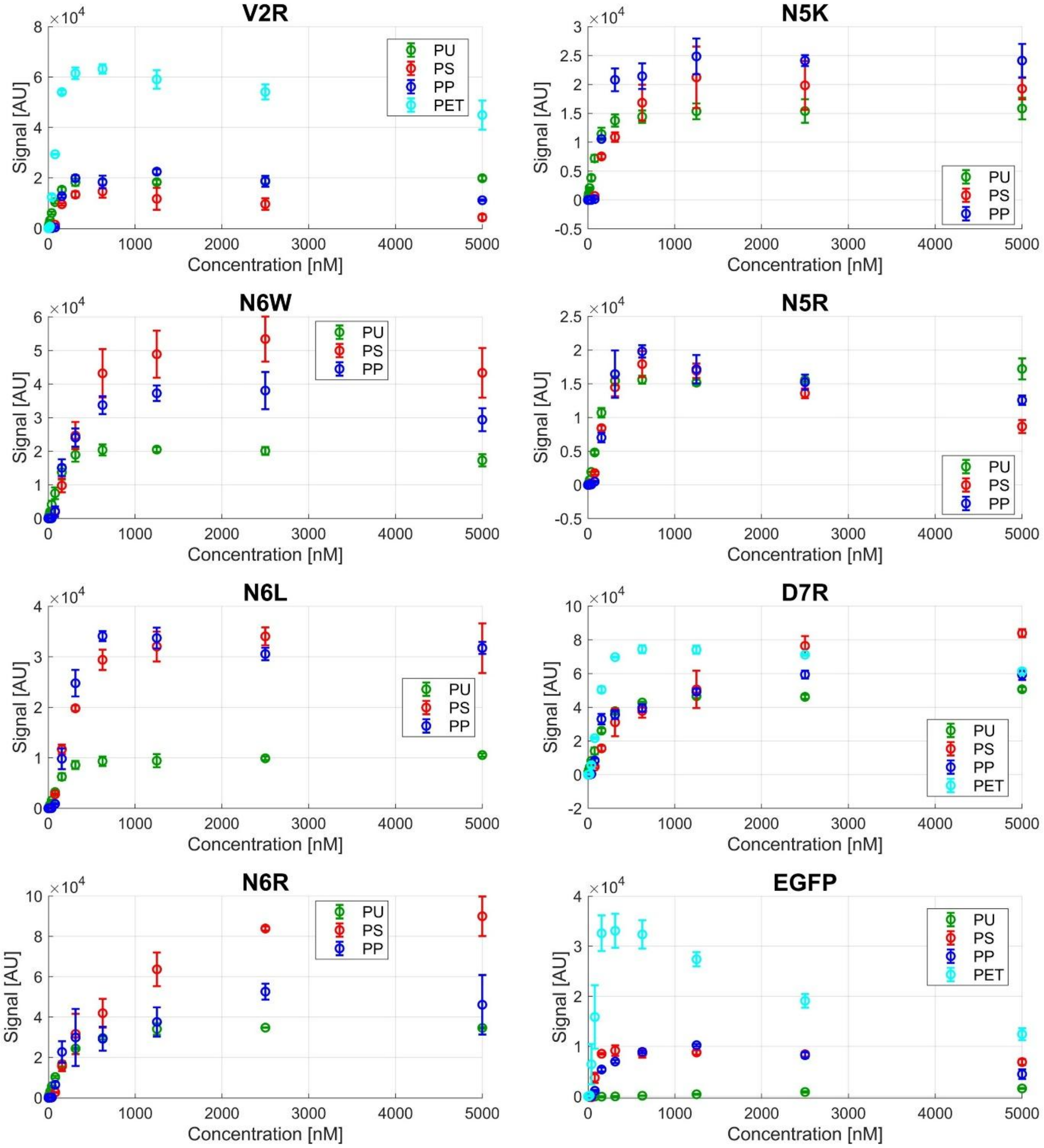


*Figure S25: **Binding of variants to unblocked plastics**: Binding signal on PU (green), PS (red) and PP (blue) for all characterized variants as well as PET (cyan) for V2R, D7R and EGFP. Hyperbolic fits to PS and PP were poor due to signal loss at high c. PU data replotted from Fig. 4 for ease of comparison.*

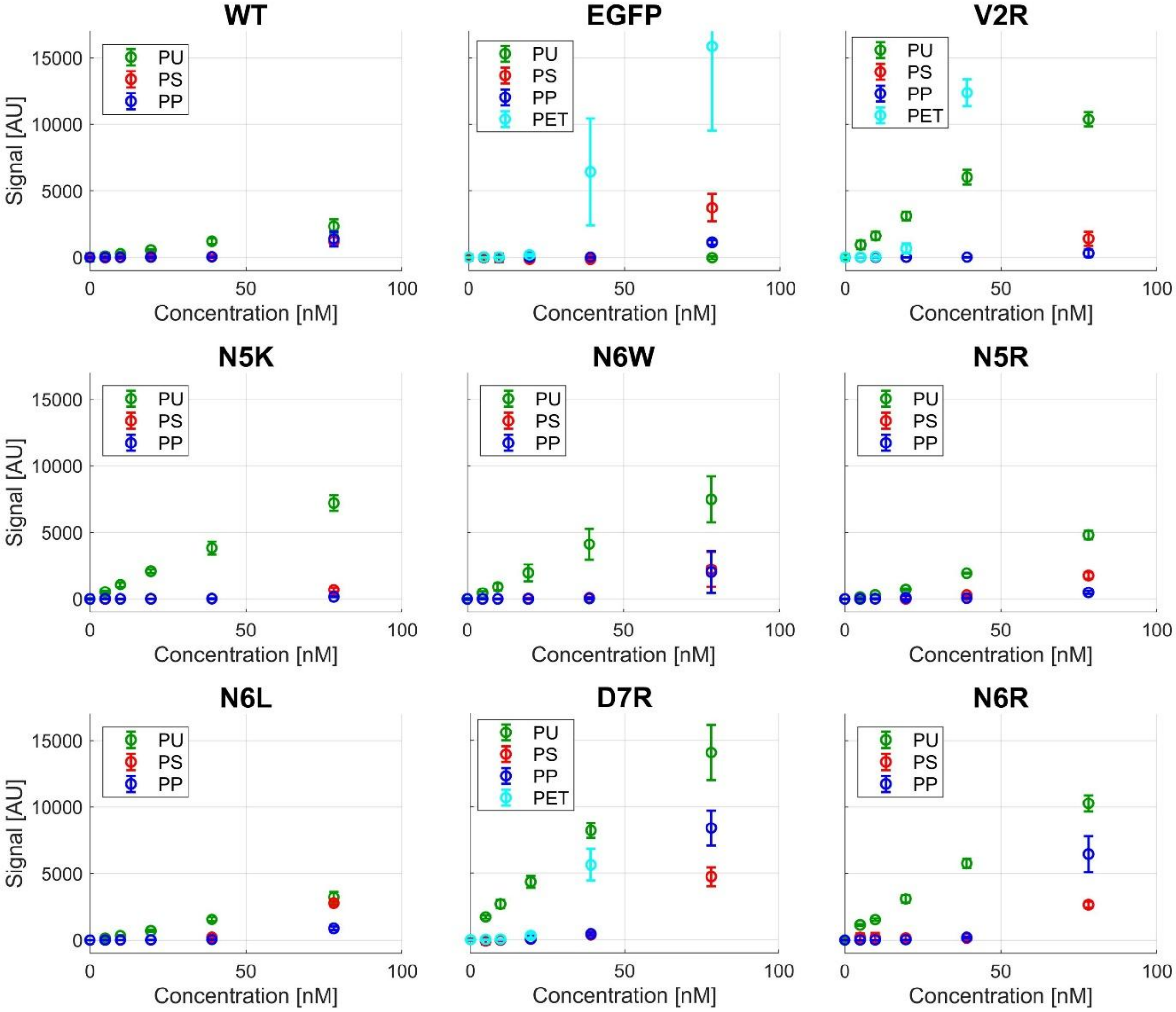


*Figure S26: **Binding signal at low c** on PU (green), PS (red) and PP (blue) for all characterized variants and PET (cyan) for the best variants and negative control EGFP. The sigmoidal starting point on PS and PP is similar for all variants, but slightly earlier for PET. All axes are scaled equally. Low concentration data is replotted from Fig. S16.*

The dilute lysate of the cell-free extract in binding experiments may act as a blocking agent. In **Fig. 2** it is evident that skim milk blocking of the plastic prior to binding decreases WT PUBP-EGFP binding to all three plastics, with binding on PU retained but diminished. When WT PUBP-EGFP is allowed to bind to the plastics in the presence of lysate proteins, a decrease in binding on PS and PP is seen, with no decrease on PU (**Fig. S27**). This suggests that the lysate acts as a blocking agent when included in the binding buffer and may explain why binding decreases at too high lysate concentrations (**Fig. S18**).

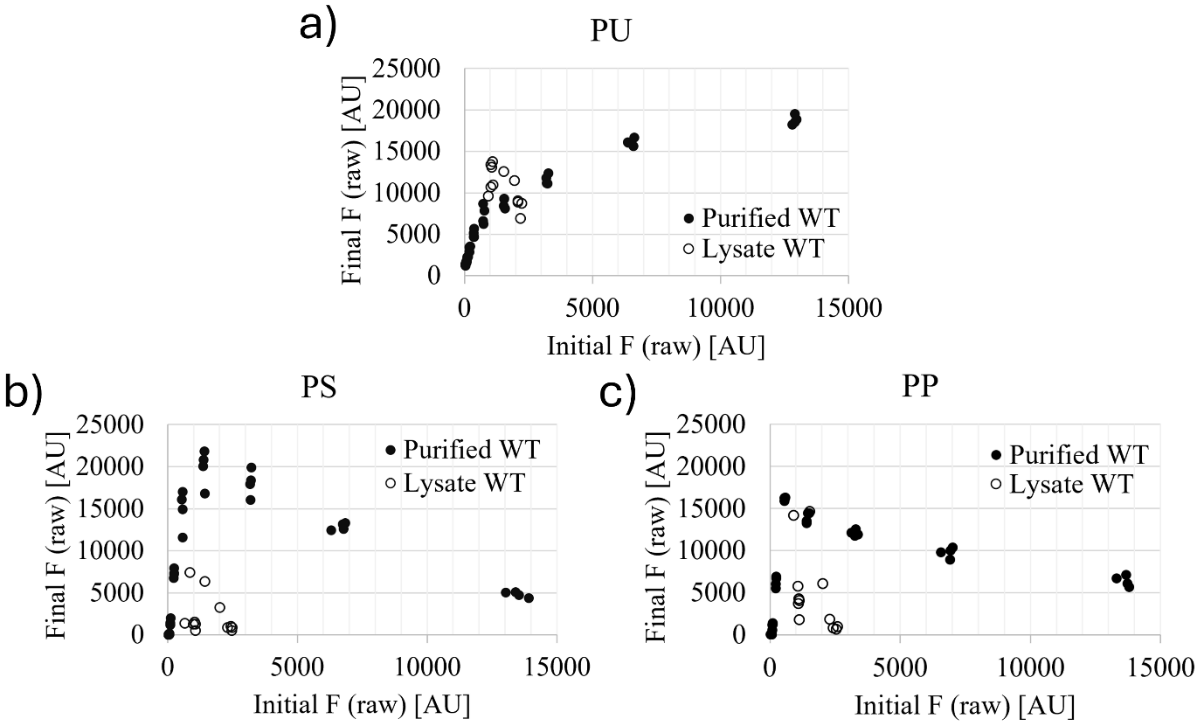


*Figure S27: **Effect of lysate on binding** to a) PU, b) PS and c) PP. Dilute lysate (10 %) in the binding buffer diminishes binding on PS and PP, but not on PU. The data shown here for purified WT corresponds to PUBP-EGFP a in **Fig. 2**, while the lysate WT corresponds to the WT controls in **Fig. 4**. Data shown here are raw measurements of initial and final fluorescence without subtraction of background PU fluorescence or 0 nM protein controls.*

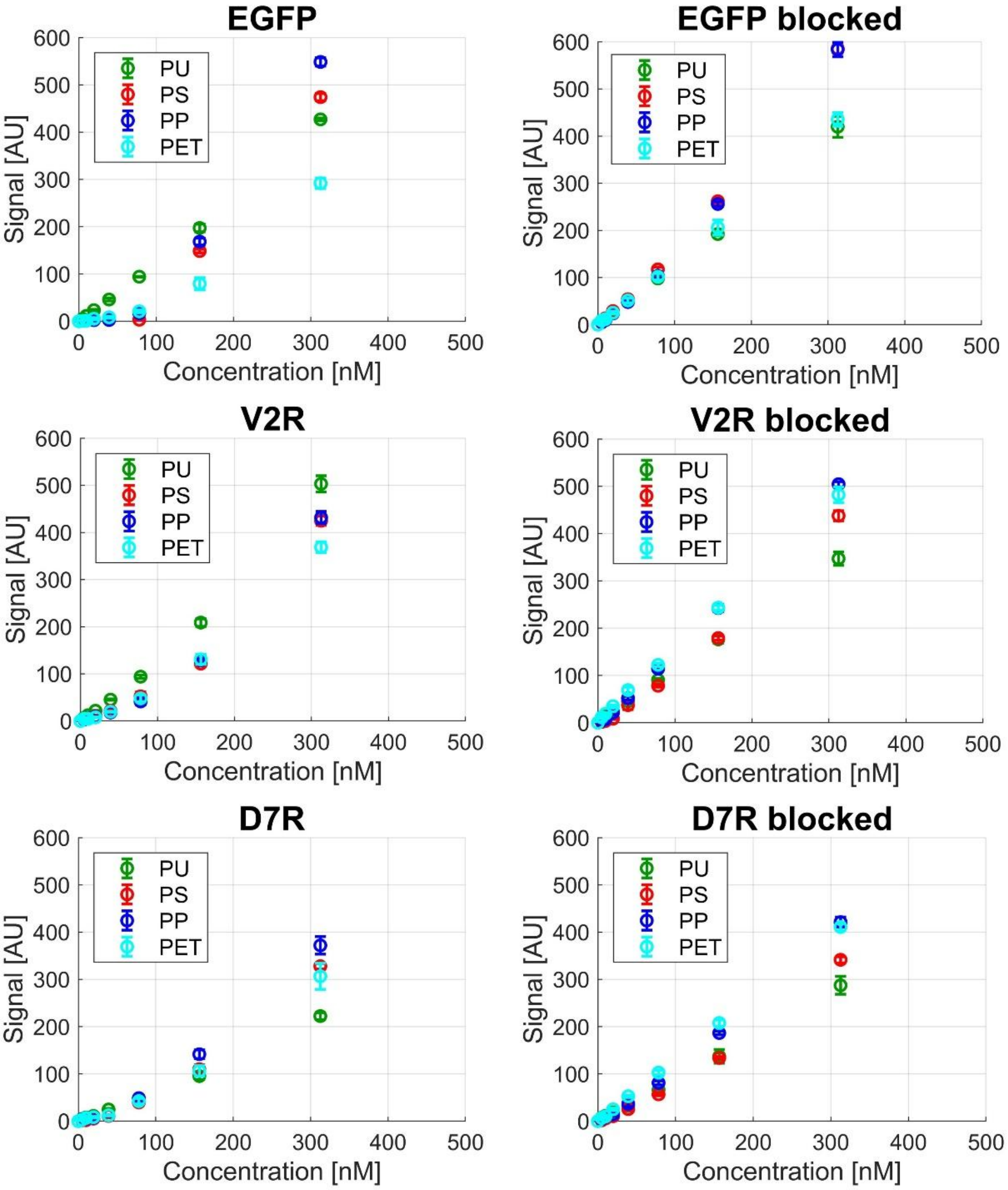


*Figure S28: **Initial fluorescence** of the binding assays on unblocked plastics (left) and blocked plastics (right) of the free EGFP (top), variants V2R (middle) and D7R (bottom).*

#### 5.3 QCM-D

Fig. S29 shows supplementary QCM data while Fig. S30 relates the projected footprint of the different MD simulated PUBP-EGFP adsorption poses on the PU surface to the QCM coverages.

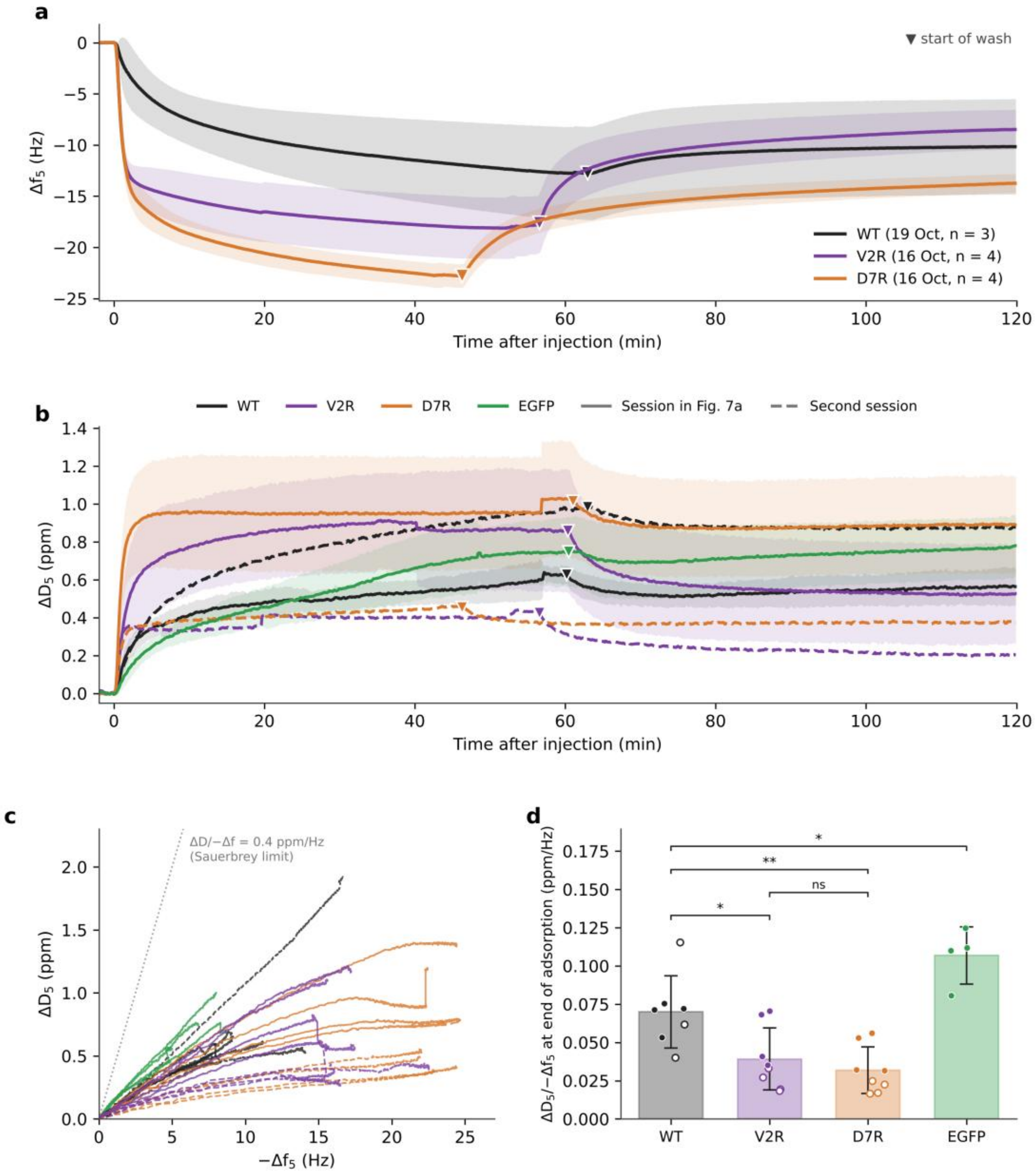


*Figure S29: **QCM-D data from all sessions**. a) Mean frequency shift (5th overtone) of the second session of WT (19 Oct, n = 3; one sensor excluded due to a mounting fault), V2R and D7R (16 Oct, n = 4 each) after injection of 50 nM protein, followed by a buffer wash (▼); shaded areas show SD. The D7R injection in this session lasted 46 min. b) Mean dissipation shift for all sessions (solid: sessions shown in Fig. 7a, with SD; dashed: second sessions). Step changes at ~40 min (V2R, 30 Oct, sensor 3) and ~57 min (D7R, 29 Oct, sensor 2) are jumps in single sensors that do not appear in the frequency signal. c) Dissipation versus frequency shift during adsorption for every sensor (solid: first sessions; dashed: second sessions). All curves stay far below $\Delta D/-\Delta f = 0.4$ ppm/Hz (dotted), the limit below which a layer can be treated as rigid. d) $\Delta D/-\Delta f$ at the end of adsorption; a higher value means a softer, more hydrated layer. Bars show mean ± SD (n = 7–8; EGFP n = 4); filled points: first sessions, open points: second sessions. Each construct was compared with WT, and D7R with V2R, by Welch’s t-test; * $p < 0.05$, ** $p < 0.01$; ns, not significant.*

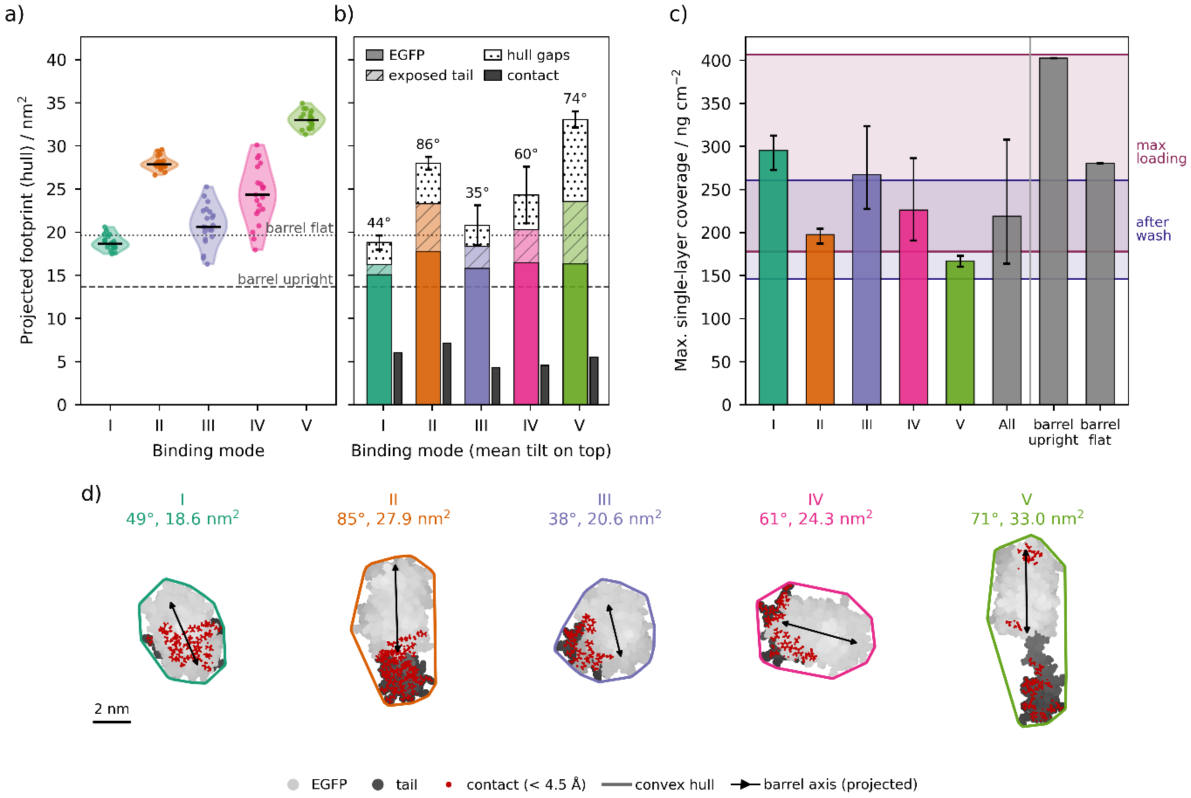


*Figure S30: **Footprint of the PUBP-EGFP construct on PU from MD simulations of binding modes I-V related to QCM coverage.** a) Projected footprint (convex hull) per binding mode. Dashed and dotted lines are the EGFP barrel upright and flat. b) Footprint split into EGFP, exposed tail and hull gaps, with the contact area (dark bars) and mean barrel tilt on top. c) Maximum single-layer coverage (footprints fully tiling the surface) compared with QCM values. Shaded bands span the values measured for the different variants. d) Top views of the median-footprint frame of each mode. Red dots are contacts with PU (< 4.5 Å), arrows are the barrel axes.*

### 6 Pull-down assay

To isolate PU NPs suitable for the pull-down assay, Impranil DAH was repeatedly spun down and resuspended. DLS measurements shown in **Table S8** demonstrate how this procedure isolated the 320 nm-sized fraction. The PU nanoparticle pull-down assay was performed as described in the methods section in three replicates and their fluorescence was measured, shown in **Table S9**. Two replicates were afterwards quantified by Coomassie Blue staining in an SDS PAGE, shown in **Fig. S30**. The unanchored EGFP has very low fluorescence signal and somewhat higher Coomassie Blue signal, but the general pattern of variant improvement over WT persists between the two detection methods.

| Sample Name | PdI | Pk 1 Mean Int (d.nm) | Pk 2 Mean Int (d.nm) | Pk 1 Area Int (%) | Pk 2 Area Int (%) |
| --- | --- | --- | --- | --- | --- |
| Impranil No Wash 1 | 0,266 | 310,8 | 91,11 | 77,0 | 23,0 |
| Impranil No Wash 2 | 0,266 | 349,9 | 112,8 | 61,5 | 38,5 |
| Impranil No Wash 3 | 0,258 | 342,7 | 114,6 | 60,6 | 39,4 |
| Impranil Washed 1 | 0,147 | 326,0 | 0,000 | 100,0 | 0,0 |
| Impranil Washed 2 | 0,140 | 320,3 | 0,000 | 100,0 | 0,0 |
| Impranil Washed 3 | 0,111 | 318,7 | 0,000 | 100,0 | 0,0 |

*Table S8: DLS measurement in 3 repeats of unwashed and washed Impranil DAH, showing how washing removes the smaller fraction of particles, resulting in a pure particle fraction of approx 320 nm.*

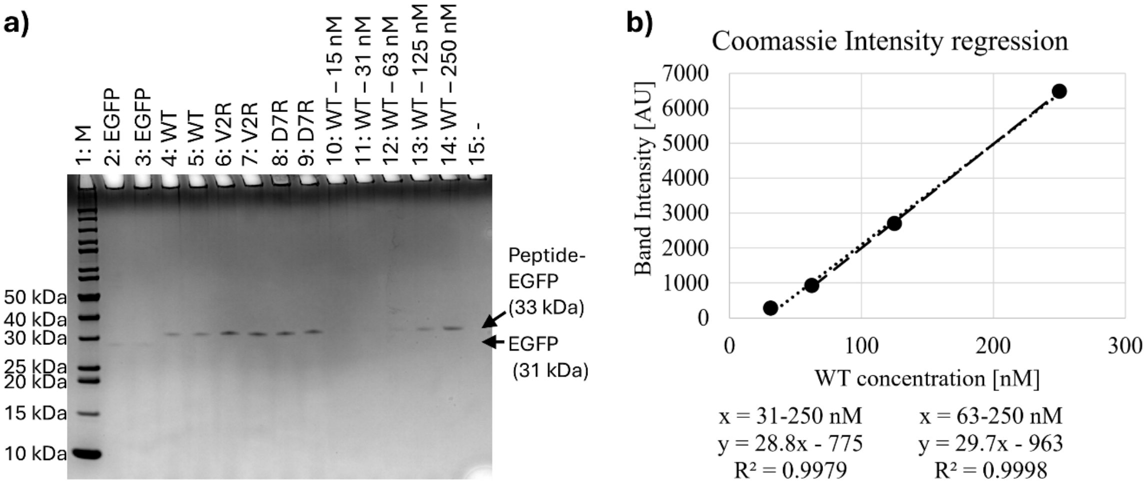


*Figure S31: SDS PAGE gel and quantification. An SDS PAGE (left) with the duplicate PU NP pull-down samples (wells 2-9) were quantified using linear regression (right) to the known concentrations of WT sample (wells 10-14).*

| Sample | Pellet fluorescence [AU] | Coomassie Blue quantification [nM] |
| --- | --- | --- |
| No Protein | 138 ± 9 | - |
| EGFP | 250 ± 70 | 70 ± 3 |
| WT | 46000 ± 2000 | 135 ± 1 |
| V2R | 96000 ± 8000 | 268 ± 15 |
| D7R | 81000 ± 3000 | 227 ± 16 |

*Table S9: Comparison of fluorescence and Coomassie Blue quantification of pull-down assay.*

### 7 Supplementary references


1. Lyngsø, N.M., *SwitchAndMerge, version 1.0.0*. 2026: Available from: https://github.com/NML-Git/SwitchAndMerge/releases/tag/v1.0.0.
2. Brinton, L.T., et al., *PHASTpep: Analysis Software for Discovery of Cell-Selective Peptides via Phage Display and Next-Generation Sequencing.* PLoS One, 2016. **11**(5): p. e0155244.
3. Brinton, L.T., *PHASTpep suite*, in *Github, available at https://github.com/LindseyBrinton/PHASTpep/commit/86a59ee8887dae43b6a5b3d9b5a480e4be3f9e9d*. 2016.
4. Retnadhas, S., E.L. Hegg, and D.C. Ducat, *Plastic-binding peptides as anchors for protein scaffolds on synthetic plastics: opportunities and challenges.* RSC Adv, 2025. **15**(48): p. 41115-41128.
5. Schindelin, J., et al., *Fiji: an open-source platform for biological-image analysis.* Nat Methods, 2012. **9**(7): p. 676-82.
